# DeepGeneFinder: a fast, accurate gene caller for prokaryotes and metagenomes

**DOI:** 10.64898/2026.12.12.773494

**Authors:** Asaf Zorea, David Burstein

## Abstract

Identifying protein-coding genes in DNA is a key step in analyzing prokaryotic genomes and metagenomes. As sequencing expands, accurate, high-throughput gene prediction becomes increasingly important. We present DeepGeneFinder, a gene caller based on a compact neural network. It uses only short windows around each start codon and shares upstream features across overlapping candidates. Across 100 held-out bacterial genomes, it predicted start sites of curated Swiss-Prot proteins more accurately than Prodigal and GeneMarkS-2. It also achieved the highest accuracy on starts mapped experimentally in *Escherichia coli*. On the CAMI II metagenomic benchmark, F_1_ reached 0.876, versus 0.861 for MetaGeneMark-2 and 0.846 for metagenomic Prodigal. DeepGeneFinder’s throughput was 3.7 and 76.3 times that of Prodigal and MetaGeneMark-2, respectively. A faster variant, with accuracy comparable to MetaGeneMark-2, reached 341 Mbp per second, 24 times that of Prodigal. Although trained only on bacteria, the model generalized to archaea. DeepGeneFinder enables accurate annotation and re-annotation of large prokaryotic genome and metagenome collections on a single laptop GPU.

---

The identification of protein-coding genes is the starting point for most analyses of prokaryotic genomes and metagenomic assemblies, from functional annotation to comparative and evolutionary studies. As sequencing becomes increasingly accessible, the rapid growth in the number and diversity of prokaryotic genomes and metagenomes demands accurate, high-throughput identification of genes and their exact boundaries^1^.

Gene calling in prokaryotes faces several specific challenges. Codon usage varies among genes and genomes^2^, and alternative genetic codes in some bacterial lineages change which codons terminate an open reading frame (ORF)^3^. Many genome assemblies are fragmented into numerous contigs, whose boundaries can interrupt genes, removing a start, stop or surrounding sequence. The problem is even more acute in metagenomes, where short contigs may also contain too little sequence to reliably estimate genome-specific coding statistics or translation-initiation signals^3,4^.

Existing callers address these challenges with different strategies. GeneMarkS-2 fits genome-specific coding and initiation models, whereas MetaGeneMark-2 applies GC-dependent models to metagenomic fragments^2,3^. Prodigal trains on the input genome or, in metagenomic mode, selects among pretrained parameter sets ^4,5^. Glimmer3 estimates coding statistics and initiation signals from the genomic sequence^6^, and FragGeneScan accounts for incomplete genes and sequencing errors^7^. Self-trained callers require enough sequence to estimate genome-specific statistics, whereas pretrained metagenomic models apply to short fragments at the cost of genome specificity. Deep-learning-based gene callers such as Balrog^8^ and GeneLM ^9^ learn sequence representations across genomes, but their low throughput makes them impractical for large datasets. Moreover, no single caller performs best across organisms^10^.

Detecting the start codons of genes is non-trivial, since several in-frame start codons can share one stop codon, creating alternative ORFs with different protein N termini. Choosing the correct start therefore requires distinguishing between closely related, overlapping candidates. Moreover, many sets of candidates sharing a stop codon contain no gene, so the caller must also determine whether any candidate is coding. Gene prediction must resolve overlaps between neighboring candidates while allowing the short overlaps commonly observed between prokaryotic genes^11^. Finally, only about 1% of potential ORFs exactly match an annotated gene, making this a strongly imbalanced classification problem.

We developed DeepGeneFinder (DGF), a gene caller that combines accurate gene prediction with high-throughput inference. For each stop codon, DGF considers all in-frame start codons as candidates. Rather than encoding the full ORF sequence, it reads only fixed-length windows upstream of and at each start, complemented by ORF length and GC content. DGF was more accurate than existing callers on curated and experimentally mapped translation starts and on metagenomic assemblies. It was also considerably faster and generalized to archaeal genomes.

## Results

### Model design and ablation

DGF first selects the translation table (11, 4 or 25) from statistics of long ORFs and then identifies all candidate ORFs on both strands in parallel on a GPU. Alternative starts of one stop share most of their upstream sequence. To avoid recomputing it, the upstream encoder generates a single feature map per contig strand, from which every candidate reads its upstream features (Fig. 1).

**Figure 1:**
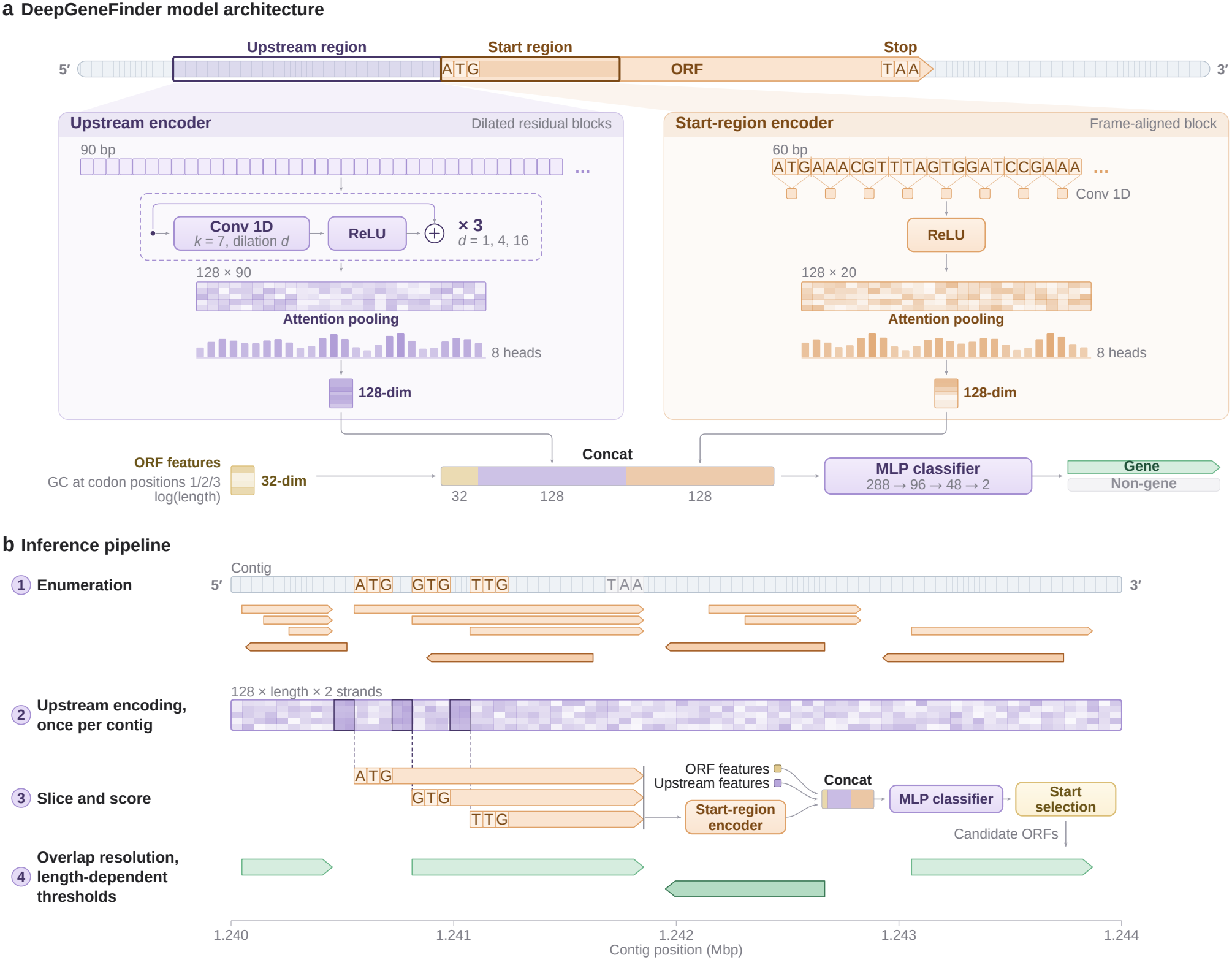
DeepGeneFinder architecture and gene prediction. **a**, Upstream and start-region encoders combine local sequence with ORF length and codon-position GC content. Upstream features are pooled over positions −90 to −1. Because the convolutions are dilated, these features depend on bases −153 to +62 relative to the start codon. The start-region encoder spans the first 60 bp. **b**, Shared upstream encoding is followed by candidate scoring, start selection, overlap resolution and length-dependent thresholds. Conv, convolution; MLP, multilayer perceptron.

DGF scores each candidate ORF with two convolutional encoders, which model the upstream region (90 bp before the start codon) and the start region (the first 60 bp of the ORF), combined with ORF length and the GC content at each of the three codon positions into a single coding score (Fig. 1a; Methods). We further developed three faster variants with narrower encoders (widths of 48, 16 and 4, compared with 128 in the default model); the latter two also use shorter upstream and start-region windows (24/16 and 16/8 bp).

To assess the contribution of each sequence region, we compared models using all 15 possible combinations of four sequence windows: upstream, start region, 3*′* end and downstream. All were trained under a common budget and evaluated across 40 development genomes (Supplementary Data 1, ablation_screen; Extended Data Fig. 1a). Models with both upstream and start-region windows achieved the highest exact-match F_1_ (0.863–0.864). The best model without a start-region window reached F_1_ of 0.811, and the best without an upstream window 0.603. Adding 3*′*-end and downstream windows did not improve F_1_, supporting the two-window design. We tuned the window lengths to improve F_1_ while keeping them short to reduce runtime.

After scoring, DGF turns candidate scores into gene calls in three steps (Fig. 1b): (i) it keeps the highest-scoring start for each stop codon, (ii) it resolves overlapping candidates by weighted interval scheduling, allowing overlaps of up to 60 bp, and (iii) it reports a gene only if its score exceeds a threshold set separately for each ORF-length range. Separate thresholds are needed because the score that best separates genes from other candidates differs between short and long ORFs. They were tuned to maximize exact-match F_1_ on 32 training and validation genomes. On 98 development genomes (Supplementary Data 1), which were not used for training or tuning and served to compare design choices, the default model reached F_1_ of 0.872 with a single score threshold, 0.881 after overlap resolution and 0.884 with length-specific thresholds. On contigs of 100 kbp and larger, a rescoring step adds the coding potential of the ORF interior, measured by in-frame hexamer frequencies, which improved performance for short ORFs and narrower models (Extended Data Fig. 1b; Methods).

### Whole-genome evaluation

We compared DGF with seven other gene callers: Prodigal ^5,12^, GeneMarkS-2, MetaGeneMark-2, GeneLM, Glimmer3, FragGeneScan and Balrog. We first evaluated all callers on 100 bacterial genomes from 58 genera not used to train DGF. The other callers, used as distributed, may have been trained on these genera, which would favor them.

To assess translation starts, we mapped 50,183 starts from reviewed Swiss-Prot proteins^13^ onto the genomes. DGF achieved start F_1_ of 0.932, compared with 0.921 for Prodigal and 0.911 for GeneMarkS-2 (Table 1). The advantage persisted among 12,919 starts linked to proteins with experimental evidence of existence, with F_1_ of 0.925 for DGF and 0.915 for Prodigal (Extended Data Table 1). At 2,805 shared stops where DGF and GeneMarkS-2 selected different starts, the Swiss-Prot reference supported DGF in 63.9% of cases and GeneMarkS-2 in 25.9%.

**Table 1:** Start-site prediction against start sites of curated Swiss-Prot proteins. Precision, recall, micro-F_1_ (F_1,*μ*_) and macro-F_1_ (F_1,*M*_ ) for start-site prediction across 100 genomes labeled using 50,183 start sites of curated Swiss-Prot proteins. Values are *±* standard deviation (s.d.) over 10,000 bootstrap resamples of genomes; for macro-F_1_, *±* s.d. among genomes.

| Method | Precision | Recall | F<sub>1,*μ*</sub> | F<sub>1,*M*</sub> |
|---|---|---|---|---|
| **DGF** | **0.938±0.006** | **0.926±0.008** | **0.932±0.007** | **0.938±0.049** |
| GeneMarkS-2 | 0.915±0.008 | 0.907±0.009 | 0.911±0.009 | 0.918±0.057 |
| Prodigal (single) | 0.924±0.007 | 0.918±0.008 | 0.921±0.007 | 0.929±0.048 |
| MetaGeneMark-2 | 0.906±0.008 | 0.895±0.009 | 0.900±0.008 | 0.901±0.059 |
| Prodigal (meta) | 0.911±0.008 | 0.904±0.009 | 0.908±0.008 | 0.913±0.048 |
| GeneLM | 0.905±0.009 | 0.892±0.010 | 0.898±0.009 | 0.898±0.068 |
| Glimmer3 | 0.869±0.010 | 0.860±0.010 | 0.864±0.010 | 0.873±0.066 |
| FragGeneScan | 0.852±0.008 | 0.831±0.009 | 0.841±0.008 | 0.848±0.062 |
| Balrog | 0.802±0.008 | 0.790±0.009 | 0.796±0.009 | 0.811±0.068 |
| *Speed variants* (encoder width; upstream/start window) |  |  |  |  |
| DGF (48; 90/60 bp) | 0.936±0.006 | 0.923±0.008 | 0.929±0.007 | 0.936±0.048 |
| DGF (16; 24/16 bp) | 0.929±0.007 | 0.916±0.008 | 0.923±0.007 | 0.931±0.052 |
| DGF (4; 16/8 bp) | 0.915±0.007 | 0.901±0.009 | 0.908±0.008 | 0.916±0.053 |

Agreement with RefSeq gene annotations ^14^ was similar for DGF and GeneMarkS-2, with micro-F_1_ of 0.884 and 0.886, respectively (Extended Data Table 2; Extended Data Fig. 2). NCBI’s Prokaryotic Genome Annotation Pipeline (PGAP) incorporates GeneMarkS-2+ predictions into these annotations, so GeneMarkS-2 is partly evaluated against its own output on these genomes^15,16^.

We further evaluated DGF against two high-quality *E. coli* references: a curated annotation and experimentally determined start sites (Table 2). Against the EcoCyc-linked K-12 MG1655 annotation ^17^, DGF achieved exact-match F_1_ of 0.911, compared with 0.899 for Prodigal. Against 1,841 initiation sites mapped by retapamulin-assisted ribosome profiling (Ribo-RET) in *E. coli* BW25113^18^, start F_1_ was 0.939 for DGF, 0.933 for GeneLM and 0.928 for Prodigal. DGF thus achieved the highest accuracy on all three independent references: start sites of curated Swiss-Prot proteins, the EcoCyc annotation and Ribo-RET-mapped initiation sites.

**Table 2:**
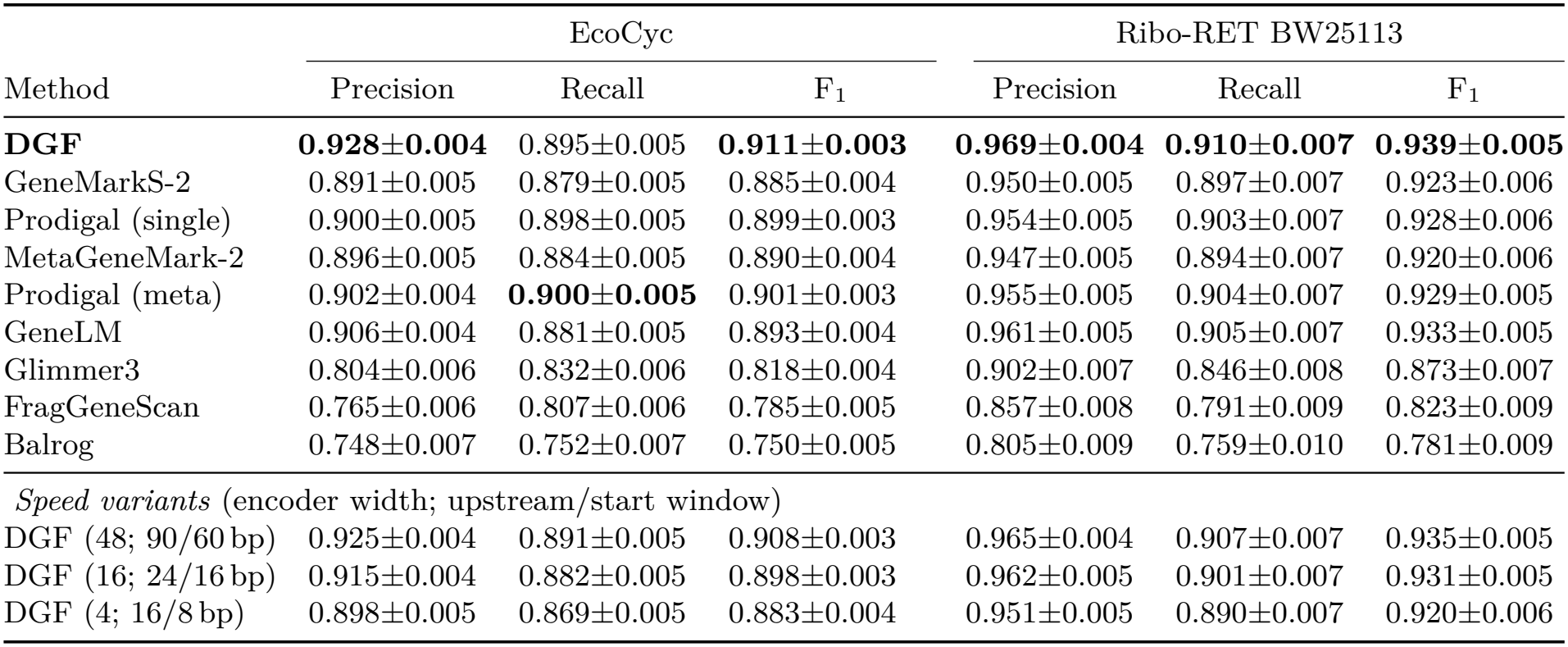
Gene and start-site prediction in *E. coli*. Precision, recall and F_1_ for *E. coli* gene prediction using two references: 4,330 EcoCyc-annotated genes in K-12 MG1655 and 1,841 Ribo-RET-mapped initiation sites in BW25113. Values are *±* s.d. over 10,000 bootstrap resamples of genes (EcoCyc) or stops (Ribo-RET).

|  | EcoCyc |  |  | Ribo-RET BW25113 |  |  |
| Method | Precision | Recall | F<sub>1</sub> | Precision | Recall | F<sub>1</sub> |
|---|---|---|---|---|---|---|
| **DGF** | **0.928±0.004** | 0.895±0.005 | **0.911±0.003** | **0.969±0.004** | **0.910±0.007** | **0.939±0.005** |
| GeneMarkS-2 | 0.891±0.005 | 0.879±0.005 | 0.885±0.004 | 0.950±0.005 | 0.897±0.007 | 0.923±0.006 |
| Prodigal (single) | 0.900±0.005 | 0.898±0.005 | 0.899±0.003 | 0.954±0.005 | 0.903±0.007 | 0.928±0.006 |
| MetaGeneMark-2 | 0.896±0.005 | 0.884±0.005 | 0.890±0.004 | 0.947±0.005 | 0.894±0.007 | 0.920±0.006 |
| Prodigal (meta) | 0.902±0.004 | **0.900±0.005** | 0.901±0.003 | 0.955±0.005 | 0.904±0.007 | 0.929±0.005 |
| GeneLM | 0.906±0.004 | 0.881±0.005 | 0.893±0.004 | 0.961±0.005 | 0.905±0.007 | 0.933±0.005 |
| Glimmer3 | 0.804±0.006 | 0.832±0.006 | 0.818±0.004 | 0.902±0.007 | 0.846±0.008 | 0.873±0.007 |
| FragGeneScan | 0.765±0.006 | 0.807±0.006 | 0.785±0.005 | 0.857±0.008 | 0.791±0.009 | 0.823±0.009 |
| Balrog | 0.748±0.007 | 0.752±0.007 | 0.750±0.005 | 0.805±0.009 | 0.759±0.010 | 0.781±0.009 |
| *Speed variants* (encoder width; upstream/start window) |  |  |  |  |  |  |
| DGF (48; 90/60 bp) | 0.925±0.004 | 0.891±0.005 | 0.908±0.003 | 0.965±0.004 | 0.907±0.007 | 0.935±0.005 |
| DGF (16; 24/16 bp) | 0.915±0.004 | 0.882±0.005 | 0.898±0.003 | 0.962±0.005 | 0.901±0.007 | 0.931±0.005 |
| DGF (4; 16/8 bp) | 0.898±0.005 | 0.869±0.005 | 0.883±0.004 | 0.951±0.005 | 0.890±0.007 | 0.920±0.006 |

### Metagenomic evaluation

We evaluated DGF on the marine gold-standard and pooled MEGAHIT assemblies from the second Critical Assessment of Metagenome Interpretation (CAMI II)^19^, restricting accuracy comparisons to genera absent from DGF’s training data. On these assemblies, DGF also called partial genes, which run off a contig edge (Methods). We evaluated two protocols: P1 scored complete genes only, whereas P2 also credited genes truncated at one contig edge.

DGF achieved complete-gene F_1_ of 0.868 and 0.876 on the gold-standard and MEGAHIT subsets, respectively, compared with 0.841 and 0.861 for MetaGeneMark-2, the best-performing other caller (Table 3). Under P2, DGF reached 0.881 and 0.878. The highest values among the other callers were 0.853 for Prodigal in metagenomic mode and 0.859 for MetaGeneMark-2, respectively (Table 3; Fig. 2). DGF retained the highest F_1_ across contig-length ranges (Extended Data Fig. 3).

**Figure 2:**
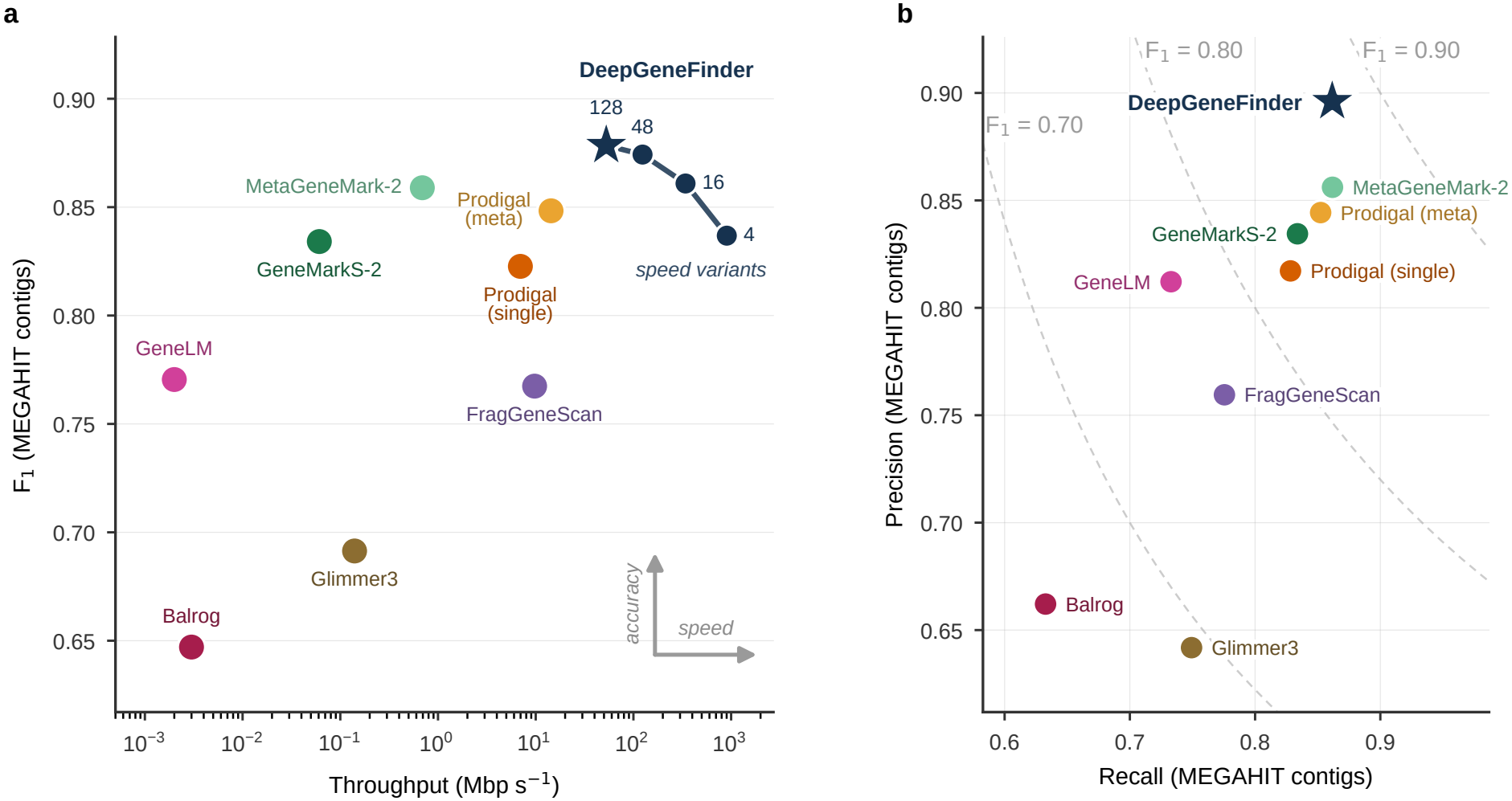
Accuracy and throughput on CAMI II marine assemblies. **a**, F_1_ on MEGAHIT contigs from genera absent from DGF’s training data, versus throughput on all contigs. Scores include genes truncated at one contig edge (protocol P2). The star marks the default model, and connected points show variants labeled by encoder width. **b**, Precision and recall on the same contigs, with F_1_ contours.

**Table 3:** Accuracy and runtime on CAMI II marine assemblies. Gene-prediction F_1_ and runtime on CAMI II marine assemblies. P1 scores complete genes, and P2 also includes genes truncated at one contig edge. F_1_ uses genus-disjoint gold-standard (30,211 contigs, 96 Mbp) and MEGAHIT (11,568 contigs, 103 Mbp) subsets. DGF’s throughputs exclude its start-up, a constant 0.16–0.18 s per process (CUDA context and TensorRT engine loading). F_1_ values are *±* s.d. over 1,000 bootstrap resamples of source genomes.

|  | Gold-standard assembly |  |  | MEGAHIT assembly |  |  |  |
|  | 30,211 contigs, 96 Mbp |  | 254 Mbp | 11,568 contigs, 103 Mbp |  | 311 Mbp |  |
| Caller | P1 | P2 | Time | P1 | P2 | Time | Mbp s<sup>−1</sup> |
|---|---|---|---|---|---|---|---|
| DGF | **0.868±0.012** | **0.881±0.009** | 5.0 s | **0.876±0.009** | **0.878±0.008** | 6.1 s | 52.7 |
| Prodigal (meta) | 0.837±0.010 | 0.853±0.008 | 19.5 s | 0.846±0.006 | 0.848±0.006 | 21.6 s | 14.4 |
| MetaGeneMark-2 | 0.841±0.010 | 0.845±0.008 | 6.9 min | 0.861±0.007 | 0.859±0.007 | 7.5 min | 0.69 |
| FragGeneScan | 0.749±0.012 | 0.770±0.010 | 36.5 s | 0.763±0.010 | 0.767±0.009 | 31.9 s | 9.7 |
| Prodigal (single) | 0.808±0.014 | 0.823±0.011 | 37.3 s | 0.821±0.009 | 0.823±0.008 | 44.6 s | 7.0 |
| GeneMarkS-2 | 0.825±0.011 | 0.830±0.008 | 1.10 h | 0.834±0.007 | 0.834±0.007 | 1.42 h | 0.061 |
| Glimmer3 | 0.685±0.020 | 0.724±0.016 | 27.0 min | 0.681±0.014 | 0.691±0.014 | 37.0 min | 0.14 |
| Balrog | 0.604±0.020 | 0.555±0.020 | 100.69 h | 0.662±0.012 | 0.647±0.012 | 29.15 h | 0.0030 |
| GeneLM | 0.785±0.021 | 0.692±0.022 | 35.73 h | 0.796±0.015 | 0.770±0.015 | 48.60 h | 0.0018 |
| *Speed variants* (encoder width; upstream/start window) |  |  |  |  |  |  |  |
| DGF (48; 90/60 bp) | 0.864±0.012 | 0.877±0.009 | 2.3 s | 0.872±0.009 | 0.874±0.008 | 2.7 s | 124.0 |
| DGF (16; 24/16 bp) | 0.850±0.013 | 0.865±0.010 | 1.0 s | 0.858±0.009 | 0.861±0.009 | 1.1 s | 341.5 |
| DGF (4; 16/8 bp) | 0.825±0.013 | 0.845±0.010 | **0.5 s** | 0.832±0.009 | 0.837±0.008 | **0.5 s** | **903.0** |

DGF was considerably faster than all other callers. On the MEGAHIT subsample, it processed 52.7 Mbp per second on one laptop GPU (NVIDIA GeForce RTX 4080 Laptop, 12 GB), with peak GPU memory use of at most 1.4 GiB on either assembly. This was 3.7 times the throughput of Prodigal in metagenomic mode (the fastest other caller), 7.6 times that of Prodigal in single-genome mode and 76.3 times that of MetaGeneMark-2 (Fig. 2a; Table 3; Extended Data Fig. 4; Extended Data Table 3). Narrower models further increased throughput at the cost of accuracy. The width-16 variant reached P1 and P2 F_1_ of 0.858 and 0.861, comparable to MetaGeneMark-2 (0.861 and 0.859) and above metagenomic Prodigal, while running 24 and 494 times faster than metagenomic Prodigal and MetaGeneMark-2, respectively. Precision–recall curves for the whole-genome, *E. coli* and CAMI II benchmarks are shown in Extended Data Fig. 5.

### Learned translation-initiation signals

We examined the sequence signals underlying model predictions in the 98 development genomes (Supplementary Data 1) by masking individual bases around 4,000 annotated starts and measuring the change in coding score (Fig. 3a). Masking revealed sensitivity at the start codon and in the upstream Shine–Dalgarno region^20^, which accounted for 69% of the summed positive mean upstream masking effect. To assess motif identity and spacing, we inserted AGGAGG and two controls, a scrambled AGGAGG and its reverse complement (CCTCCT), into the upstream regions of 3,000 genes (Fig. 3b). AGGAGG produced the largest increase in coding log-odds at a 6-nt spacer, measured from the motif’s 3*′* end to the start codon. At this spacing, the scrambled control produced a smaller increase, whereas the reverse-complement control reduced support for the candidate start, decreasing coding log-odds. Responses also varied with the start codon and bacterial lineage (Extended Data Fig. 6).

**Figure 3:**
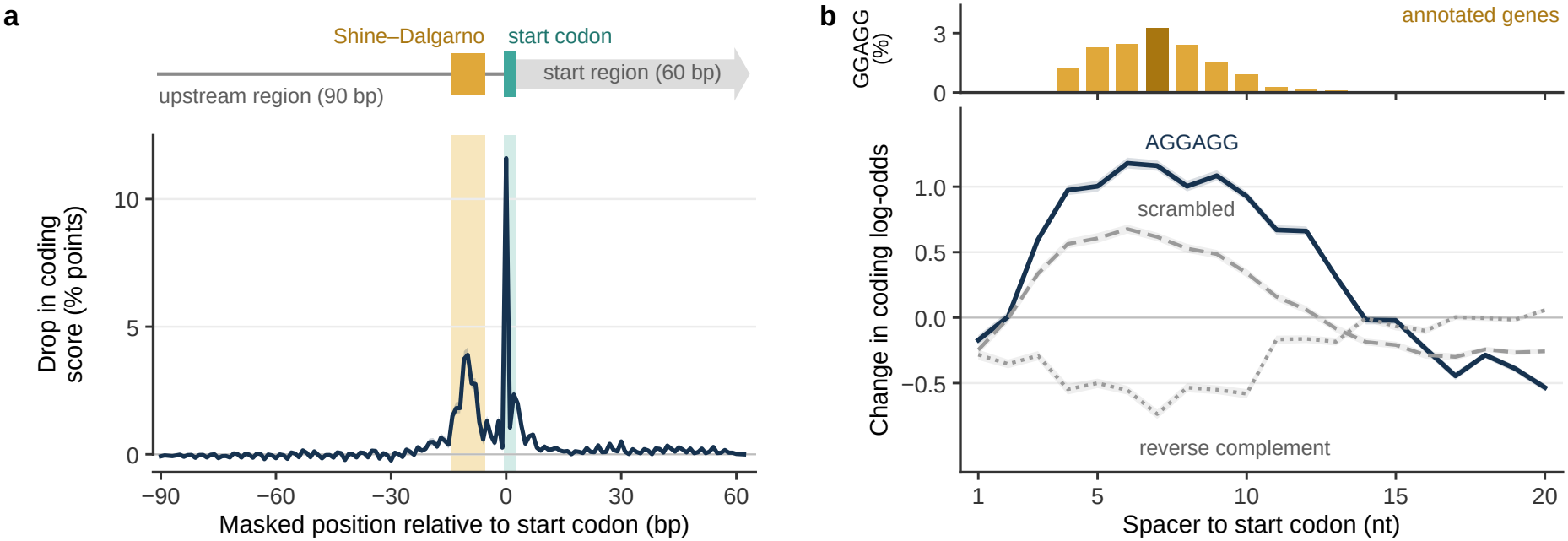
Model responses to initiation-site perturbations. **a**, Mean coding-score decrease after masking individual bases around 4,000 annotated starts. Shading marks the Shine–Dalgarno region and start codon. **b**, Coding log-odds changes after motif insertion in 3,000 genes. Spacing is measured from the motif’s 3*′* end to the start codon. The upper track shows how often annotated genes carry GGAGG at each spacing, relative to non-gene candidates.

### Generalization to archaea

DGF was trained exclusively on bacterial genomes, and we sought to test how well it would generalize to archaea. We therefore evaluated it on 175 complete archaeal genomes, each from a different genus. DGF reached a mean exact-boundary F_1_ of 0.834 against NCBI annotations (Extended Data Table 4). Performance was lowest in Thermoprotei (0.741), in which many transcripts are leaderless: they begin at or near the start codon and lack the upstream region that would carry a Shine–Dalgarno sequence^21,22^. This is consistent with the model’s reliance on the Shine–Dalgarno signal (Fig. 3a).

## Discussion

DGF combines accurate gene prediction with high throughput by reading only fixed-length windows around each start codon. Whereas candidate ORFs vary widely in length, these inputs have a fixed size. This allows overlapping candidates to share upstream features and makes the network a fixed-shape computation that can be batched and optimized efficiently on a GPU. DGF achieved the highest F_1_ among evaluated callers on start sites of curated Swiss-Prot proteins, both *E. coli* references and the CAMI II assemblies. Partial-gene models extend prediction to genes truncated at contig edges, which are common in fragmented metagenomic assemblies (Table 3; Supplementary Table 1). On the MEGAHIT assembly, throughput ranged from 52.7 Mbp per second for the default model to 903 Mbp per second for the fastest variant, considerably faster than Prodigal in metagenomic mode (14.4 Mbp per second), the fastest of the other callers. Our narrower model variants trade accuracy for speed, allowing users to balance prediction quality and processing time.

The ablation analyses highlight translation-start selection as a central challenge in gene prediction. Candidates sharing a stop have identical terminal and downstream windows, so these regions cannot distinguish their starts on their own. Upstream and start sequences provide information specific to each alternative, explaining their value in the tested architecture. DGF’s predictions reflect interpretable initiation signals. Without being given any motif, DGF learned the Shine–Dalgarno sequence and its optimal spacing from the start codon.

The start-site comparisons illustrate why agreement with existing annotations is an incomplete measure of prediction quality. DGF and GeneMarkS-2 agreed similarly with RefSeq, yet start sites of curated Swiss-Prot proteins more often supported DGF when their starts differed. Ribo-RET provided complementary evidence from experimentally mapped initiation sites in *E. coli*. DGF was trained directly on RefSeq annotations rather than on labels generated by another gene caller. These annotations can themselves incorporate computational predictions and homology^14,15^.

The learned initiation signals generalized beyond the training domain, with a mean F_1_ of 0.834 on archaeal genomes, but reliance on them likely explains the lower accuracy in Thermoprotei, whose transcripts often lack a 5*′* untranslated region and Shine–Dalgarno sequence. Further development should improve the detection of short genes and extend prediction across a broader range of initiation mechanisms. A dedicated exploration mode could use models adapted to individual genomes or lineages and trained to rank unannotated ORFs. These rankings would complement standard gene calls by prioritizing overlooked coding candidates for proteogenomic analysis and experimental characterization. By combining accuracy with throughput achieved on a single laptop GPU, DGF makes it practical to annotate and re-annotate large collections of prokaryotic genomes and metagenomes.

## Methods

### Architecture

Complete candidates extend from each ATG, GTG or TTG to the next in-frame stop on either strand. Because candidate ORFs vary in length and are difficult to batch efficiently, we chose to encode fixed-length upstream and start-region windows. Nucleotides are embedded in 64 dimensions. The upstream encoder has three residual convolutional layers with kernel width 7 and dilations 1, 4 and 16. Features pooled over positions −90 to −1 depend on input bases −153 to +62, relative to the first start-codon base. A width-3, stride-3 convolution encodes positions 0 to +59 as 20 codon-aligned positions. The output of each encoder is transformed into a 128-dimensional embedding by attention pooling with eight heads (four in the width-4 variant). GC fractions at the three codon positions and the natural logarithm of ORF length are projected to 32 dimensions and concatenated with these embeddings. A fully connected classifier with layer widths 288, 96, 48 and 2 produces a softmax score for the positive candidate class. The network has 631,650 parameters, ReLU activations, dropout 0.15 and no encoder normalization, with PyTorch ^23^ and C++/TensorRT^24^ implementations.

### Training

The default model was trained on 800 bacterial genomes: 668 using translation table 11, 105 using table 4 and 27 using table 25. An additional 16 table-11 genomes supported checkpoint selection and threshold tuning, rather than independent evaluation. Accessions of all genomes and the sets they belong to are listed in Supplementary Data 1.

Candidates were labeled positive only when their start, stop and strand exactly matched a RefSeq coding-sequence (CDS) annotation^14^ on the same contig, or a GenBank annotation ^25^ for the 27 table-25 genomes, which have no RefSeq record. All other candidates were negative. Among 678 table-11 corpus genomes with recorded counts, 2,489,291 of 254,433,713 candidates were positive (0.98%).

Training first optimized a focal classification loss ^26^ and then added a ranking loss over candidates sharing a stop ^27^:

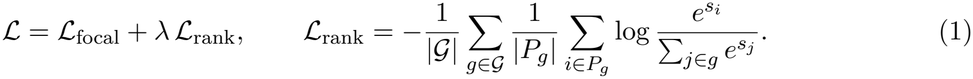

ℒ_focal_ is the mean over candidates of −*α*_*t*_(1 − *p*_*t*_)^*γ*^ log *p*_*t*_, where *p*_*t*_ is the softmax probability of the true class, *α*_*t*_ = 0.75 for positives and 0.25 for negatives, and *γ* = 2.0. In ℒ_rank_, *G* contains the stop groups of a batch, candidates on the same contig and strand that share a stop, with at least two candidates and an annotated start. Here *P*_*g*_ is the set of annotated starts in group *g* and *s*_*i*_ the difference between a candidate’s positive and negative logits. Phase 1 used *λ* = 0 and one positive per eight negatives. Phase 2 used *λ* = 0.5, retaining whole stop groups and adding at most eight single-candidate negatives per group within a fixed per-contig candidate budget, for approximately one positive per 18 negatives.

AdamW^28^ used *β*_1_ = 0.9, *β*_2_ = 0.95 and weight decay 0.05. Phase 1 drew batches of 2,048 candidates for 14 epochs at an initial learning rate of 3 *×* 10^−4^, and phase 2 packed whole stop groups into batches of at least 2,048 candidates for six epochs at 10^−4^. Both phases used cosine learning-rate decay and exponential moving-average weights (decay 0.999). After each phase-2 epoch, the averaged weights were scored by exact-match F_1_ on eight validation genomes, with selection thresholds tuned on the other eight, and the best epoch was retained. As data augmentation, upstream windows were truncated and padded with probability 0.15, mimicking genes that start near a contig edge. Speed variants used the same procedure with encoder widths of 48, 16 and 4. The 16- and 4-width variants used upstream and start-region windows of 24/16 and 16/8 bp, respectively.

### Inference pipeline

In the C++ engine, ORF extraction runs in parallel on the GPU. CUDA kernels scan every codon position of both strands of all contigs in parallel. Before extraction, automatic selection among translation tables 11, 4 and 25 uses a decision tree over long-ORF statistics computed with and without TGA as a stop, and a TGA read-through likelihood test then confirms or overrides a call of table 4 or 25 (Supplementary Table 2).

The shared upstream feature map is computed in memory-bounded segments of each contig strand, and the C++ engine also runs encoding and scoring on the GPU.

### Coding-potential rescoring

After scoring, DGF retains the highest-scoring candidate for each contig, strand and stop. On contigs of at least 100 kbp, rescoring replaces its score using a fixed scikit-learn HistGradientBoostingClassifier ^29^. Its six inputs are the network score, GC_1_, GC_2_ and GC_3_ (GC content at the first, second and third codon positions), natural log ORF length and the mean in-frame hexamer log-likelihood ratio. The classifier was fitted to retained candidates on contigs of at least 20 kbp from 50 network-training genomes, using exact-match labels, 400 iterations, learning rate 0.05, maximum depth 4 and L2 regularization 1.0, with other settings at their defaults.

The hexamer feature is the in-frame hexamer log-likelihood ratio^5,30^, estimated separately on each rescored contig without annotations. Coding frequencies come from all ORFs of at least 900 bp on both strands, and background frequencies from every position on both strands, both with add-one smoothing. Contigs with fewer than 1,000 coding hexamers receive a zero score.

### Overlap resolution and thresholds

For complete candidates retained after per-stop selection and rescoring, weighted interval scheduling ^31^ selects

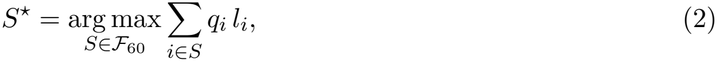

where *q*_*i*_ is the network or rescored value, *l*_*i*_ is ORF length including the stop, and ℱ_60_ contains the candidate sets in which no two candidates overlap by more than 60 bp, regardless of strand. The optimum is found by dynamic programming over candidates sorted by their right end. Scheduled candidates are then filtered by score in left-closed length bins with edges 0, 150, 240, 360, 600 and ∞ bp. Thresholds for network and rescored scores were tuned on 32 table-11 genomes (16 training and the 16 validation genomes).

### Partial gene prediction

Optional partial calling adds candidates of at least 90 bp that run off a contig edge. A 5*′*-open candidate runs from the edge to the first in-frame stop, a 3*′*-open candidate runs from an ATG, GTG or TTG to the edge without an in-frame stop, and a both-open candidate spans the contig in a frame without stops. The network scores each 3*′*-open candidate as an ORF ending at the edge and retains the best start per strand and frame.

Separate gradient-boosted classifiers estimate the probability that 5*′*-, 3*′*- and both-open candidates are genes. All three use candidate and contig length, contig GC content and four hexamer statistics: the mean in-frame hexamer log-likelihood ratio in the candidate’s frame, the highest value among the other five frames, their difference and the rank of the candidate’s frame. The 5*′*-open classifier adds the reading-frame offset from the edge, the GC content of the candidate and of its third codon positions, the mean ratio of the other five frames, the number of in-frame start codons and four network features: the score of the complete candidate retained at the same stop, the relative position of its start, and the highest scores of overlapping complete and 3*′*-open candidates. The 3*′*-open classifier adds the distances of the start from the edge and from the nearest upstream in-frame stop, whether such a stop exists, the number of upstream alternative starts and the candidate’s own network score. The both-open classifier adds the highest network score of 3*′*-open candidates on the same strand and frame. Because the network encodes the sequence around a start codon, it scores 3*′*-open candidates directly. 5*′*-open and both-open candidates begin beyond the contig edge and have no start to score, so their classifiers use network scores of overlapping candidates instead. Hexamer ratios use fixed tables selected by contig GC content, estimated from annotated coding sequences and all hexamers on both strands of 150 training genomes with add-one smoothing. The classifiers were fitted on candidates from fragments of 1, 2, 5, 20 and 100 kbp cut from the 16 validation genomes and labeled by their reference annotations, and their cutoffs were tuned on out-of-fold probabilities (four folds by genome) for the highest mean P2 F_1_ across fragment lengths.

Partial candidates that pass a classifier cutoff join complete candidates in weighted interval scheduling. A 5*′*-open candidate is considered only when the complete candidate at its stop fails its length threshold or none exists, and it then takes that candidate’s place.

### Evaluation datasets

The whole-genome panel contained 100 RefSeq genomes^14^ from genera absent from DGF’s training data. For start-site evaluation, reviewed Swiss-Prot proteins^13^ from all strains of each panel species were mapped onto the genomes with tblastn^32^ (genetic code 11, E-value ≤ 10^−10^, no low-complexity filter, at most five target sequences). Mapping required a full-length alignment with at least 98% identity and an ORF compatible with DGF enumeration whose translation also matched at least 98% of the protein. Retaining one start per stop yielded 50,183 reference starts, including 12,919 supported by proteins with experimental evidence of existence (UniProt PE=1).

Two *E. coli* references assessed gene boundaries and initiation sites. The EcoCyc-linked K-12 MG1655 annotation supplied 4,330 CDS ^17^. Reanalysis of Ribo-RET data from BW25113 Δ*tolC* ^18^ yielded 1,841 initiation sites. At stops with at least two candidate starts encoding proteins of at least 30 amino acids, a start was resolved when at least 20 inferred ribosomal P-sites within *±*1 nt of its first nucleotide accounted for at least 70% of the signal across candidates.

Metagenomic evaluation used contigs from the CAMI II marine dataset^19^. From the gold-standard assembly of sample 0, restricted to contigs of annotated source genomes, we sampled at random 30,000 contigs shorter than 1 kbp, 20,000 of 1–2 kbp and 15,000 of 2–5 kbp, and kept all longer contigs (254 Mbp). From the pooled MEGAHIT assembly^33^ (contigs of at least 1 kbp, 953 Mbp), we sampled 40,000 contigs of 1–2 kbp and 30,000 of 2–5 kbp, kept all longer contigs, and retained those with a primary alignment of at least 99% identity over at least 90% of their length to an annotated source genome (311 Mbp). References came from annotations of 581 source genomes. Run times were measured on one laptop computer with an NVIDIA GeForce RTX 4080 Laptop GPU (12 GB), an Intel Core i9-14900HX CPU (32 logical CPUs) and 32 GB of RAM. Supplementary Table 4 lists the settings of the other callers.

### Archaeal genomes

Complete RefSeq archaeal genomes annotated by the NCBI pipeline^15^ were reduced to one per genus, giving 175 genomes with 473,195 annotated coding sequences.

### Use of large language models

The manuscript was drafted with assistance from Claude Opus 5.5 (Anthropic), which also helped draft code revisions. All outputs were reviewed and substantially revised by the authors, who take full responsibility for the accuracy of the content.

## Supporting information

Supplementary Data 1: genome sets used in this study

## Data availability

Genomes were obtained from NCBI RefSeq and GenBank (accessions in Supplementary Data 1), protein sequences from UniProt, Ribo-RET reads from the Sequence Read Archive (PRJNA503765) and metagenomic benchmark data from CAMI II^19^. Software, model and database versions, releases and download dates are in Supplementary Table 3. The genomes and reference annotations as used, the predictions of all callers, the result files and the source data are archived at Zenodo (https://doi.org/10.5281/zenodo.25100477).

## Code availability

DGF release 0.2.4 is available at https://github.com/burstein-lab/DeepGeneFinder under the GNU General Public License v3.0 or later, with the model weights under the Creative Commons Attribution-NonCommercial 4.0 license. The model checkpoints are archived in the same Zenodo record (https://doi.org/10.5281/zenodo.25100477), and the analysis scripts are available at https://github.com/burstein-lab/DeepGeneFinder_Paper.

## Acknowledgements

We thank Ella Rannon for critically reading the manuscript. This work has been supported in part by the Israel Science Foundation (grant number 355/23).

## Author contributions

A.Z. conceived the study, developed the method and software, performed all analyses and wrote the manuscript. D.B. supervised the project, contributed to the interpretation of the results and revised the manuscript.

## Extended Data

**Extended Data Fig 1:**
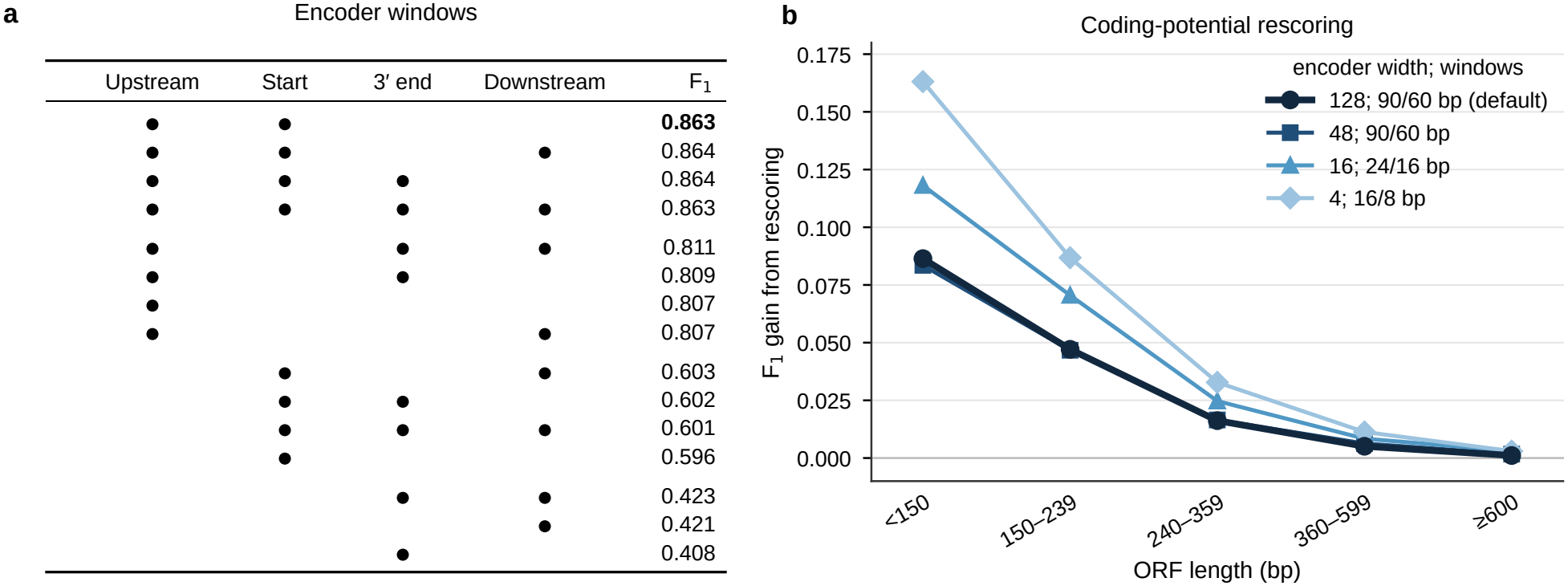
Design ablations evaluated by micro-F_1_ against RefSeq. **a**, All 15 combinations of the four encoder windows, trained with common settings and evaluated on 40 development genomes (Supplementary Data 1, ablation_screen). **b**, F_1_ gain from coding-potential rescoring on the 100 genus-disjoint genomes, by ORF length, by encoder width and window lengths.

**Extended Data Fig 2:**
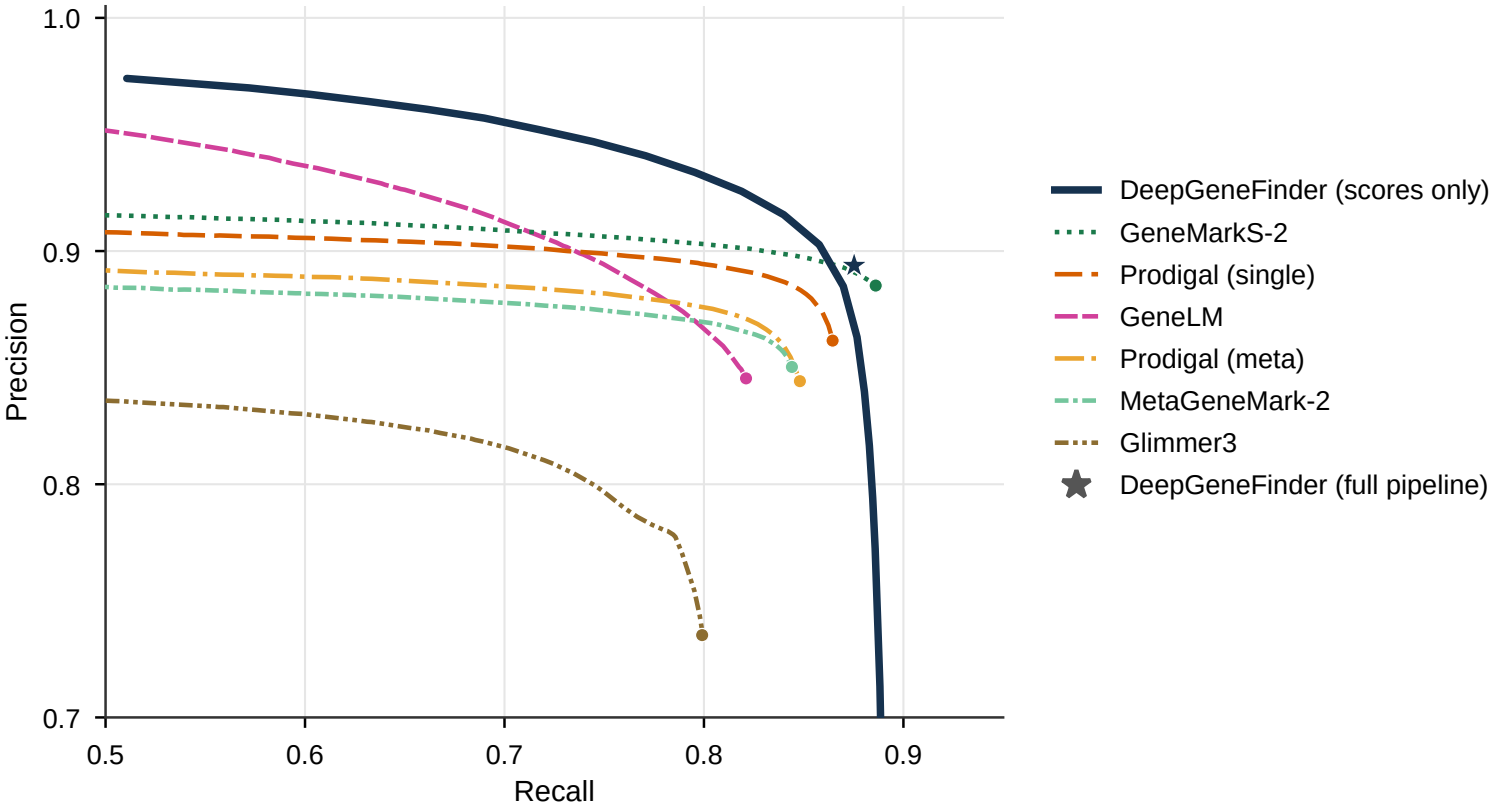
Precision–recall curves against RefSeq annotations. Evaluation on 100 genomes from genera absent from DGF training (exact matches, values in Extended Data Table 2). Each caller’s curve ranks its calls by its own score and ends at its operating point (dot). The DeepGeneFinder curve (scores only) ranks candidates by DGF’s score after selecting the best start per stop, including rescoring on contigs of 100 kbp and larger, but before overlap resolution and length-dependent thresholds. The star marks DGF’s final calls (full pipeline).

**Extended Data Fig 3:**
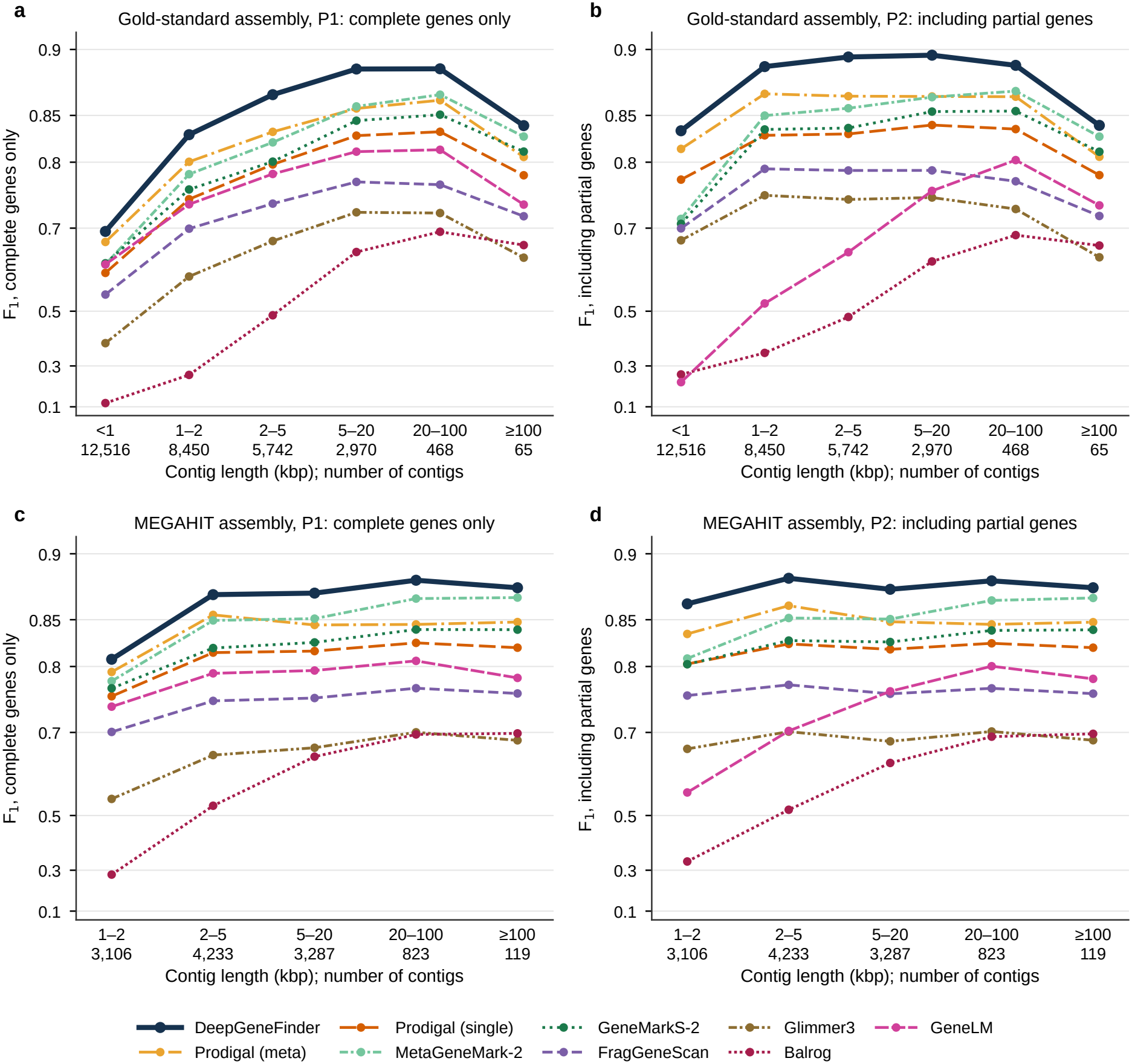
CAMI II performance by contig length. F_1_ on the gold-standard (**a, b**) and MEGAHIT (**c, d**) subsets for complete genes only (protocol P1; **a, c**) and including genes truncated at one contig edge (protocol P2; **b, d**). The vertical axis is logarithmic in 1 − F_1_. Numbers under the length labels give the contigs in each stratum. Evaluation follows Table 3.

**Extended Data Fig 4:**
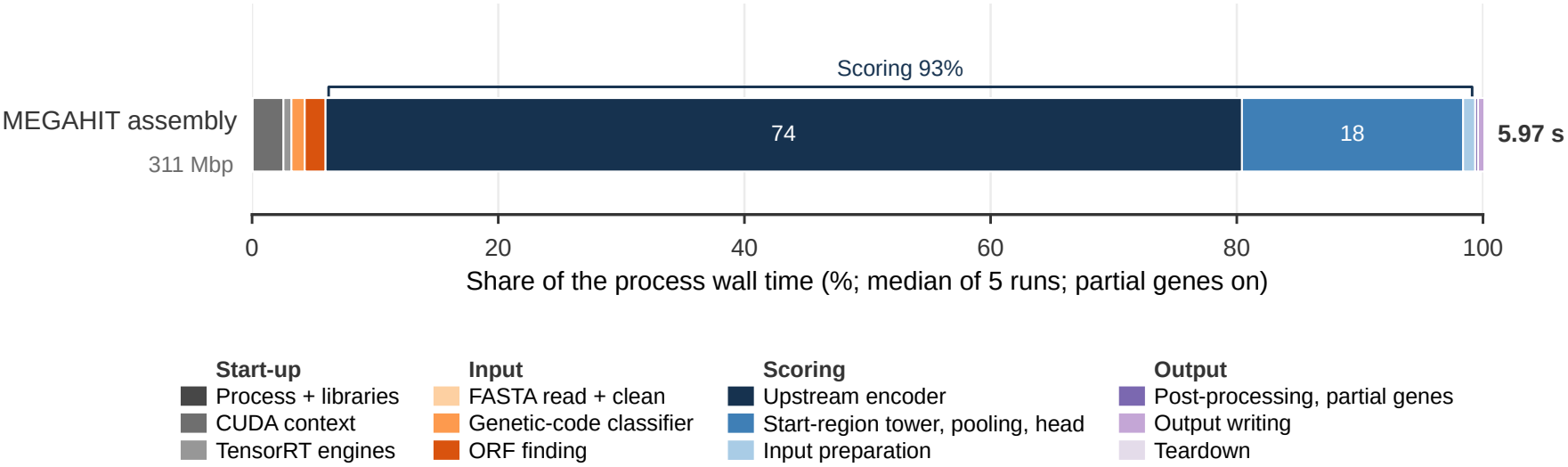
Runtime by processing stage. Stage contributions to median process time over five runs on the MEGAHIT subsample. Partial-gene calling, coding-potential rescoring and automatic genetic-code selection are enabled.

**Extended Data Fig 5:**
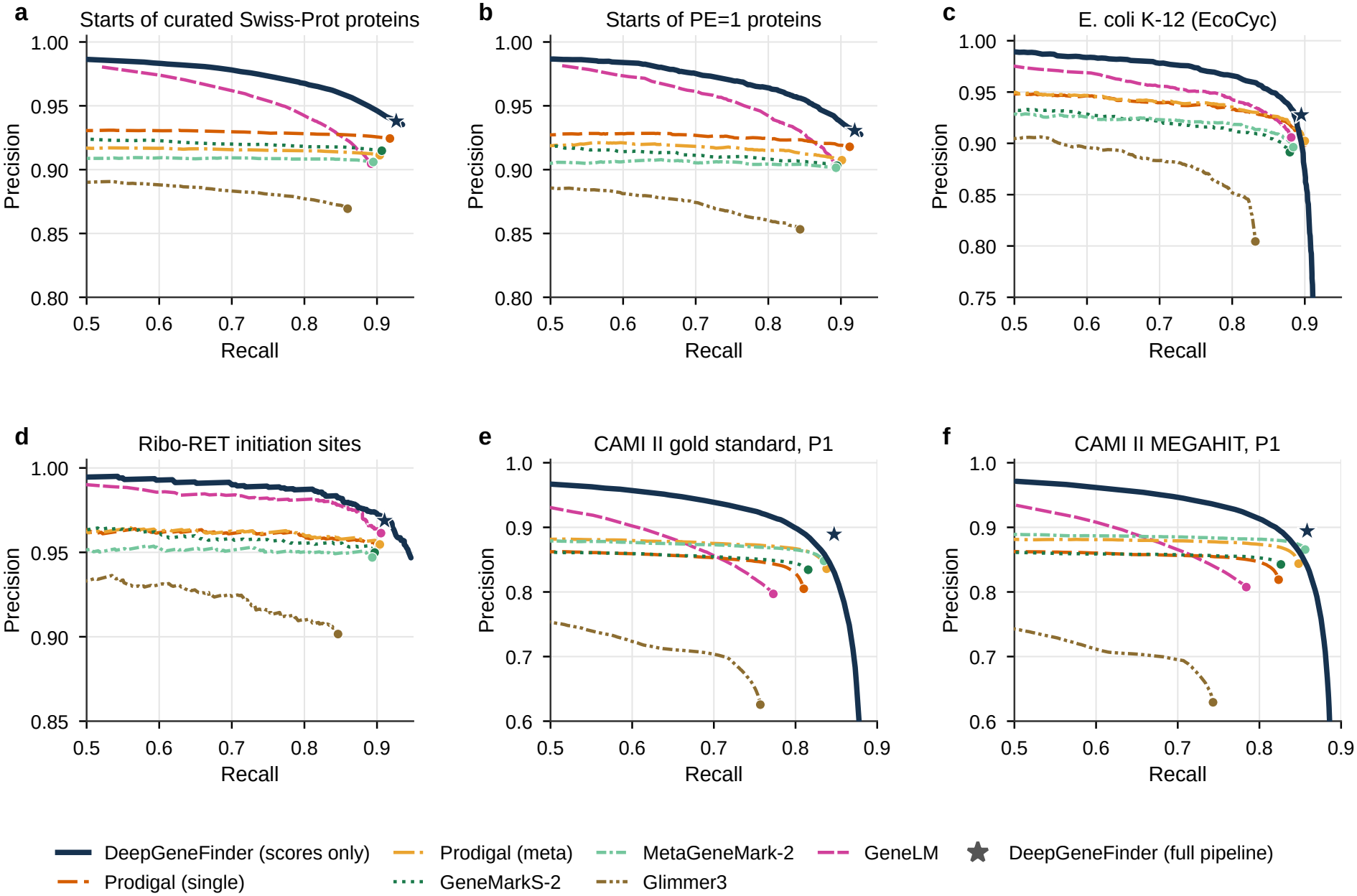
Precision–recall curves. **a**, Start sites of curated Swiss-Prot proteins in the 100 genus-disjoint genomes. **b**, The subset of starts linked to proteins with experimental evidence of existence. **c**, *E. coli* K-12 against the EcoCyc-linked annotation. **d**, Ribo-RET initiation sites in *E. coli* BW25113. **e, f**, CAMI II gold-standard and MEGAHIT assemblies, genus-disjoint subsets, P1. Panels a, b and d use the start-site metric and c, e and f exact gene matches. Each caller’s curve ranks its calls by its own score and ends at its operating point (dot). The DeepGeneFinder curve (scores only) ranks candidates by DGF’s score after selecting the best start per stop, including rescoring on contigs of 100 kbp and larger, but before overlap resolution and length-dependent thresholds. The star marks DGF’s final calls (full pipeline).

**Extended Data Fig 6:**
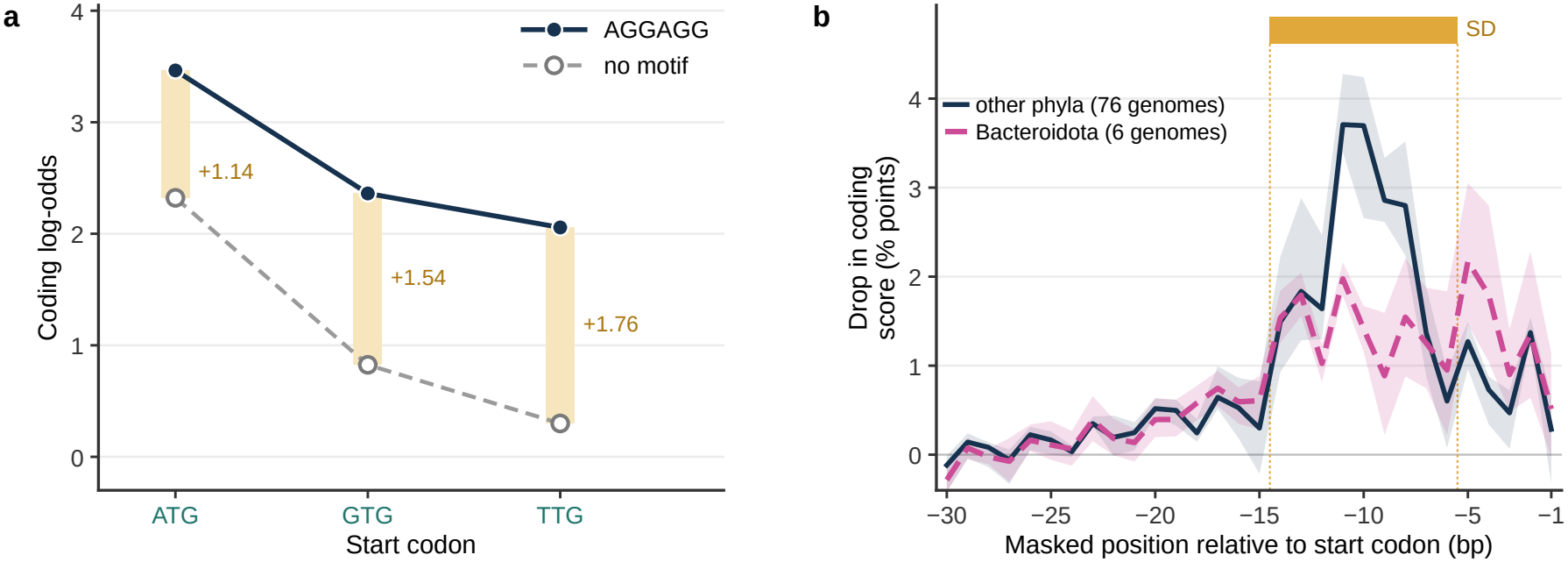
Start-codon and lineage effects on model scores. **a**, Coding log-odds after setting the start codon to ATG, GTG or TTG in the 3,000 genes from Fig. 3b, with or without AGGAGG at a 6-nt spacer. Numbers give the motif’s gain in log-odds. **b**, Upstream masking effects in six Bacteroidota genomes and 76 genomes from five other phyla, with shaded 95% bootstrap intervals (Bacteroidota) and ranges across phyla (other phyla). The bar marks the Shine–Dalgarno (SD) region.

**Extended Data Table 1:** Start-site accuracy for proteins with experimental evidence. Start-site precision, recall and micro-F_1_ for 12,919 start sites of curated Swiss-Prot proteins with experimental evidence of existence (UniProt PE=1), spanning 86 genomes from Table 1. PE=1 supports protein existence, not necessarily the initiating residue. Values are *±* s.d. over 10,000 bootstrap resamples of genomes, as in Table 1.

| Method | Precision | Recall | F<sub>1,*μ*</sub> |
|---|---|---|---|
| **DGF** | **0.931±0.019** | **0.919±0.019** | **0.925±0.019** |
| GeneMarkS-2 | 0.903±0.025 | 0.895±0.024 | 0.899±0.025 |
| Prodigal (single) | 0.918±0.022 | 0.912±0.022 | 0.915±0.022 |
| MetaGeneMark-2 | 0.901±0.024 | 0.893±0.023 | 0.897±0.023 |
| Prodigal (meta) | 0.907±0.026 | 0.901±0.026 | 0.904±0.026 |
| GeneLM | 0.903±0.026 | 0.893±0.026 | 0.898±0.026 |
| Glimmer3 | 0.853±0.030 | 0.844±0.029 | 0.848±0.029 |
| FragGeneScan | 0.835±0.025 | 0.809±0.026 | 0.822±0.025 |
| Balrog | 0.788±0.020 | 0.776±0.021 | 0.782±0.020 |
| *Speed variants* (encoder width; upstream/start window) |  |  |  |
| DGF (48; 90/60 bp) | 0.928±0.018 | 0.915±0.019 | 0.922±0.019 |
| DGF (16; 24/16 bp) | 0.921±0.019 | 0.907±0.020 | 0.914±0.019 |
| DGF (4; 16/8 bp) | 0.908±0.021 | 0.893±0.023 | 0.900±0.022 |

**Extended Data Table 2:** Agreement with RefSeq annotations. Exact-match precision, recall, micro-F_1_ (F_1,*μ*_) and macro-F_1_ (F_1,*M*_ ) on 100 genomes from genera absent from DGF training, *±* s.d. as in Table 1. RefSeq uses NCBI’s annotation pipeline (PGAP) ^15^, which combines protein homology with GeneMarkS-2+ predictions.

| Method | Precision | Recall | F<sub>1,*μ*</sub> | F<sub>1,*M*</sub> |
|---|---|---|---|---|
| **DGF** | **0.894** | 0.875 | 0.884±0.005 | **0.878±0.056** |
| GeneMarkS-2 | 0.885 | **0.886** | **0.886±0.005** | 0.877±0.063 |
| Prodigal (single) | 0.861 | 0.865 | 0.863±0.006 | 0.859±0.062 |
| MetaGeneMark-2 | 0.850 | 0.844 | 0.847±0.006 | 0.838±0.067 |
| Prodigal (meta) | 0.844 | 0.848 | 0.846±0.006 | 0.840±0.060 |
| GeneLM | 0.845 | 0.821 | 0.833±0.007 | 0.822±0.080 |
| Glimmer3 | 0.735 | 0.799 | 0.766±0.011 | 0.777±0.088 |
| FragGeneScan | 0.748 | 0.768 | 0.758±0.006 | 0.759±0.054 |
| Balrog | 0.706 | 0.714 | 0.710±0.009 | 0.720±0.072 |
| *Speed variants* (encoder width; upstream/start window) |  |  |  |  |
| DGF (48; 90/60 bp) | 0.891 | 0.872 | 0.881±0.005 | 0.876±0.056 |
| DGF (16; 24/16 bp) | 0.881 | 0.862 | 0.871±0.005 | 0.866±0.058 |
| DGF (4; 16/8 bp) | 0.860 | 0.845 | 0.853±0.005 | 0.847±0.060 |

**Extended Data Table 3:**
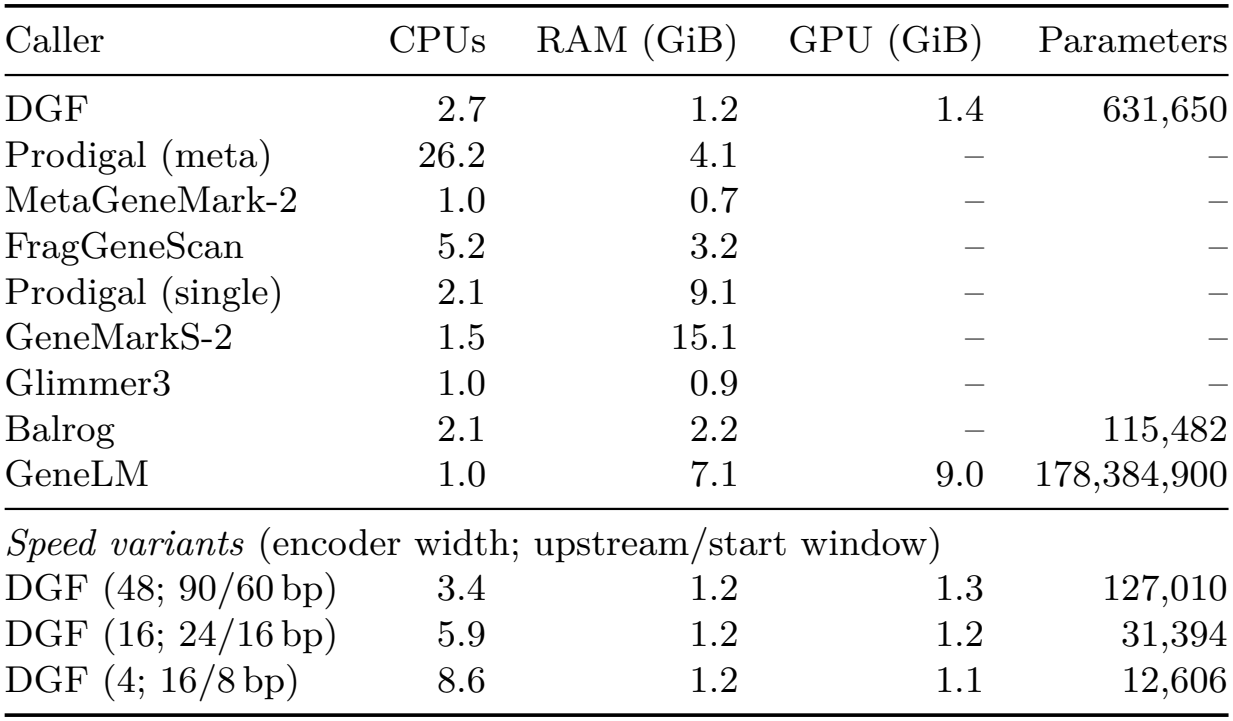
Computational resources on CAMI II. Mean number of logical CPUs in use (CPU time divided by wall time), peak resident memory (RAM) and peak GPU memory (–, no GPU) in the runs of Table 3. Callers that take a thread count were given all 32 logical CPUs. DGF’s peak GPU memory was sampled every 20 ms. Parameters, number of network parameters (–, no neural network).

| Caller | CPUs | RAM (GiB) | GPU (GiB) | Parameters |
|---|---|---|---|---|
| DGF | 2.7 | 1.2 | 1.4 | 631,650 |
| Prodigal (meta) | 26.2 | 4.1 | – | – |
| MetaGeneMark-2 | 1.0 | 0.7 | – | – |
| FragGeneScan | 5.2 | 3.2 | – | – |
| Prodigal (single) | 2.1 | 9.1 | – | – |
| GeneMarkS-2 | 1.5 | 15.1 | – | – |
| Glimmer3 | 1.0 | 0.9 | – | – |
| Balrog | 2.1 | 2.2 | – | 115,482 |
| GeneLM | 1.0 | 7.1 | 9.0 | 178,384,900 |
| *Speed variants* (encoder width; upstream/start window) |  |  |  |  |
| DGF (48; 90/60 bp) | 3.4 | 1.2 | 1.3 | 127,010 |
| DGF (16; 24/16 bp) | 5.9 | 1.2 | 1.2 | 31,394 |
| DGF (4; 16/8 bp) | 8.6 | 1.2 | 1.1 | 12,606 |

**Extended Data Table 4:** Generalization to archaea. Mean exact-boundary F_1_ (*±* s.d. among genomes) against NCBI annotations for 175 archaeal genomes, each from a different genus, and by NCBI class.

| Class | *n* | F<sub>1</sub> |
|---|---|---|
| All | 175 | 0.834 ± 0.071 |
| Halobacteria | 70 | 0.869 ± 0.026 |
| Thermoprotei | 31 | 0.741 ± 0.078 |
| Methanomicrobia | 23 | 0.854 ± 0.033 |
| Thermoplasmata | 9 | 0.811 ± 0.049 |
| Nitrososphaeria | 6 | 0.780 ± 0.087 |
| Methanococci | 5 | 0.888 ± 0.013 |
| Methanobacteria | 5 | 0.888 ± 0.037 |
| Other | 26 | 0.833 ± 0.073 |

## References

[1] Tatiana A. Gurbich, Alexandre Almeida, Martin Beracochea, et al. MGnify genomes: a resource for biome-specific microbial genome catalogues. J. Mol. Biol., 435(14):168016, 2023.

[2] Alexandre Lomsadze, Karl Gemayel, Shiyuyun Tang, and Mark Borodovsky. Modeling leaderless transcription and atypical genes results in more accurate gene prediction in prokaryotes. Genome Res., 28(7):1079–1089, 2018.

[3] Karl Gemayel, Alexandre Lomsadze, and Mark Borodovsky. MetaGeneMark-2: improved gene prediction in metagenomes. bioRxiv, 2022. 10.1101/2022.07.25.500264.

[4] Doug Hyatt, Philip F LoCascio, Loren J Hauser, and Edward C Uberbacher. Gene and translation initiation site prediction in metagenomic sequences. Bioinformatics, 28(17):2223–2230, 2012.

[5] Doug Hyatt, Gwo-Liang Chen, Philip F LoCascio, Miriam L Land, Frank W Larimer, and Loren J Hauser. Prodigal: prokaryotic gene recognition and translation initiation site identification. BMC Bioinformatics, 11(1):119, 2010.

[6] Arthur L Delcher, Kirsten A Bratke, Edwin C Powers, and Steven L Salzberg. Identifying bacterial genes and endosymbiont DNA with Glimmer. Bioinformatics, 23(6):673–679, 2007.

[7] Mina Rho, Haixu Tang, and Yuzhen Ye. FragGeneScan: predicting genes in short and error-prone reads. Nucleic Acids Res., 38(20):e191, 2010.

[8] Markus J Sommer and Steven L Salzberg. Balrog: A universal protein model for prokaryotic gene prediction. PLoS Comput. Biol., 17(2):e1008727, 2021.

[9] Genereux Akotenou and Achraf El Allali. Genomic language models (gLMs) decode bacterial genomes for improved gene prediction and translation initiation site identification. Brief. Bioinform., 26(4):bbaf311, 2025.

[10] Nicholas J Dimonaco, Wayne Aubrey, Kim Kenobi, Amanda Clare, and Christopher J Creevey. No one tool to rule them all: prokaryotic gene prediction tool annotations are highly dependent on the organism of study. Bioinformatics, 38(5):1198–1207, 2022.

[11] Zackary I Johnson and Sallie W Chisholm. Properties of overlapping genes are conserved across microbial genomes. Genome Res., 14(11):2268–2272, 2004. doi: 10.1101/gr.2433104.

[12] Martin Larralde. Pyrodigal: Python bindings and interface to Prodigal, an efficient method for gene prediction in prokaryotes. J. Open Source Softw., 7(72):4296, 2022.

[13] The UniProt Consortium. UniProt: the Universal Protein Knowledgebase in 2023. Nucleic Acids Res., 51(D1):D523–D531, 2023.

[14] Nuala A O’Leary et al. Reference sequence (RefSeq) database at NCBI: current status, taxonomic expansion, and functional annotation. Nucleic Acids Res., 44(D1):D733–D745, 2016.

[15] Tatiana Tatusova, Michael DiCuccio, Azat Badretdin, Vyacheslav Chetvernin, Eric P Nawrocki, Leonid Zaslavsky, Alexandre Lomsadze, Kim D Pruitt, Mark Borodovsky, and James Ostell. NCBI prokaryotic genome annotation pipeline. Nucleic Acids Res., 44(14):6614–6624, 2016.

[16] Wenjun Li, Kathleen R O’Neill, Daniel H Haft, Michael DiCuccio, Vyacheslav Chetvernin, Azat Badretdin, George Coulouris, Farideh Chitsaz, Myra K Derbyshire, A Scott Durkin, Noreen R Gonzales, Marc Gwadz, Christopher J Lanczycki, James S Song, Narmada Thanki, Jiyao Wang, Roxanne A Yamashita, Mingzhang Yang, Chanjuan Zheng, Aron Marchler-Bauer, and Françoise Thibaud-Nissen. RefSeq: expanding the Prokaryotic Genome Annotation Pipeline reach with protein family model curation. Nucleic Acids Res., 49(D1):D1020–D1028, 2021.

[17] Ingrid M Keseler et al. The EcoCyc database in 2021. Front. Microbiol., 12:711077, 2021.

[18] Sezen Meydan, James Marks, Dorota Klepacki, et al. Retapamulin-assisted ribosome profiling reveals the alternative bacterial proteome. Mol. Cell, 74(3):481–493, 2019.

[19] Fernando Meyer, Adrian Fritz, Zhi-Luo Deng, David Koslicki, Till Robin Lesker, Alexey Gurevich, Gary Robertson, Mohammed Alser, Dmitry Antipov, Francesco Beghini, et al. Critical assessment of metagenome interpretation: the second round of challenges. Nat. Methods, 19(4):429–440, 2022. doi: 10.1038/s41592-022-01431-4.

[20] John Shine and Lynn Dalgarno. The 3′-terminal sequence of Escherichia coli 16S ribosomal RNA: complementarity to nonsense triplets and ribosome binding sites. Proc. Natl Acad. Sci. USA, 71(4):1342–1346, 1974.

[21] Elfar Torarinsson, Hans-Peter Klenk, and Roger A. Garrett. Divergent transcriptional and translational signals in Archaea. Environ. Microbiol., 7(1):47–54, 2005. doi: 10.1111/j.1462-2920.2004.00674.x.

[22] Omri Wurtzel, Rajat Sapra, Feng Chen, et al. A single-base resolution map of an archaeal transcriptome. Genome Res., 20(1):133–141, 2010. doi: 10.1101/gr.100396.109.

[23] Adam Paszke, Sam Gross, Francisco Massa, Adam Lerer, James Bradbury, et al. PyTorch: an imperative style, high-performance deep learning library. In Advances in Neural Information Processing Systems 32 (NeurIPS), pages 8024–8035, 2019.

[24] NVIDIA Corporation. NVIDIA TensorRT: a high-performance deep learning inference library. https://developer.nvidia.com/tensorrt, 2025. Version 10.8.

[25] Eric W Sayers, Mark Cavanaugh, Karen Clark, Kim D Pruitt, Stephen T Sherry, Linda Yankie, and Ilene Karsch-Mizrachi. GenBank 2024 update. Nucleic Acids Res., 52(D1):D134–D137, 2024. doi: 10.1093/nar/gkad903.

[26] Tsung-Yi Lin, Priya Goyal, Ross Girshick, Kaiming He, and Piotr Dollár. Focal loss for dense object detection. In Proceedings of the IEEE International Conference on Computer Vision (ICCV), pages 2980–2988, 2017.

[27] Zhe Cao, Tao Qin, Tie-Yan Liu, Ming-Feng Tsai, and Hang Li. Learning to rank: from pairwise approach to listwise approach. In Proceedings of the 24th International Conference on Machine Learning (ICML), pages 129–136, 2007.

[28] Ilya Loshchilov and Frank Hutter. Decoupled weight decay regularization. In International Conference on Learning Representations (ICLR), 2019.

[29] Fabian Pedregosa, Gaël Varoquaux, Alexandre Gramfort, Vincent Michel, Bertrand Thirion, et al. Scikit-learn: machine learning in Python. J. Mach. Learn. Res., 12:2825–2830, 2011.

[30] James W Fickett and Chang-Shung Tung. Assessment of protein coding measures. Nucleic Acids Res., 20(24):6441–6450, 1992. doi: 10.1093/nar/20.24.6441.

[31] Jon Kleinberg and Éva Tardos. Algorithm Design. Addison-Wesley, Boston, 2006.

[32] Christiam Camacho, George Coulouris, Vahram Avagyan, Ning Ma, Jason Papadopoulos, Kevin Bealer, and Thomas L. Madden. BLAST+: architecture and applications. BMC Bioinformatics, 10:421, 2009. doi: 10.1186/1471-2105-10-421.

[33] Dinghua Li, Chi-Man Liu, Ruibang Luo, Kunihiko Sadakane, and Tak-Wah Lam. MEGAHIT: an ultra-fast single-node solution for large and complex metagenomics assembly via succinct de Bruijn graph. Bioinformatics, 31(10):1674–1676, 2015. doi: 10.1093/bioinformatics/btv033.

