## Supplementary Information: Supplementary Tables 1 for "DeepGeneFinder: a fast, accurate gene caller for prokaryotes and metagenomes"

*Correspondence: davidbur@tauex.tau.ac.il


Supplementary Data 1 (separate PDF file) lists the accession of every genome used in this study and the sets it belongs to.

**Supplementary Table 1: Genes cut by a contig edge on the CAMI II MEGAHIT assembly.** Recall under protocol P2, which scores complete genes and also credits genes truncated at one contig edge, by gene class, and false partial calls, over all contigs of the 161 source genomes whose genus is absent from DGF's training set, as in Table 3. –, no partial calls.

| | Recall, P2 | | | False partial calls | |
|---|---|---|---|---|---|
| | Complete | $5'$-cut | $3'$-cut | $5'$-partial | $3'$-partial |
| Caller | $n = 79{,}386$ | 4,094 | 3,995 | | |
| DGF | **0.858** | 0.919 | **0.866** | **295** | **416** |
| Prodigal (meta) | 0.848 | 0.945 | 0.843 | 567 | 718 |
| MetaGeneMark-2 | 0.856 | **0.979** | 0.857 | 1,261 | 863 |
| FragGeneScan | 0.771 | 0.885 | 0.751 | 620 | 963 |
| Prodigal (single) | 0.823 | 0.932 | 0.817 | 818 | 945 |
| GeneMarkS-2 | 0.826 | 0.978 | 0.836 | 1,210 | 1,009 |
| Glimmer3 | 0.743 | 0.908 | 0.708 | 500 | 1,305 |
| Balrog | 0.659 | 0.574 | 0.172 | 750 | 1,169 |
| GeneLM | 0.784 | 0.458 | 0.001 | – | – |

**Supplementary Table 2: Automatic selection of the translation table.** Stage 1 is a decision tree over long-ORF statistics of the input; stage 2 runs when stage 1 selects table 4 or 25. Long ORFs span at least 300 codons from the first ATG, GTG or TTG after the previous stop, in all six frames. Set A uses the table-11 stops (TAA, TAG, TGA) and set B ignores TGA (tables 4 and 25). The first matching rule applies.

*Stage 1: decision tree*
Features: $r$, long set-A ORFs divided by long set-B ORFs; $t$, internal in-frame TGA codons per codon in long set-B ORFs; $a$, length of the longest set-A ORF (codons).

| Rule | Condition | Table |
|---|---|---|
| 1 | $a \geq 1{,}500$, unless $r < 0.43$ and $t < 0.0103$ | 11 |
| 2 | $t \geq 0.012$ | 25 |
| 3 | $t < 0.003$ | 11 |
| 4 | $r < 0.55$ | 4 |
| 5 | otherwise | 11 |

*Stage 2: TGA read-through test*

Each internal TGA of a long set-B ORF (at most about 512 ORFs, deterministic sample) is scored on the 80 codons on each side under six frame models and a noncoding model learned from the input's long set-B ORFs. A TGA continues the gene when the ORF's own frame scores best on both sides. The binomial log-likelihood ratio (LLR) of continuing TGAs, with probability 0.7 under sense and 0.2 under stop, decides the table.

| | | |
|---|---|---|
| | LLR $\geq \ln 1000$ | 4 or 25 (stage 1) |
| | LLR $\leq -\ln 5$ | 11 |
| | in between: stage 1 table if it rests on $\geq 2$ long set-B ORFs | otherwise 11 |

**Supplementary Table 3: Software, model and database versions.**

| Item | Version, release or date |
| --- | --- |
| *Software* | |
| DGF (default model) | checkpoint `lean_cl1_edge.pt` (release 0.2.4; sha256 `be6a6606...069e5d`), 631,650 parameters; PyTorch 2.7.1, TensorRT 10.8, scikit-learn 1.7.1 |
| DGF C++ engine (timing) | release 0.2.4; CUDA 12.0, NVIDIA driver 580.178.04 |
| Prodigal | `pyrodigal` 3.7.1 (single-genome and metagenomic modes) |
| GeneMarkS-2 / MetaGeneMark-2 | drivers 1.15 / 1.01 |
| Glimmer3, FragGeneScan, Balrog | 3.02, 1.32, 0.5.1 (Bioconda, installed 20 July 2026) |
| Balrog dependencies | PyTorch 2.2.2 (CPU build), MMseqs2 18.8cc5c |
| ELPH (Glimmer3's motif step) | 1.0.1 (source release of the University of Maryland CBCB) |
| GeneLM | code commit `f05cabf` (11 March 2026), torch 2.13.0, transformers 5.14.1; Hugging Face checkpoints `BacteriaCDS-DNABERT-K6-89M` revision `f1adb8a` (weights from its safetensors conversion `335c367`) and `BacteriaTIS-DNABERT-K6-89M` revision `1e14ff0` (`88565ec`), downloaded 23 July 2026; 89.2 million parameters each |
| BLAST+ | 2.12.0 |
| Ribo-RET read processing | cutadapt 5.2, mappy 2.31 (minimap2) |
| MEGAHIT reference-gene placement | minimap2 2.28-r1209 (static release binary) |
| SciPy, NumPy | 1.13.1, 2.0.2 |
| *Genome sets (NCBI RefSeq)* | |
| Genus-disjoint panel | annotation releases 8 August 2024 to 20 July 2026 (11 of 100 GFFs without a release header); downloaded 24 July and 15 August 2026 |
| Training corpus | releases 3 July 2024 to 23 April 2026; downloaded 28 April and 29 April 2026 |
| Development set | releases 22 July 2024 to 19 April 2026; downloaded 28 April and 29 April 2026 |
| Table-4/25 training slice | releases 3 August 2024 to 5 August 2026 (27 GenBank metagenome-assembled genomes without a RefSeq release); downloaded 23 August 2026 |
| *E. coli* K-12 MG1655 | GCF_000005845.2, downloaded 20 August 2026 |
| *E. coli* BW25113 (Ribo-RET) | GCF_000750555.1, annotation release 9 June 2025 |
| Archaeal genomes (Extended Data Table 4) | 175 complete genomes, one per genus, NCBI Datasets, downloaded 28 October 2026 (Supplementary Data 1) |
| *Curated references* | |
| UniProtKB/Swiss-Prot | reviewed proteins per organism via the UniProt REST API, downloaded 15 August 2026 |
| Ribo-RET reads | SRA BioProject PRJNA503765, library `RET_BWK` |
| CAMI II | marine dataset, gold-standard assembly of sample 0 and the pooled MEGAHIT assembly |

**Supplementary Table 4: Settings of the other callers.** Each caller ran as one process on a whole genome (the genus-disjoint panel and both *E. coli* genomes) or on a whole CAMI II contig set, with translation table 11 where the tool takes one.

| Caller | Genomes | CAMI II contigs |
| --- | --- | --- |
| Prodigal (single) | `pyrodigal`, single-genome mode trained on the genome (records joined by `TTAATTAATTAA` spacers) | `pyrodigal -p single`, one model trained on all contigs |
| Prodigal (meta) | `pyrodigal`, metagenomic mode | `pyrodigal -p meta` |
| GeneMarkS-2 | self-trained on each genome (`--genome-type bacteria --gcode 11`) | one self-trained run on all contigs, same options |
| MetaGeneMark-2 | pre-trained metagenomic models (`run_mgm2.pl`, default options) | as for genomes |
| Glimmer3 | the authors' iterated protocol (first pass, ELPH ribosome-binding-site motif and start-codon usage, second pass), circular genome, trained on all records joined as for Prodigal; fixed ELPH seed | as for genomes, with linear sequences and genes that run off a contig end reported (`-l -X`) |
| FragGeneScan | `-complete=1 -train=complete` | as for genomes |
| Balrog | `--table 11` | as for genomes, in consecutive chunks of 50 contigs because a crash loses the whole run; it crashed on 1,726 gold-standard contigs of 150–488 bp, which received no calls |
| GeneLM | released weights (`run_single.py`) on the GPU, with its own start codons (ATG, GTG, TTG, CTG) and complete genes only | as for genomes |
