## Supplementary Data 1: genome sets used in this study for "DeepGeneFinder: a fast, accurate gene caller for prokaryotes and metagenomes"

One row per NCBI assembly in sheet 'Genomes'; a set column reads 'yes' when the genome belongs to that set. A genome can belong to several sets. CAMI II source genomes are defined by the CAMI II marine dataset.

PDF version of the spreadsheet `Supplementary_Data_1.xlsx`, for review. Each genome row lists, under *sets*, the set columns of the spreadsheet that read ‘yes’.

| Column | Genomes | Description |
|---|---:|---|
| `train_t11` | 668 | Network training, translation table 11 (first 668 of the 684 table-11 training/tuning genomes, sorted by file name) |
| `train_t4` | 105 | Network training, translation table 4 |
| `train_t25` | 27 | Network training, translation table 25 (GenBank annotation; no RefSeq record) |
| `validation` | 16 | Validation: checkpoint selection, threshold tuning and fitting of the partial-gene classifiers, never seen by the network (last 16 of the 684) |
| `threshold_tuning` | 32 | Length-threshold tuning (32 genomes: the last 16 training genomes and the 16 validation genomes) |
| `rescoring_training` | 50 | Training of the rescoring step (re-ranker) for contigs of at least 100 kbp (50 network-training genomes) |
| `partial_hexamer` | 150 | Hexamer table of the partial-gene caller (150 network-training genomes) |
| `development` | 98 | Development genomes: design decisions, decoder ablation and the model-interpretation analyses of Fig. 3 and Extended Data Fig. 6 (98 table-11 genomes, disjoint from training) |
| `ablation_screen` | 40 | Subset of the development genomes used for the window ablations of Extended Data Fig. 1a (first 40 by file name) |
| `genus_disjoint_test` | 100 | Whole-genome test panel: genera absent from DGF's training data (Table 1, Extended Data Tables 1-2 and Extended Data Figs. 1b, 2 and 5a,b) |
| `ecoli_reference` | 2 | E. coli references of Table 2 (EcoCyc: K-12 MG1655; Ribo-RET: BW25113) |
| `archaea` | 175 | Archaeal genomes, one per genus (Extended Data Table 4) |

file_stem: FASTA/GFF name used by the code; set order (e.g. the first 668 training genomes) is sorted file_stem order.

| accession | organism | genus | table | file_stem | sets |
|---|---|---|---|---|---|
| GCF_013267415.1 | Abiotrophia defectiva strain FDAARGOS_785 | Abiotrophia | 11 | abiotrophia_defectiva | train_t11, partial_hexamer |
| GCF_001989575.1 | Abyssicoccus albus strain S31 | Abyssicoccus | 11 | abyssicoccus_albus | train_t11 |
| GCF_000018105.1 | Acaryochloris marina MBIC11017 | Acaryochloris | 11 | acaryochloris_marina_mbic11017 | train_t11 |
| GCF_004359375.1 | Acetilactobacillus jinshanensis strain HSLZ-75 | Acetilactobacillus | 11 | acetilactobacillus_jinshanensis | train_t11 |
| GCF_000015865.1 | Acetivibrio thermocellus ATCC 27405 | Acetivibrio | 11 | acetivibrio_thermocellus_atcc_27405 | train_t11, partial_hexamer |
| GCF_000144695.1 | Acetohalobium arabaticum DSM 5501 | Acetohalobium | 11 | acetohalobium_arabaticum_dsm_5501 | train_t11 |
| GCF_000967915.1 | Paracholeplasma brassicae | Paracholeplasma | 11 | acholeplasma_brassicae | train_t11 |
| GCF_000025305.1 | Acidaminococcus fermentans DSM 20731 | Acidaminococcus | 11 | acidaminococcus_fermentans_dsm_20731 | train_t11 |
| GCF_000202835.1 | Acidiphilium multivorum AIU301 | Acidiphilium | 11 | acidiphilium_multivorum_aiu301 | train_t11, partial_hexamer |
| GCF_000015025.1 | Acidothermus cellulolyticus 11B | Acidothermus | 11 | acidothermus_cellulolyticus_11b | train_t11 |
| GCF_000022305.1 | [Acidovorax] ebreus TPSY | Acidovorax | 11 | acidovorax_ebreus_tpsy | train_t11 |
| GCF_029024105.1 | Acinetobacter lwoffii strain DSM 2403 | Acinetobacter | 11 | acinetobacter_lwoffii | train_t11 |
| GCF_016756395.1 | Actinacidiphila reveromycinica strain SN-593 | Actinacidiphila | 11 | actinacidiphila_reveromycinica | train_t11 |
| GCF_002234535.1 | Actinoalloteichus hoggarensis strain DSM 45943 | Actinoalloteichus | 11 | actinoalloteichus_hoggarensis | train_t11, partial_hexamer |
| GCF_041897805.1 | Actinokineospora auranticolor strain DSM 44650 | Actinokineospora | 11 | actinokineospora_auranticolor | train_t11 |
| GCF_019175365.1 | Actinomadura graeca strain 32-07 | Actinomadura | 11 | actinomadura_graeca | train_t11 |
| GCF_016127955.1 | Actinomyces oris strain FDAARGOS_1051 | Actinomyces | 11 | actinomyces_oris | train_t11 |
| GCF_003711105.1 | Actinoplanes teichomyceticus ATCC 31121 | Actinoplanes | 11 | actinoplanes_teichomyceticus_atcc_31121 | train_t11, partial_hexamer |
| GCF_002263515.1 | Actinopolyspora erythraea strain YIM 90600 | Actinopolyspora | 11 | actinopolyspora_erythraea | train_t11 |
| GCF_000023245.1 | Actinosynnema mirum DSM 43827 | Actinosynnema | 11 | actinosynnema_mirum_dsm_43827 | train_t11 |
| GCF_000724605.1 | Actinotignum schaalii strain CCUG 27420 | Actinotignum | 11 | actinotignum_schaalii | train_t11 |
| GCF_000478885.1 | Adlercreutzia equolifaciens DSM 19450 | Adlercreutzia | 11 | adlercreutzia_equolifaciens_dsm_19450 | train_t11 |
| GCF_009910365.1 | Aequoribacter fuscus strain IMCC3088 | Aequoribacter | 11 | aequoribacter_fuscus | train_t11, partial_hexamer |
| GCF_001543285.1 | Aerococcus viridans strain CCUG4311 | Aerococcus | 11 | aerococcus_viridans | train_t11 |
| GCF_900637545.1 | Aeromonas encheleia strain NCTC12917 | Aeromonas | 11 | aeromonas_encheleia | train_t11 |
| GCF_011046895.1 | Affinirhizobium rhizoryzae strain DSM 29514 | Affinirhizobium | 11 | affinirhizobium_rhizoryzae | train_t11 |
| GCF_000218565.1 | Afipia carboxidovorans OM5 | Afipia | 11 | afipia_carboxidovorans_om5 | train_t11, partial_hexamer |
| GCF_019670105.1 | Agarivorans albus strain JCM 21469 | Agarivorans | 11 | agarivorans_albus | train_t11 |
| GCF_022453685.1 | Agathobacter rectalis strain VPI 0990 | Agathobacter | 11 | agathobacter_rectalis | train_t11 |
| GCF_016613535.2 | Agrilutibacter solisilvae strain R19 | Agrilutibacter | 11 | agrilutibacter_solisilvae | train_t11 |
| GCF_004135405.1 | Agromyces protaetiae strain FW100M-8 | Agromyces | 11 | agromyces_protaetiae | train_t11 |
| GCF_019343455.1 | Alcaligenes ammonioxydans strain HO-1 | Alcaligenes | 11 | alcaligenes_ammonioxydans | train_t11, partial_hexamer |
| GCF_000009365.1 | Alcanivorax borkumensis SK2 | Alcanivorax | 11 | alcanivorax_borkumensis_sk2 | train_t11 |
| GCF_013372265.1 | Aliarcobacter cibarius strain LMG 21996 | Aliarcobacter | 11 | aliarcobacter_cibarius | train_t11 |
| GCF_000204645.1 | Alicycliphilus denitrificans K601 | Alicycliphilus | 11 | alicycliphilus_denitrificans_k601 | train_t11 |
| GCF_026651875.1 | Alicyclobacillus fastidiosus strain DSM 17978 | Alicyclobacillus | 11 | alicyclobacillus_fastidiosus | train_t11, partial_hexamer |
| GCF_025145845.1 | Alistipes shahii WAL 8301 | Alistipes | 11 | alistipes_shahii_wal_8301 | train_t11 |
| GCF_029094545.1 | Alkalihalophilus pseudofirmus strain DSM 8715 | Alkalihalophilus | 11 | alkalihalophilus_pseudofirmus | train_t11 |
| GCF_000014785.1 | Alkalilimnicola ehrlichii MLHE-1 | Alkalilimnicola | 11 | alkalilimnicola_ehrlichii_mlhe_1 | train_t11 |
| GCF_026427595.1 | Alkalimarinus sediminis strain FA028 | Alkalimarinus | 11 | alkalimarinus_sediminis | train_t11 |
| GCF_000018325.1 | Alkaliphilus oremlandii OhILAs | Alkaliphilus | 11 | alkaliphilus_oremlandii_ohilas | train_t11, partial_hexamer |
| GCF_000300005.1 | Alloalcanivorax dieselolei B5 | Alloalcanivorax | 11 | alloalcanivorax_dieselolei_b5 | train_t11 |
| GCF_028743495.1 | Allobacillus halotolerans strain BCRC 17939 | Allobacillus | 11 | allobacillus_halotolerans | train_t11 |
| GCF_000025485.1 | Allochromatium vinosum DSM 180 | Allochromatium | 11 | allochromatium_vinosum_dsm_180 | train_t11 |
| GCF_012222965.1 | Allofrancisella inopinata strain SYSU YG23 | Allofrancisella | 11 | allofrancisella_inopinata | train_t11, partial_hexamer |
| GCF_000092125.1 | Allomeiothermus silvanus DSM 9946 | Allomeiothermus | 11 | allomeiothermus_silvanus_dsm_9946 | train_t11 |
| GCF_045788535.1 | Tamlana fucoidanivorans strain CW2-9 | Tamlana | 11 | allotamlana_fucoidanivorans | train_t11 |
| GCF_000968055.1 | Alteracholeplasma palmae J233 | Alteracholeplasma | 11 | alteracholeplasma_palmae_j233 | train_t11 |
| GCF_001663155.1 | Altererythrobacter ishigakiensis strain NBRC 107699 | Altererythrobacter | 11 | altererythrobacter_ishigakiensis | train_t11 |
| GCF_001562195.1 | Alteromonas stellipolaris strain R10SW13 | Alteromonas | 11 | alteromonas_stellipolaris | train_t11, partial_hexamer |
| GCF_020162295.1 | Alysiella filiformis DSM 16848 | Alysiella | 11 | alysiella_filiformis_dsm_16848 | train_t11 |
| GCF_010537335.1 | Amedibacterium intestinale strain 9CBEGH2 | Amedibacterium | 11 | amedibacterium_intestinale | train_t11 |
| GCF_000025885.1 | Aminobacterium colombiense DSM 12261 | Aminobacterium | 11 | aminobacterium_colombiense_dsm_12261 | train_t11 |
| GCF_000024605.1 | Ammonifex degensii KC4 | Ammonifex | 11 | ammonifex_degensii_kc4 | train_t11, partial_hexamer |
| GCF_000307165.1 | Amphibacillus xylanus NBRC 15112 | Amphibacillus | 11 | amphibacillus_xylanus_nbrc_15112 | train_t11 |
| GCF_024347275.1 | Amphritea japonica strain JCM 14782 | Amphritea | 11 | amphritea_japonica | train_t11 |
| GCF_001936335.1 | Amylolactobacillus amylophilus DSM 20533 = JCM 1125 strain DSM 20533 | Amylolactobacillus | 11 | amylolactobacillus_amylophilus_dsm_20533 | train_t11 |

| `accession` | **organism** | **genus** | **table** | `file_stem` | **sets** |
|---|---|---|---|---|---|
| GCF_000317695.1 | Anabaena cylindrica PCC 7122 | Anabaena | 11 | anabaena_cylindrica_pcc_7122 | train_t11 |
| GCF_016127475.1 | Anaerococcus vaginalis strain FDAARGOS_988 | Anaerococcus | 11 | anaerococcus_vaginalis | train_t11, partial_hexamer |
| GCF_014218335.1 | Anaerocolumna cellulosilytica strain SN021 | Anaerocolumna | 11 | anaerocolumna_cellulosilytica | train_t11 |
| GCF_002007645.1 | Anaerohalosphaera lusitana strain ST-NAGAB-D1 | Anaerohalosphaera | 11 | anaerohalosphaera_lusitana | train_t11 |
| GCF_000199675.1 | Anaerolinea thermophila UNI-1 | Anaerolinea | 11 | anaerolinea_thermophila_uni_1 | train_t11 |
| GCF_000022145.1 | Anaeromyxobacter dehalogenans 2CP-1 | Anaeromyxobacter | 11 | anaeromyxobacter_dehalogenans_2cp_1 | train_t11, partial_hexamer |
| GCF_001561955.1 | Anaerotignum propionicum DSM 1682 strain X2 | Anaerotignum | 11 | anaerotignum_propionicum_dsm_1682 | train_t11 |
| GCF_025146135.1 | Anaerotruncus colihominis strain DSM 17241 | Anaerotruncus | 11 | anaerotruncus_colihominis | train_t11 |
| GCF_000024505.1 | Anaplasma centrale str. Israel | Anaplasma | 11 | anaplasma_centrale_str_israel | train_t11 |
| GCF_000092925.1 | Ancylobacter novellus DSM 506 | Ancylobacter | 11 | ancylobacter_novellus_dsm_506 | train_t11 |
| GCF_001042715.1 | Andreesenella acetica strain DSM 1496 | Andreesenella | 11 | andreesenella_acetica | train_t11, partial_hexamer |
| GCF_002355375.1 | Aneurinibacillus soli strain CB4 | Aneurinibacillus | 11 | aneurinibacillus_soli | train_t11 |
| GCF_001634285.1 | Anoxybacteroides amylolyticum strain DSM 15939 | Anoxybacteroides | 11 | anoxybacteroides_amylolyticum | train_t11 |
| GCF_004014855.1 | Apibacter raozihei strain HY041 | Apibacter | 11 | apibacter_raozihei | train_t11 |
| GCF_000008625.1 | Aquifex aeolicus VF5 | Aquifex | 11 | aquifex_aeolicus_vf5 | train_t11, partial_hexamer |
| GCF_008087625.1 | Aquisphaera giovannonii strain OJF2 | Aquisphaera | 11 | aquisphaera_giovannonii | train_t11 |
| GCF_900637725.1 | Arachnia propionica strain NCTC12967 | Arachnia | 11 | arachnia_propionica | train_t11 |
| GCF_029632765.1 | Arcanobacterium wilhelmae strain DSM 102162 | Arcanobacterium | 11 | arcanobacterium_wilhelmae | train_t11 |
| GCF_000092245.1 | Arcobacter nitrofigilis DSM 7299 | Arcobacter | 11 | arcobacter_nitrofigilis_dsm_7299 | train_t11 |
| GCF_001547995.1 | Asaia bogorensis NBRC 16594 | Asaia | 11 | asaia_bogorensis_nbrc_16594 | train_t11, partial_hexamer |
| GCF_000175215.2 | Asticcacaulis excentricus CB 48 | Asticcacaulis | 11 | asticcacaulis_excentricus_cb_48 | train_t11 |
| GCF_016027855.1 | Atlantibacter hermannii strain FDAARGOS_888 | Atlantibacter | 11 | atlantibacter_hermannii | train_t11 |
| GCF_026000115.1 | Aureispira anguillae strain EL160426 | Aureispira | 11 | aureispira_anguillae | train_t11 |
| GCF_001682385.1 | Azoarcus olearius strain DQS-4 | Azoarcus | 11 | azoarcus_olearius | train_t11, partial_hexamer |
| GCF_000010525.1 | Azorhizobium caulinodans ORS 571 | Azorhizobium | 11 | azorhizobium_caulinodans_ors_571 | train_t11 |
| GCF_000236665.1 | Azospira oryzae PS | Azospira | 11 | azospira_oryzae_ps | train_t11 |
| GCF_001305595.1 | Azospirillum thiophilum strain BV-S | Azospirillum | 11 | azospirillum_thiophilum | train_t11 |
| GCF_000093085.1 | [Bacillus] selenitireducens MLS10 | Bacillus | 11 | bacillus_selenitireducens_mls10 | train_t11 |
| GCF_014131755.1 | Bacteroides thetaiotaomicron strain DSM 2079 | Bacteroides | 11 | bacteroides_thetaiotaomicron | train_t11, partial_hexamer |
| GCF_000512915.1 | Barnesiella viscericola DSM 18177 strain C46 | Barnesiella | 11 | barnesiella_viscericola_dsm_18177 | train_t11 |
| GCF_000196435.1 | Bartonella tribocorum CIP 105476 | Bartonella | 11 | bartonella_tribocorum_cip_105476 | train_t11 |
| GCF_011455875.1 | Basfia succiniciproducens strain JF4016 | Basfia | 11 | basfia_succiniciproducens | train_t11 |
| GCF_000743945.1 | Basilea psittacipulmonis DSM 24701 | Basilea | 11 | basilea_psittacipulmonis_dsm_24701 | train_t11, partial_hexamer |
| GCF_022814725.1 | Bdellovibrio reynosensis strain LBG001 | Bdellovibrio | 11 | bdellovibrio_reynosensis | train_t11 |
| GCF_001305575.3 | Beggiatoa leptomitoformis strain D-402 | Beggiatoa | 11 | beggiatoa_leptomitoformis | train_t11 |
| GCF_000019845.1 | Beijerinckia indica subsp. indica ATCC 9039 | Beijerinckia | 11 | beijerinckia_indica_subsp_indica | train_t11 |
| GCF_000265405.1 | Belliella baltica DSM 15883 | Belliella | 11 | belliella_baltica_dsm_15883 | train_t11 |
| GCF_012295615.1 | Bermanella marisrubri strain RED65 | Bermanella | 11 | bermanella_marisrubri | train_t11, partial_hexamer |
| GCF_000265505.1 | Bernardetia litoralis DSM 6794 | Bernardetia | 11 | bernardetia_litoralis_dsm_6794 | train_t11 |
| GCF_000023105.1 | Beutenbergia cavernae DSM 12333 | Beutenbergia | 11 | beutenbergia_cavernae_dsm_12333 | train_t11 |
| GCF_001042595.1 | Bifidobacterium dentium JCM 1195 = DSM 20436 strain JCM 1195 | Bifidobacterium | 11 | bifidobacterium_dentium_jcm_1195 | train_t11 |
| GCF_017868935.1 | Billgrantia antri strain MCCC 1A13718 | Billgrantia | 11 | billgrantia_antri | train_t11, partial_hexamer |
| GCF_025147765.1 | Blautia obeum ATCC 29174 | Blautia | 11 | blautia_obeum_atcc_29174 | train_t11 |
| GCF_020735985.1 | Bordetella holmesii strain FDAARGOS_1539 | Bordetella | 11 | bordetella_holmesii | train_t11 |
| GCF_019668505.1 | Borrelia miyamotoi strain HT31 | Borrelia | 11 | borrelia_miyamotoi | train_t11 |
| GCF_000196215.1 | Borreliella bavariensis PBi chromosome linear | Borreliella | 11 | borreliella_bavariensis_pbi | train_t11, partial_hexamer |
| GCF_003355475.1 | Brachybacterium saurashtrense strain DSM 23186 | Brachybacterium | 11 | brachybacterium_saurashtrense | train_t11 |
| GCF_003258315.1 | Bradymonas sediminis strain FA350 | Bradymonas | 11 | bradymonas_sediminis | train_t11 |
| GCF_015291705.1 | Bradyrhizobium arachidis strain CCBAU 051107 | Bradyrhizobium | 11 | bradyrhizobium_arachidis | train_t11 |
| GCF_002291445.1 | Brenneria goodwinii strain FRB141 | Brenneria | 11 | brenneria_goodwinii | train_t11 |
| GCF_004117055.1 | Brevibacillus agri strain DSM 6348 | Brevibacillus | 11 | brevibacillus_agri | train_t11, partial_hexamer |
| GCF_016026595.1 | Brevibacterium casei strain FDAARGOS_936 | Brevibacterium | 11 | brevibacterium_casei | train_t11 |
| GCF_046058945.1 | Brochothrix campestris strain DSM 4712 | Brochothrix | 11 | brochothrix_campestris | train_t11 |
| GCF_000022745.1 | Brucella microti CCM 4915 | Brucella | 11 | brucella_microti_ccm_4915 | train_t11 |
| GCF_000226565.1 | Brumicola nitratireducens FR1064 | Brumicola | 11 | brumicola_nitratireducens_fr1064 | train_t11, partial_hexamer |
| GCF_000007365.1 | Buchnera aphidicola str. Sg (Schizaphis graminum) | Buchnera | 11 | buchnera_aphidicola_str_sg | train_t11 |
| GCF_037113525.1 | Butyrivibrio fibrisolvens strain D1 | Butyrivibrio | 11 | butyrivibrio_fibrisolvens | train_t11 |
| GCF_000402035.1 | Caballeronia insecticola | Caballeronia | 11 | caballeronia_insecticola | train_t11 |
| GCF_003860345.1 | Caenibius tardaugens NBRC 16725 | Caenibius | 11 | caenibius_tardaugens_nbrc_16725 | train_t11 |
| GCF_000007085.1 | Caldanaerobacter subterraneus subsp. tengcongensis MB4 | Caldanaerobacter | 11 | caldanaerobacter_subterraneus_subsp_tengcongensis | train_t11, partial_hexamer |

| accession | organism | genus | table | file_stem | sets |
|---|---|---|---|---|---|
| GCF_000166335.1 | Caldicellulosiruptor owensensis OL | Caldicellulosiruptor | 11 | caldicellulosiruptor_owensensis_ol | train_t11 |
| GCF_000281175.1 | Caldilinea aerophila DSM 14535 = NBRC 104270 | Caldilinea | 11 | caldilinea_aerophila_dsm_14535 | train_t11 |
| GCF_000284335.1 | Caldisericum exile AZM16c01 | Caldisericum | 11 | caldisericum_exile_azm16c01 | train_t11 |
| GCF_001886815.1 | Caldithrix abyssi DSM 13497 strain LF13 | Caldithrix | 11 | caldithrix_abyssi_dsm_13497 | train_t11, partial_hexamer |
| GCF_005843985.1 | Caminibacter mediatlanticus TB-2 | Caminibacter | 11 | caminibacter_mediatlanticus_tb_2 | train_t11 |
| GCF_000024165.1 | Candidatus Accumulibacter phosphatis | Accumulibacter | 11 | candidatus_accumulibacter_phosphatis | train_t11 |
| GCF_000023285.1 | Capnocytophaga ochracea DSM 7271 | Capnocytophaga | 11 | capnocytophaga_ochracea_dsm_7271 | train_t11 |
| GCF_013315815.1 | Caproicibacterium lactatifermentans strain LBM19010 | Caproicibacterium | 11 | caproicibacterium_lactatifermentans | train_t11 |
| GCF_003574315.2 | Capsulimonas corticalis strain AX-7 | Capsulimonas | 11 | capsulimonas_corticalis | train_t11, partial_hexamer |
| GCF_000012865.1 | Carboxydothermus hydrogenoformans Z-2901 | Carboxydothermus | 11 | carboxydothermus_hydrogenoformans_z_2901 | train_t11 |
| GCF_000493735.1 | Carnobacterium inhibens subsp. gilichinskyi | Carnobacterium | 11 | carnobacterium_inhibens_subsp_gilichinskyi | train_t11 |
| GCF_900635955.1 | Cedecea lapagei strain NCTC11466 | Cedecea | 11 | cedecea_lapagei | train_t11 |
| GCF_000819565.1 | Celeribacter indicus strain P73 | Celeribacter | 11 | celeribacter_indicus | train_t11, partial_hexamer |
| GCF_000092865.1 | Cellulomonas flavigena DSM 20109 | Cellulomonas | 11 | cellulomonas_flavigena_dsm_20109 | train_t11 |
| GCF_000186265.1 | Cellulophaga algicola DSM 14237 | Cellulophaga | 11 | cellulophaga_algicola_dsm_14237 | train_t11 |
| GCF_000178835.2 | Cellulosilyticum lentocellum DSM 5427 | Cellulosilyticum | 11 | cellulosilyticum_lentocellum_dsm_5427 | train_t11 |
| GCF_000019225.1 | Cellvibrio japonicus Ueda107 | Cellvibrio | 11 | cellvibrio_japonicus_ueda107 | train_t11 |
| GCF_003324715.1 | Cereibacter sphaeroides 2.4.1 | Cereibacter | 11 | cereibacter_sphaeroides_2_4 | train_t11, partial_hexamer |
| GCF_000520015.2 | Chania multitudinisentens RB-25 | Chania | 11 | chania_multitudinisentens_rb_25 | train_t11 |
| GCF_034424315.1 | Chitinophaga sancti strain HAMBI_1988 | Chitinophaga | 11 | chitinophaga_sancti | train_t11 |
| GCF_000226295.1 | Chloracidobacterium thermophilum B | Chloracidobacterium | 11 | chloracidobacterium_thermophilum_b | train_t11 |
| GCF_000006985.1 | Chlorobaculum tepidum TLS | Chlorobaculum | 11 | chlorobaculum_tepidum_tls | train_t11, partial_hexamer |
| GCF_000015125.1 | Chlorobium phaeobacteroides DSM 266 | Chlorobium | 11 | chlorobium_phaeobacteroides_dsm_266 | train_t11 |
| GCF_000021945.1 | Chloroflexus aggregans DSM 9485 | Chloroflexus | 11 | chloroflexus_aggregans_dsm_9485 | train_t11 |
| GCF_001189295.1 | Chondromyces crocatus strain Cm c5 | Chondromyces | 11 | chondromyces_crocatus | train_t11 |
| GCF_003628755.1 | Christensenella minuta strain DSM 22607 | Christensenella | 11 | christensenella_minuta | train_t11 |
| GCF_000060345.1 | Christiangramia forsetii KT0803 | Christiangramia | 11 | christiangramia_forsetii_kt0803 | train_t11, partial_hexamer |
| GCF_000007705.1 | Chromobacterium violaceum ATCC 12472 | Chromobacterium | 11 | chromobacterium_violaceum_atcc_12472 | train_t11 |
| GCF_000317125.1 | Chroococcidiopsis thermalis PCC 7203 | Chroococcidiopsis | 11 | chroococcidiopsis_thermalis_pcc_7203 | train_t11 |
| GCF_002285635.2 | Chryseobacterium piperi strain ATCC BAA-1782 | Chryseobacterium | 11 | chryseobacterium_piperi | train_t11 |
| GCF_003589925.1 | Chryseolinea soli strain KIS68-18 | Chryseolinea | 11 | chryseolinea_soli | train_t11, partial_hexamer |
| GCF_014126615.1 | Ciceribacter thiooxidans strain F43B | Ciceribacter | 11 | ciceribacter_thiooxidans | train_t11 |
| GCF_000020725.1 | Citrifermentans bemidjiense Bem | Citrifermentans | 11 | citrifermentans_bemidjiense_bem | train_t11 |
| GCF_004353845.1 | Citrobacter arsenatis strain LY-1 | Citrobacter | 11 | citrobacter_arsenatis | train_t11 |
| GCF_014775655.1 | Clavibacter zhangzhiyongii strain DM1 | Clavibacter | 11 | clavibacter_zhangzhiyongii | train_t11 |
| GCF_003860565.1 | Cloacibacterium normanense strain NRS-1 | Cloacibacterium | 11 | cloacibacterium_normanense | train_t11, partial_hexamer |
| GCF_002096055.1 | Cnuibacter physcomitrellae strain XA(T) | Cnuibacter | 11 | cnuibacter_physcomitrellae | train_t11 |
| GCF_012849095.1 | Cohnella herbarum strain MFER-1 | Cohnella | 11 | cohnella_herbarum | train_t11 |
| GCF_001584145.1 | Collimonas fungivorans strain Ter6 | Collimonas | 11 | collimonas_fungivorans | train_t11 |
| GCF_010509075.1 | Collinsella aerofaciens ATCC 25986 strain JCM 10188 | Collinsella | 11 | collinsella_aerofaciens_atcc_25986 | train_t11, partial_hexamer |
| GCF_006740045.1 | Comamonas terrigena NBRC 13299 | Comamonas | 11 | comamonas_terrigena_nbrc_13299 | train_t11 |
| GCF_022871025.1 | Conchiformibius kuhniae strain 17694 | Conchiformibius | 11 | conchiformibius_kuhniae | train_t11 |
| GCF_000025265.1 | Conexibacter woesei DSM 14684 | Conexibacter | 11 | conexibacter_woesei_dsm_14684 | train_t11 |
| GCF_015097275.1 | Coprobacter secundus subsp. similis strain 2CBH44 | Coprobacter | 11 | coprobacter_secundus_subsp_similis | train_t11 |
| GCF_025149915.1 | Coprococcus eutactus strain ATCC 27759 | Coprococcus | 11 | coprococcus_eutactus | train_t11, partial_hexamer |
| GCF_000025905.1 | Coraliomargarita akajimensis DSM 45221 | Coraliomargarita | 11 | coraliomargarita_akajimensis_dsm_45221 | train_t11 |
| GCF_000195315.1 | Coriobacterium glomerans PW2 | Coriobacterium | 11 | coriobacterium_glomerans_pw2 | train_t11 |
| GCF_030408415.1 | Corynebacterium appendicis CIP 107643 | Corynebacterium | 11 | corynebacterium_appendicis_cip_107643 | train_t11 |
| GCF_000196315.1 | Croceibacter atlanticus HTCC2559 | Croceibacter | 11 | croceibacter_atlanticus_htcc2559 | train_t11, partial_hexamer |
| GCF_001008165.2 | Croceibacterium atlanticum strain 26DY36 | Croceibacterium | 11 | croceibacterium_atlanticum | train_t11 |
| GCF_001028705.1 | Croceicoccus naphthovorans strain PQ-2 | Croceicoccus | 11 | croceicoccus_naphthovorans | train_t11 |
| GCF_050563455.1 | Crocosphaera watsonii WH 8501 | Crocosphaera | 11 | crocosphaera_watsonii_wh_8501 | train_t11 |
| GCF_000023845.1 | Cryptobacterium curtum DSM 15641 | Cryptobacterium | 11 | cryptobacterium_curtum_dsm_15641 | train_t11 |

| accession | organism | genus | table | file_stem | sets |
|---|---|---|---|---|---|
| GCF_002849715.1 | Crystallibacter crystallopoietes strain DSM 20117 | Crystallibacter | 11 | crystallibacter_crystallopoietes | train_t11, partial_hexamer |
| GCF_006739385.1 | Cutibacterium acnes subsp. acnes strain NBRC 107605 | Cutibacterium | 11 | cutibacterium_acnes_subsp_acnes | train_t11 |
| GCF_000317675.1 | Cyanobacterium aponinum PCC 10605 | Cyanobacterium | 11 | cyanobacterium_aponinum_pcc_10605 | train_t11 |
| GCF_000316515.1 | Cyanobium gracile PCC 6307 | Cyanobium | 11 | cyanobium_gracile_pcc_6307 | train_t11 |
| GCF_000222485.1 | Cyclobacterium marinum DSM 745 | Cyclobacterium | 11 | cyclobacterium_marinum_dsm_745 | train_t11, partial_hexamer |
| GCF_003367075.2 | Cylindrospermopsis raciborskii Cr2010 | Cylindrospermopsis | 11 | cylindrospermopsis_raciborskii_cr2010 | train_t11 |
| GCF_006704205.1 | Cytobacillus solani strain 5L6 | Cytobacillus | 11 | cytobacillus_solani | train_t11 |
| GCF_000317615.1 | Dactylococcopsis salina PCC 8305 | Dactylococcopsis | 11 | dactylococcopsis_salina_pcc_8305 | train_t11 |
| GCF_025137375.1 | Dactylosporangium fulvum strain NRRL B-16292 | Dactylosporangium | 11 | dactylosporangium_fulvum | train_t11 |
| GCF_000512895.1 | Dehalobacter restrictus DSM 9455 strain PER-K23 | Dehalobacter | 11 | dehalobacter_restrictus_dsm_9455 | train_t11, partial_hexamer |
| GCF_000011905.1 | Dehalococcoides mccartyi 195 | Dehalococcoides | 11 | dehalococcoides_mccartyi_195 | train_t11 |
| GCF_040267515.1 | Delftia lacustris strain DSM 21246 | Delftia | 11 | delftia_lacustris | train_t11 |
| GCF_001643775.1 | Denitrobacterium detoxificans strain NPOH1 | Denitrobacterium | 11 | denitrobacterium_detoxificans | train_t11 |
| GCF_000025725.1 | Denitrovibrio acetiphilus DSM 12809 | Denitrovibrio | 11 | denitrovibrio_acetiphilus_dsm_12809 | train_t11, partial_hexamer |
| GCF_900187045.1 | Dermatophilus congolensis strain NCTC13039 | Dermatophilus | 11 | dermatophilus_congolensis | train_t11 |
| GCF_000143965.1 | Desulfarculus baarsii DSM 2075 | Desulfarculus | 11 | desulfarculus_baarsii_dsm_2075 | train_t11 |
| GCF_000243155.2 | Desulfitobacterium dehalogenans ATCC 51507 | Desulfitobacterium | 11 | desulfitobacterium_dehalogenans_atcc_51507 | train_t11 |
| GCF_000195295.1 | Desulfobacca acetoxidans DSM 11109 | Desulfobacca | 11 | desulfobacca_acetoxidans_dsm_11109 | train_t11 |
| GCF_000307105.1 | Desulfobacula toluolica Tol2 | Desulfobacula | 11 | desulfobacula_toluolica_tol2 | train_t11, partial_hexamer |
| GCF_000186885.1 | Desulfobulbus propionicus DSM 2032 | Desulfobulbus | 11 | desulfobulbus_propionicus_dsm_2032 | train_t11 |
| GCF_000341395.1 | Desulfocapsa sulfexigens DSM 10523 | Desulfocapsa | 11 | desulfocapsa_sulfexigens_dsm_10523 | train_t11 |
| GCF_001854245.1 | Desulfococcus multivorans strain DSM 2059 | Desulfococcus | 11 | desulfococcus_multivorans | train_t11 |
| GCF_000024205.1 | Desulfofarcimen acetoxidans DSM 771 | Desulfofarcimen | 11 | desulfofarcimen_acetoxidans_dsm_771 | train_t11, partial_hexamer |
| GCF_000214705.1 | Desulfofundulus kuznetsovii DSM 6115 | Desulfofundulus | 11 | desulfofundulus_kuznetsovii_dsm_6115 | train_t11 |
| GCF_000024325.1 | Desulfohalobium retbaense DSM 5692 | Desulfohalobium | 11 | desulfohalobium_retbaense_dsm_5692 | train_t11 |
| GCF_013376475.1 | Desulfolutivibrio sulfoxidireducens strain DSM 107105 | Desulfolutivibrio | 11 | desulfolutivibrio_sulfoxidireducens | train_t11 |
| GCF_001553625.1 | Desulfomicrobium orale DSM 12838 | Desulfomicrobium | 11 | desulfomicrobium_orale_dsm_12838 | train_t11, partial_hexamer |
| GCF_000266945.1 | Desulfomonile tiedjei DSM 6799 | Desulfomonile | 11 | desulfomonile_tiedjei_dsm_6799 | train_t11 |
| GCF_000215085.1 | Desulforamulus ruminis DSM 2154 | Desulforamulus | 11 | desulforamulus_ruminis_dsm_2154 | train_t11 |
| GCF_000020365.1 | Desulforapulum autotrophicum HRM2 | Desulforapulum | 11 | desulforapulum_autotrophicum_hrm2 | train_t11 |
| GCF_000233715.2 | Desulfoscipio gibsoniae DSM 7213 | Desulfoscipio | 11 | desulfoscipio_gibsoniae_dsm_7213 | train_t11 |
| GCF_000255115.2 | Desulfosporosinus acidiphilus SJ4 | Desulfosporosinus | 11 | desulfosporosinus_acidiphilus_sj4 | train_t11, partial_hexamer |
| GCF_000018405.1 | Desulfosudis oleivorans Hxd3 | Desulfosudis | 11 | desulfosudis_oleivorans_hxd3 | train_t11 |
| GCF_000025945.1 | Desulfotalea psychrophila LSv54 | Desulfotalea | 11 | desulfotalea_psychrophila_lsv54 | train_t11 |
| GCF_000214435.1 | Desulfotomaculum nigrificans CO-1-SRB | Desulfotomaculum | 11 | desulfotomaculum_nigrificans_co_1 | train_t11 |
| GCF_000177635.2 | Desulfurispirillum indicum S5 | Desulfurispirillum | 11 | desulfurispirillum_indicum_s5 | train_t11, partial_hexamer |
| GCF_000191045.1 | Desulfurobacterium thermolithotrophum DSM 11699 | Desulfurobacterium | 11 | desulfurobacterium_thermolithotrophum_dsm_11699 | train_t11 |
| GCF_002214645.1 | Diaphorobacter nitroreducens strain SL-205 | Diaphorobacter | 11 | diaphorobacter_nitroreducens | train_t11 |
| GCF_007858975.2 | Dickeya poaceiphila strain NCPPB 569 | Dickeya | 11 | dickeya_poaceiphila | train_t11 |
| GCF_000021645.1 | Dictyoglomus turgidum DSM 6724 | Dictyoglomus | 11 | dictyoglomus_turgidum_dsm_6724 | train_t11 |
| GCF_003096075.1 | Dietzia lutea strain YIM 80766 | Dietzia | 11 | dietzia_lutea | train_t11, partial_hexamer |
| GCF_001632775.1 | Dokdonella koreensis DS-123 | Dokdonella | 11 | dokdonella_koreensis_ds_123 | train_t11 |
| GCF_000023125.1 | Dyadobacter fermentans DSM 18053 | Dyadobacter | 11 | dyadobacter_fermentans_dsm_18053 | train_t11 |
| GCF_049532885.1 | Dyella marensis strain CS5-B2 | Dyella | 11 | dyella_marensis | train_t11 |
| GCF_000264765.2 | Edwardsiella anguillarum ET080813 strain 80813 | Edwardsiella | 11 | edwardsiella_anguillarum_et080813 | train_t11, partial_hexamer |
| GCF_048077055.1 | Egbenema bharatensis FJBBOT/2019 | Egbenema | 11 | egbenema_bharatensis_fjbbot_2019 | train_t11 |
| GCF_900187105.1 | Eikenella corrodens strain NCTC10596 | Eikenella | 11 | eikenella_corrodens | train_t11 |
| GCF_002023665.2 | Elizabethkingia anophelis R26 | Elizabethkingia | 11 | elizabethkingia_anophelis_r26 | train_t11 |
| GCF_000020145.1 | Elusimicrobium minutum Pei191 | Elusimicrobium | 11 | elusimicrobium_minutum_pei191 | train_t11 |
| GCF_000263195.1 | Emticicia oligotrophica DSM 17448 | Emticicia | 11 | emticicia_oligotrophica_dsm_17448 | train_t11, partial_hexamer |
| GCF_900324475.1 | Enterobacter bugandensis isolate EB-247 | Enterobacter | 11 | enterobacter_bugandensis | train_t11 |
| GCF_000164865.1 | [Enterobacter] lignolyticus SCF1 | Enterobacter | 11 | enterobacter_lignolyticus_scf1 | train_t11 |
| GCF_900474605.1 | Enterococcus cecorum strain NCTC12421 | Enterococcus | 11 | enterococcus_cecorum | train_t11 |
| GCF_000026185.1 | Erwinia tasmaniensis Et1/99 | Erwinia | 11 | erwinia_tasmaniensis_et1_99 | train_t11, partial_hexamer |
| GCF_001719165.1 | Erythrobacter litoralis strain DSM 8509 | Erythrobacter | 11 | erythrobacter_litoralis | train_t11 |
| GCF_025148445.1 | Eshraghiella crossota strain DSM 2876 | Eshraghiella | 11 | eshraghiella_crossota | train_t11 |

| accession | organism | genus | table | file_stem | sets |
|---|---|---|---|---|---|
| GCF_000178115.2 | Ethanoligenens harbinense YUAN-3 | Ethanoligenens | 11 | ethanoligenens_harbinense_yuan_3 | train_t11 |
| GCF_000807675.2 | Eubacterium limosum strain ATCC 8486 | Eubacterium | 11 | eubacterium_limosum | train_t11 |
| GCF_000019905.1 | Exiguobacterium artemiae 255-15 | Exiguobacterium | 11 | exiguobacterium_artemiae_255_15 | train_t11, partial_hexamer |
| GCF_036632915.2 | Faecalibacterium taiwanense strain HLW78 | Faecalibacterium | 11 | faecalibacterium_taiwanense | train_t11 |
| GCF_018324385.1 | Ferrigenium kumadai strain An22 | Ferrigenium | 11 | ferrigenium_kumadai | train_t11 |
| GCF_000148645.1 | Ferrimonas balearica DSM 9799 | Ferrimonas | 11 | ferrimonas_balearica_dsm_9799 | train_t11 |
| GCF_030520105.1 | Fervidibacter sacchari strain PD1 | Fervidibacter | 11 | fervidibacter_sacchari | train_t11, partial_hexamer |
| GCF_000017545.1 | Fervidobacterium nodosum Rt17-B1 | Fervidobacterium | 11 | fervidobacterium_nodosum_rt17_b1 | train_t11 |
| GCF_000146505.1 | Fibrobacter succinogenes subsp. succinogenes S85 | Fibrobacter | 11 | fibrobacter_succinogenes_subsp_succinogenes | train_t11 |
| GCF_000163895.2 | Filifactor alocis ATCC 35896 | Filifactor | 11 | filifactor_alocis_atcc_35896 | train_t11 |
| GCF_011068285.1 | Flagellimonas oceani strain 501str8 | Flagellimonas | 11 | flagellimonas_oceani | train_t11 |
| GCF_018736065.1 | Flammeovirga kamogawensis strain YS10 | Flammeovirga | 11 | flammeovirga_kamogawensis | train_t11, partial_hexamer |
| GCF_003344925.1 | Flavobacterium arcticum strain SM1502 | Flavobacterium | 11 | flavobacterium_arcticum | train_t11 |
| GCF_000218625.1 | Flexistipes sinusarabici DSM 4947 | Flexistipes | 11 | flexistipes_sinusarabici_dsm_4947 | train_t11 |
| GCF_000194605.1 | Fluviicola taffensis DSM 16823 | Fluviicola | 11 | fluviicola_taffensis_dsm_16823 | train_t11 |
| GCF_000058485.1 | Frankia alni ACN14a | Frankia | 11 | frankia_alni_acn14a | train_t11, partial_hexamer |
| GCF_011455495.1 | Frederiksenia canicola strain HPA 21 | Frederiksenia | 11 | frederiksenia_canicola | train_t11 |
| GCF_964642095.1 | Fretibacterium fastidiosum strain SGP1 isolate Ff3 genome sequence chromosome Ff3 | Fretibacterium | 11 | fretibacterium_fastidiosum | train_t11 |
| GCF_013128195.2 | Frigoriglobus tundricola strain PL17 | Frigoriglobus | 11 | frigoriglobus_tundricola | train_t11 |
| GCF_000807275.1 | Frischella perrara strain PEB0191 | Frischella | 11 | frischella_perrara | train_t11 |
| GCF_001457555.1 | Fusobacterium polymorphum strain NCTC10562 | Fusobacterium | 11 | fusobacterium_polymorphum | train_t11, partial_hexamer |
| GCF_000145255.1 | Gallionella capsiferriformans ES-2 | Gallionella | 11 | gallionella_capsiferriformans_es_2 | train_t11 |
| GCF_049347105.1 | Gaoshiqia hydrogeniformans strain Z1-71 | Gaoshiqia | 11 | gaoshiqia_hydrogeniformans | train_t11 |
| GCF_900476045.1 | Gemella morbillorum strain NCTC11323 | Gemella | 11 | gemella_morbillorum | train_t11 |
| GCF_003149495.1 | Gemmata obscuriglobus strain DSM 5831 | Gemmata | 11 | gemmata_obscuriglobus | train_t11, partial_hexamer |
| GCF_000010305.1 | Gemmatimonas aurantiaca T-27 | Gemmatimonas | 11 | gemmatimonas_aurantiaca_t_27 | train_t11 |
| GCF_000522985.1 | Gemmatirosa kalamazoonensis strain KBS708 | Gemmatirosa | 11 | gemmatirosa_kalamazoonensis | train_t11 |
| GCF_001618685.1 | Geobacillus subterraneus strain KCTC3922(T) | Geobacillus | 11 | geobacillus_subterraneus | train_t11 |
| GCF_000007985.2 | Geobacter sulfurreducens PCA | Geobacter | 11 | geobacter_sulfurreducens_pca | train_t11 |
| GCF_000025345.1 | Geodermatophilus obscurus DSM 43160 | Geodermatophilus | 11 | geodermatophilus_obscurus_dsm_43160 | train_t11, partial_hexamer |
| GCF_019063885.1 | Geomonas diazotrophica strain RF4 | Geomonas | 11 | geomonas_diazotrophica | train_t11 |
| GCF_000016745.1 | Geotalea uraniireducens Rf4 | Geotalea | 11 | geotalea_uraniireducens_rf4 | train_t11 |
| GCF_000599985.1 | Gilliamella apicola strain wkB1 | Gilliamella | 11 | gilliamella_apicola | train_t11 |
| GCF_009720525.1 | Gimesia benthica strain E7 | Gimesia | 11 | gimesia_benthica | train_t11, partial_hexamer |
| GCF_000011385.1 | Gloeobacter violaceus PCC 7421 | Gloeobacter | 11 | gloeobacter_violaceus_pcc_7421 | train_t11 |
| GCF_032163395.1 | Gloeocapsopsis dulcis strain AAB1 | Gloeocapsopsis | 11 | gloeocapsopsis_dulcis | train_t11 |
| GCF_000021325.1 | Gluconacetobacter diazotrophicus PA1 5 | Gluconacetobacter | 11 | gluconacetobacter_diazotrophicus_pa1_5 | train_t11 |
| GCF_000197735.1 | Glutamicibacter arilaitensis Re117 | Glutamicibacter | 11 | glutamicibacter_arilaitensis_re117 | train_t11 |
| GCF_014041935.1 | Gordonia jinghuaiqii strain zg-686 | Gordonia | 11 | gordonia_jinghuaiqii | train_t11, partial_hexamer |
| GCF_000299355.1 | Gottschalkia acidurici 9a | Gottschalkia | 11 | gottschalkia_acidurici_9a | train_t11 |
| GCF_019931005.1 | Granulicatella adiacens strain FDAARGOS_1477 | Granulicatella | 11 | granulicatella_adiacens | train_t11 |
| GCF_000178975.2 | Granulicella tundricola MP5ACTX9 | Granulicella | 11 | granulicella_tundricola_mp5actx9 | train_t11 |
| GCF_002215215.1 | Granulosicoccus antarcticus IMCC3135 | Granulosicoccus | 11 | granulosicoccus_antarcticus_imcc3135 | train_t11, partial_hexamer |
| GCF_000012985.1 | Hahella chejuensis KCTC 2396 | Hahella | 11 | hahella_chejuensis_kctc_2396 | train_t11 |
| GCF_000165465.1 | Halanaerobium praevalens DSM 2228 | Halanaerobium | 11 | halanaerobium_praevalens_dsm_2228 | train_t11 |
| GCF_006459125.1 | Halarcobacter anaerophilus strain DSM 24636 | Halarcobacter | 11 | halarcobacter_anaerophilus | train_t11 |
| GCF_000024805.1 | Haliangium ochraceum DSM 14365 | Haliangium | 11 | haliangium_ochraceum_dsm_14365 | train_t11 |
| GCF_000212735.1 | Haliscomenobacter hydrossis DSM 1100 | Haliscomenobacter | 11 | haliscomenobacter_hydrossis_dsm_1100 | train_t11, partial_hexamer |
| GCF_000210915.2 | Halobacteriovorax marinus SJ | Halobacteriovorax | 11 | halobacteriovorax_marinus_sj | train_t11 |
| GCF_000328625.1 | Halobacteroides halobius DSM 5150 | Halobacteroides | 11 | halobacteroides_halobius_dsm_5150 | train_t11 |
| GCF_050571805.1 | Halodesulfovibrio aestuarii strain DSM 17919 | Halodesulfovibrio | 11 | halodesulfovibrio_aestuarii | train_t11 |
| GCF_025917315.1 | Halomonas qaidamensis strain XH36 | Halomonas | 11 | halomonas_qaidamensis | train_t11, partial_hexamer |
| GCF_002356555.2 | Halorhodospira halochloris strain DSM 1059 | Halorhodospira | 11 | halorhodospira_halochloris | train_t11 |
| GCF_000024765.1 | Halothiobacillus neapolitanus c2 | Halothiobacillus | 11 | halothiobacillus_neapolitanus_c2 | train_t11 |
| GCF_901482605.1 | Hathewaya histolytica strain NCTC503 | Hathewaya | 11 | hathewaya_histolytica | train_t11 |
| GCF_001267925.1 | Herbaspirillum hiltneri N3 | Herbaspirillum | 11 | herbaspirillum_hiltneri_n3 | train_t11 |
| GCF_013113715.1 | Herbiconiux salviae strain SALV-R1 | Herbiconiux | 11 | herbiconiux_salviae | train_t11, partial_hexamer |

| accession | organism | genus | table | file_stem | sets |
| --- | --- | --- | --- | --- | --- |
| GCF_000832905.1 | Heyndrickxia coagulans DSM 1 = ATCC 7050 | Heyndrickxia | 11 | heyndrickxia_coagulans_dsm_1 | train_t11 |
| GCF_000194135.1 | Hippea maritima DSM 10411 | Hippea | 11 | hippea_maritima_dsm_10411 | train_t11 |
| GCF_000023785.1 | Hirschia baltica ATCC 49814 | Hirschia | 11 | hirschia_baltica_atcc_49814 | train_t11 |
| GCF_025151385.1 | Hoylesella buccalis ATCC 35310 | Hoylesella | 11 | hoylesella_buccalis_atcc_35310 | train_t11, partial_hexamer |
| GCF_000214175.1 | Hoyosella subflava DQS3-9A1 | Hoyosella | 11 | hoyosella_subflava_dqs3_9a1 | train_t11 |
| GCF_025149285.1 | Hungatella hathewayi strain DSM 13479 | Hungatella | 11 | hungatella_hathewayi | train_t11 |
| GCF_013340845.1 | Hydrogenovibrio marinus strain MH-110 | Hydrogenovibrio | 11 | hydrogenovibrio_marinus | train_t11 |
| GCF_000503895.1 | Hyphomicrobium nitrativorans NL23 | Hyphomicrobium | 11 | hyphomicrobium_nitrativorans_nl23 | train_t11, partial_hexamer |
| GCF_028532485.1 | Iamia majanohamensis strain DSM 19957 | Iamia | 11 | iamia_majanohamensis | train_t11 |
| GCF_000008465.1 | Idiomarina loihiensis L2TR | Idiomarina | 11 | idiomarina_loihiensis_l2tr | train_t11 |
| GCF_038500265.1 | Ignatzschineria larvae DSM 13226 | Ignatzschineria | 11 | ignatzschineria_larvae_dsm_13226 | train_t11 |
| GCF_000258405.1 | Ignavibacterium album JCM 16511 | Ignavibacterium | 11 | ignavibacterium_album_jcm_16511 | train_t11 |
| GCF_000348785.1 | Ilumatobacter coccineus YM16-304 | Ilumatobacter | 11 | ilumatobacter_coccineus_ym16_304 | train_t11, partial_hexamer |
| GCF_000165505.1 | Ilyobacter polytropus DSM 2926 | Ilyobacter | 11 | ilyobacter_polytropus_dsm_2926 | train_t11 |
| GCF_028743515.2 | Imtechella halotolerans strain JCM 17677 | Imtechella | 11 | imtechella_halotolerans | train_t11 |
| GCF_005952805.1 | Inhella inkyongensis strain IMCC1713 | Inhella | 11 | inhella_inkyongensis | train_t11 |
| GCF_025148965.1 | Intestinibacter bartlettii strain DSM 16795 | Intestinibacter | 11 | intestinibacter_bartlettii | train_t11, partial_hexamer |
| GCF_004154955.1 | Intestinimonas butyriciproducens strain SRB-521-5-I | Intestinimonas | 11 | intestinimonas_butyriciproducens | train_t11 |
| GCF_000184685.1 | Intrasporangium calvum DSM 43043 | Intrasporangium | 11 | intrasporangium_calvum_dsm_43043 | train_t11 |
| GCF_000186345.1 | Isosphaera pallida ATCC 43644 | Isosphaera | 11 | isosphaera_pallida_atcc_43644 | train_t11 |
| GCF_000723165.1 | Janthinobacterium agaricidamnosum NBRC 102515 = DSM 9628 | Janthinobacterium | 11 | janthinobacterium_agaricidamnosum_nbrc_102515 | train_t11 |
| GCF_005671395.1 | Jejuibacter calystegiae strain KSNA2 | Jejuibacter | 11 | jejuibacter_calystegiae | train_t11, partial_hexamer |
| GCF_002005405.1 | Jeotgalibaca dankookensis strain EX-07 | Jeotgalibaca | 11 | jeotgalibaca_dankookensis | train_t11 |
| GCF_900475835.1 | Jonesia denitrificans strain NCTC10816 | Jonesia | 11 | jonesia_denitrificans | train_t11 |
| GCF_002838765.1 | Kangiella profundi strain FT102 | Kangiella | 11 | kangiella_profundi | train_t11 |
| GCF_016767175.1 | Keratinibaculum paraultunense strain KD-1 | Keratinibaculum | 11 | keratinibaculum_paraultunense | train_t11, partial_hexamer |
| GCF_002863865.1 | Ketobacter alkanivorans strain GI5 | Ketobacter | 11 | ketobacter_alkanivorans | train_t11 |
| GCF_001302585.1 | Kibdelosporangium phytohabitans strain KLBMP1111 | Kibdelosporangium | 11 | kibdelosporangium_phytohabitans | train_t11 |
| GCF_000017305.1 | Kineococcus radiotolerans SRS30216 = ATCC BAA-149 | Kineococcus | 11 | kineococcus_radiotolerans_srs30216_atcc | train_t11 |
| GCF_016127355.1 | Kingella denitrificans strain FDAARGOS_1060 | Kingella | 11 | kingella_denitrificans | train_t11 |
| GCF_000269985.1 | Kitasatospora setae KM-6054 | Kitasatospora | 11 | kitasatospora_setae_km_6054 | train_t11, partial_hexamer |
| GCF_006711645.1 | Klebsiella electrica strain DSM 102253 | Klebsiella | 11 | klebsiella_electrica | train_t11 |
| GCF_001482365.1 | Kocuria flava strain HO-9041 | Kocuria | 11 | kocuria_flava | train_t11 |
| GCF_007748055.1 | Kolteria novifilia strain Pan216 | Kolteria | 11 | kolteria_novifilia | train_t11 |
| GCF_000182745.2 | Komagataeibacter medellinensis NBRC 3288 | Komagataeibacter | 11 | komagataeibacter_medellinensis_nbrc_3288 | train_t11, partial_hexamer |
| GCF_001658025.2 | Kosakonia oryzae strain Ola 51 | Kosakonia | 11 | kosakonia_oryzae | train_t11 |
| GCF_000023325.1 | Kosmotoga olearia TBF 19.5.1 | Kosmotoga | 11 | kosmotoga_olearia_tbf_19 | train_t11 |
| GCF_000024345.1 | Kribbella flavida DSM 17836 | Kribbella | 11 | kribbella_flavida_dsm_17836 | train_t11 |
| GCF_004208415.1 | Ktedonosporobacter rubrisoli strain SCAWS-G2 | Ktedonosporobacter | 11 | ktedonosporobacter_rubrisoli | train_t11 |
| GCF_002157205.1 | Kushneria marisflavi strain SW32 | Kushneria | 11 | kushneria_marisflavi | train_t11, partial_hexamer |
| GCF_002804065.1 | Kyrpidia spormannii strain EA-1 | Kyrpidia | 11 | kyrpidia_spormannii | train_t11 |
| GCF_001263205.1 | Labilithrix luteola strain DSM 27648 | Labilithrix | 11 | labilithrix_luteola | train_t11 |
| GCF_003589745.1 | Lachnoanaerobaculum umeaense strain DSM 23576 = CCUG 58757 | Lachnoanaerobaculum | 11 | lachnoanaerobaculum_umeaense | train_t11 |
| GCF_000018685.1 | Lachnoclostridium phytofermentans ISDg | Lachnoclostridium | 11 | lachnoclostridium_phytofermentans_isdg | train_t11, partial_hexamer |
| GCF_900636965.1 | Lacticaseibacillus rhamnosus strain NCTC13764 | Lacticaseibacillus | 11 | lacticaseibacillus_rhamnosus | train_t11 |
| GCF_003641185.1 | Lactiplantibacillus pentosus strain DSM 20314 | Lactiplantibacillus | 11 | lactiplantibacillus_pentosus | train_t11 |
| GCF_034298135.1 | Lactobacillus acidophilus strain ATCC 4356 | Lactobacillus | 11 | lactobacillus_acidophilus | train_t11 |
| GCF_016026695.1 | Lactococcus garvieae strain FDAARGOS_929 | Lactococcus | 11 | lactococcus_garvieae | train_t11 |
| GCF_004101845.1 | Latilactobacillus curvatus JCM 1096 = DSM 20019 | Latilactobacillus | 11 | latilactobacillus_curvatus_jcm_1096 | train_t11, partial_hexamer |
| GCF_900637555.1 | Lautropia mirabilis strain NCTC12852 | Lautropia | 11 | lautropia_mirabilis | train_t11 |
| GCF_000214355.1 | Leadbettera azotonutricia ZAS-9 | Leadbettera | 11 | leadbettera_azotonutricia_zas_9 | train_t11 |
| GCF_000166395.1 | Leadbetterella byssophila DSM 17132 | Leadbetterella | 11 | leadbetterella_byssophila_dsm_17132 | train_t11 |
| GCF_017348915.1 | Leclercia pneumoniae strain 49125 | Leclercia | 11 | leclercia_pneumoniae | train_t11, partial_hexamer |
| GCF_900478165.1 | Lederbergia lenta strain NCTC4824 | Lederbergia | 11 | lederbergia_lenta | train_t11 |
| GCF_000470775.1 | Leifsonia xyli subsp. cynodontis DSM 46306 | Leifsonia | 11 | leifsonia_xyli_subsp_cynodontis | train_t11 |
| GCF_019047465.1 | Lelliottia amnigena strain FDAARGOS 1444 | Lelliottia | 11 | lelliottia_amnigena | train_t11 |

| accession | organism | genus | table | file_stem | sets |
|---|---|---|---|---|---|
| GCF_000785105.2 | Lentilactobacillus curieae strain CCTCC M 2011381 | Lentilactobacillus | 11 | lentilactobacillus_curieae | train_t11 |
| GCF_051094245.1 | Lentzea sp. E54 | Lentzea | 11 | lentzea_xerophila | train_t11, partial_hexamer |
| GCF_000017685.1 | Leptospira biflexa serovar Patoc strain 'Patoc 1 (Paris)' | Leptospira | 11 | leptospira_biflexa_serovar_patoc | train_t11 |
| GCF_000023905.1 | Leptotrichia buccalis C-1013-b | Leptotrichia | 11 | leptotrichia_buccalis_c_1013 | train_t11 |
| GCF_000014445.1 | Leuconostoc mesenteroides subsp. mesenteroides ATCC 8293 | Leuconostoc | 11 | leuconostoc_mesenteroides_subsp_mesenteroides | train_t11 |
| GCF_963243745.1 | Levilactobacillus zymae strain LMG 22198 | Levilactobacillus | 11 | levilactobacillus_zymae | train_t11, partial_hexamer |
| GCF_008254045.1 | Limnoglobus roseus strain PX52 | Limnoglobus | 11 | limnoglobus_roseus | train_t11 |
| GCF_002706425.1 | Loigolactobacillus coryniformis subsp. coryniformis KCTC 3167 = DSM 20001 | Loigolactobacillus | 11 | loigolactobacillus_coryniformis_subsp_coryniformis | train_t11 |
| GCF_001887595.1 | Luteibacter rhizovicinus DSM 16549 strain LJ96 | Luteibacter | 11 | luteibacter_rhizovicinus_dsm_16549 | train_t11 |
| GCF_028877475.1 | Lysinibacillus irui strain IRB4-01 | Lysinibacillus | 11 | lysinibacillus_irui | train_t11 |
| GCF_014779555.2 | Lysobacter capsici strain VKM B-2533 | Lysobacter | 11 | lysobacter_capsici | train_t11, partial_hexamer |
| GCF_002119805.1 | Macrococcoides canis strain KM 45013 | Macrococcoides | 11 | macrococcoides_canis | train_t11 |
| GCF_000513295.1 | Magnetospirillum gryphiswaldense MSR-1 v2 | Magnetospirillum | 11 | magnetospirillum_gryphiswaldense_msr_1 | train_t11 |
| GCF_000213255.1 | Mahella australiensis 50-1 BON | Mahella | 11 | mahella_australiensis_50_1 | train_t11 |
| GCF_007747795.1 | Maioricimonas rarisocia strain Mal4 | Maioricimonas | 11 | maioricimonas_rarisocia | train_t11, partial_hexamer |
| GCF_016725245.1 | Mammaliicoccus vitulinus strain FDAARGOS_1153 | Mammaliicoccus | 11 | mammaliicoccus_vitulinus | train_t11 |
| GCF_000007745.1 | [Mannheimia] succiniciproducens MBEL55E | Mannheimia | 11 | mannheimia_succiniciproducens_mbel55e | train_t11 |
| GCF_013377235.1 | Mannheimia varigena strain 177 | Mannheimia | 11 | mannheimia_varigena | train_t11 |
| GCF_009762775.1 | Maribellus comscasis strain WC007 | Maribellus | 11 | maribellus_comscasis | train_t11 |
| GCF_000023445.1 | Maridesulfovibrio salexigens DSM 2638 | Maridesulfovibrio | 11 | maridesulfovibrio_salexigens_dsm_2638 | train_t11, partial_hexamer |
| GCF_017161425.1 | Marinicauda algicola strain RMAR8-3 | Marinicauda | 11 | marinicauda_algicola | train_t11 |
| GCF_000195335.1 | Marinithermus hydrothermalis DSM 14884 | Marinithermus | 11 | marinithermus_hydrothermalis_dsm_14884 | train_t11 |
| GCF_000255135.1 | Marinitoga piezophila KA3 | Marinitoga | 11 | marinitoga_piezophila_ka3 | train_t11 |
| GCF_000192865.1 | Marinomonas mediterranea MMB-1 | Marinomonas | 11 | marinomonas_mediterranea_mmb_1 | train_t11, partial_hexamer |
| GCF_003143515.1 | Massilia oculi strain CCUG 43427 | Massilia | 11 | massilia_oculi | train_t11 |
| GCF_009831375.1 | Mediterraneibacter gnavus ATCC 29149 | Mediterraneibacter | 11 | mediterraneibacter_gnavus_atcc_29149 | train_t11 |
| GCF_900187035.1 | Megamonas hypermegale strain NCTC10570 | Megamonas | 11 | megamonas_hypermegale | train_t11 |
| GCF_003010495.1 | Megasphaera elsdenii DSM 20460 strain ATCC 25940 | Megasphaera | 11 | megasphaera_elsdenii_dsm_20460 | train_t11 |
| GCF_000024425.1 | Meiothermus ruber DSM 1279 | Meiothermus | 11 | meiothermus_ruber_dsm_1279 | train_t11, partial_hexamer |
| GCF_000279145.1 | Melioribacter roseus P3M-2 | Melioribacter | 11 | melioribacter_roseus_p3m_2 | train_t11 |
| GCF_002305855.1 | Melittangium boletus DSM 14713 | Melittangium | 11 | melittangium_boletus_dsm_14713 | train_t11 |
| GCF_000147715.2 | Mesotoga prima MesG1.Ag.4.2 | Mesotoga | 11 | mesotoga_prima_mesg1_ag | train_t11 |
| GCF_009720625.1 | Metabacillus sediminilitoris strain DSL-17 | Metabacillus | 11 | metabacillus_sediminilitoris | train_t11, partial_hexamer |
| GCF_002355475.1 | Metapseudomonas furukawaii strain KF707 | Metapseudomonas | 11 | metapseudomonas_furukawaii | train_t11 |
| GCF_017310505.1 | Methylacidiphilum caldifontis strain IT6 | Methylacidiphilum | 11 | methylacidiphilum_caldifontis | train_t11 |
| GCF_000015725.1 | Methylibium petroleiphilum PM1 | Methylibium | 11 | methylibium_petroleiphilum_pm1 | train_t11 |
| GCF_000013705.1 | Methylobacillus flagellatus KT | Methylobacillus | 11 | methylobacillus_flagellatus_kt | train_t11 |
| GCF_044501185.1 | Methylobacterium bullatum strain LMG 24788 | Methylobacterium | 11 | methylobacterium_bullatum | train_t11, partial_hexamer |
| GCF_003584645.1 | Methylocaldum marinum strain S8 | Methylocaldum | 11 | methylocaldum_marinum | train_t11 |
| GCF_000304315.1 | Methylocystis hydrogenophila | Methylocystis | 11 | methylocystis_hydrogenophila | train_t11 |
| GCF_019670005.1 | Methylomagnum ishizawai strain RS11D-Pr | Methylomagnum | 11 | methylomagnum_ishizawai | train_t11 |
| GCF_000260985.4 | Methylophaga nitratireducenticrescens | Methylophaga | 11 | methylophaga_nitratireducenticrescens | train_t11, partial_hexamer |
| GCF_000019945.1 | Methylorubrum populi BJ001 | Methylorubrum | 11 | methylorubrum_populi_bj001 | train_t11 |
| GCF_000093025.1 | Methylotenera versatilis 301 | Methylotenera | 11 | methylotenera_versatilis_301 | train_t11 |
| GCF_000968535.2 | Methylotuvimicrobium alcaliphilum 20Z | Methylotuvimicrobium | 11 | methylotuvimicrobium_alcaliphilum_20z | train_t11 |
| GCF_004135935.1 | Methylovirgula ligni strain BW863 | Methylovirgula | 11 | methylovirgula_ligni | train_t11, partial_hexamer |
| GCF_004564075.1 | Microbacterium sediminis strain YLB-01 | Microbacterium | 11 | microbacterium_sediminis | train_t11 |
| GCF_020991125.1 | Microbulbifer celer strain KCTC 12973 | Microbulbifer | 11 | microbulbifer_celer | train_t11 |
| GCF_000270245.1 | Microlunatus phosphovorus NM-1 | Microlunatus | 11 | microlunatus_phosphovorus_nm_1 | train_t11 |
| GCF_013389765.1 | Micromonospora carbonacea subsp. aurantiaca | Micromonospora | 11 | micromonospora_carbonacea_subsp_aurantiaca | train_t11 |
| GCF_000306785.1 | Modestobacter italicus | Modestobacter | 11 | modestobacter_italicus | train_t11, partial_hexamer |
| GCF_001636015.1 | Moraxella ovis strain 199/55 | Moraxella | 11 | moraxella_ovis | train_t11 |
| GCF_006094455.1 | Morganella morganii subsp. morganii strain ATCC 25830 | Morganella | 11 | morganella_morganii_subsp_morganii | train_t11 |

| accession | organism | genus | table | file_stem | sets |
|---|---|---|---|---|---|
| GCF_022749515.1 | Morococcus cerebrosus strain CIP 81.93 | Morococcus | 11 | morococcus_cerebrosus | train_t11 |
| GCF_003286435.2 | Mucilaginibacter metallidurans strain P4 | Mucilaginibacter | 11 | mucilaginibacter_metallidurans | train_t11, partial_hexamer |
| GCF_001688845.2 | Muribaculum intestinale strain YL27 | Muribaculum | 11 | muribaculum_intestinale | train_t11 |
| GCF_003966915.1 | Mycoavidus cysteinexigens strain B1EB | Mycoavidus | 11 | mycoavidus_cysteinexigens | train_t11 |
| GCF_001632805.1 | Mycobacteroides chelonae CCUG 47445 | Mycobacteroides | 11 | mycobacteroides_chelonae_ccug_47445 | train_t11 |
| GCF_010727125.1 | Mycolicibacter terrae strain JCM 12143 | Mycolicibacter | 11 | mycolicibacter_terrae | train_t11 |
| GCF_900187065.1 | Mycolicibacterium thermoresistibile strain NCTC10409 | Mycolicibacterium | 11 | mycolicibacterium_thermoresistibile | train_t11, partial_hexamer |
| GCF_000833025.1 | Myroides profundi strain D25 | Myroides | 11 | myroides_profundi | train_t11 |
| GCF_050039385.1 | Myxococcus faecalis strain O35 | Myxococcus | 11 | myxococcus_faecalis | train_t11 |
| GCF_000024365.1 | Nakamurella multipartita DSM 44233 | Nakamurella | 11 | nakamurella_multipartita_dsm_44233 | train_t11 |
| GCF_026965555.1 | Nannocystis punicea strain FL3 | Nannocystis | 11 | nannocystis_punicea | train_t11, partial_hexamer |
| GCF_000020005.1 | Natranaerobius thermophilus JW/NM-WN-LF | Natranaerobius | 11 | natranaerobius_thermophilus_jw_nm | train_t11 |
| GCF_000021725.1 | Nautilia profundicola AmH | Nautilia | 11 | nautilia_profundicola_amh | train_t11 |
| GCF_006542335.1 | Neokomagataea tanensis strain AH13 = NBRC 106556 | Neokomagataea | 11 | neokomagataea_tanensis | train_t11 |
| GCF_001267435.1 | Neomoorella thermoacetica strain DSM 2955 | Neomoorella | 11 | neomoorella_thermoacetica | train_t11 |
| GCF_000731315.1 | Neorhizobium galegae bv. orientalis str. HAMBI 540 | Neorhizobium | 11 | neorhizobium_galegae_bv_orientalis | train_t11, partial_hexamer |
| GCF_000632985.1 | Neorickettsia helminthoeca str. Oregon | Neorickettsia | 11 | neorickettsia_helminthoeca_str_oregon | train_t11 |
| GCF_008630635.1 | Neptunomonas concharum strain JCM17730 | Neptunomonas | 11 | neptunomonas_concharum | train_t11 |
| GCF_000246855.1 | Niastella koreensis GR20-10 | Niastella | 11 | niastella_koreensis_gr20_10 | train_t11 |
| GCF_002310495.1 | Nibricoccus aquaticus strain HZ-65 | Nibricoccus | 11 | nibricoccus_aquaticus | train_t11, partial_hexamer |
| GCF_027946175.1 | Nitratiruptor tergarcus DSM 16512 | Nitratiruptor | 11 | nitratiruptor_tergarcus_dsm_16512 | train_t11 |
| GCF_000013885.1 | Nitrobacter hamburgensis X14 | Nitrobacter | 11 | nitrobacter_hamburgensis_x14 | train_t11 |
| GCF_010983895.1 | Nitrogeniibacter mangrovi strain M9-3-2 | Nitrogeniibacter | 11 | nitrogeniibacter_mangrovi | train_t11 |
| GCF_000012805.1 | Nitrosococcus oceani ATCC 19707 | Nitrosococcus | 11 | nitrosococcus_oceani_atcc_19707 | train_t11 |
| GCF_001007935.1 | Nitrosomonas communis strain Nm2 | Nitrosomonas | 11 | nitrosomonas_communis | train_t11, partial_hexamer |
| GCF_000355765.4 | Nitrosospira lacus strain APG3 | Nitrosospira | 11 | nitrosospira_lacus | train_t11 |
| GCF_001273775.1 | Nitrospira moscoviensis strain NSP M-1 | Nitrospira | 11 | nitrospira_moscoviensis | train_t11 |
| GCF_052474395.1 | Niveispirillum fermenti strain CC-LY736 | Niveispirillum | 11 | niveispirillum_fermenti | train_t11 |
| GCF_013744875.1 | Nocardia huaxiensis strain WCH-YHL-001 | Nocardia | 11 | nocardia_huaxiensis | train_t11, partial_hexamer |
| GCF_001653335.1 | Nocardioides dokdonensis FR1436 | Nocardioides | 11 | nocardioides_dokdonensis_fr1436 | train_t11 |
| GCF_018316655.1 | Nocardiopsis changdeensis strain Mg02 | Nocardiopsis | 11 | nocardiopsis_changdeensis | train_t11 |
| GCF_002117085.1 | Nonlabens tegetincola strain NBRC 100970 | Nonlabens | 11 | nonlabens_tegetincola | train_t11 |
| GCF_000767465.1 | Novosphingobium pentaromativorans US6-1 | Novosphingobium | 11 | novosphingobium_pentaromativorans_us6_1 | train_t11 |
| GCF_014334095.1 | Novosphingopyxis iocasae strain PB63 | Novosphingopyxis | 11 | novosphingopyxis_iocasae | train_t11, partial_hexamer |
| GCF_000183745.1 | Oceanithermus profundus DSM 14977 | Oceanithermus | 11 | oceanithermus_profundus_dsm_14977 | train_t11 |
| GCF_002278035.1 | Ochrobactrum quorumnocens strain A44 | Ochrobactrum | 11 | ochrobactrum_quorumnocens | train_t11 |
| GCF_001187845.1 | Octadecabacter temperatus strain SB1 | Octadecabacter | 11 | octadecabacter_temperatus | train_t11 |
| GCF_900187175.1 | Odoribacter splanchnicus strain NCTC10825 | Odoribacter | 11 | odoribacter_splanchnicus | train_t11, partial_hexamer |
| GCF_004102045.2 | Oenococcus sicerae strain UCMA15228 | Oenococcus | 11 | oenococcus_sicerae | train_t11 |
| GCF_002162375.1 | Oleiphilus messinensis strain ME102 | Oleiphilus | 11 | oleiphilus_messinensis | train_t11 |
| GCF_016028735.1 | Oligella ureolytica strain FDAARGOS_872 | Oligella | 11 | oligella_ureolytica | train_t11 |
| GCF_000143845.1 | Olsenella uli DSM 7084 | Olsenella | 11 | olsenella_uli_dsm_7084 | train_t11 |
| GCF_000019965.1 | Opitutus terrae PB90-1 | Opitutus | 11 | opitutus_terrae_pb90_1 | train_t11, partial_hexamer |
| GCF_050821495.1 | Ottowia caeni strain KCTC 82183 | Ottowia | 11 | ottowia_caeni | train_t11 |
| GCF_000236705.1 | Owenweeksia hongkongensis DSM 17368 | Owenweeksia | 11 | owenweeksia_hongkongensis_dsm_17368 | train_t11 |
| GCF_002504165.1 | Pacificitalea manganoxidans strain DY25 | Pacificitalea | 11 | pacificitalea_manganoxidans | train_t11 |
| GCF_027557445.1 | Paenalcaligenes faecalis strain YLCF04 | Paenalcaligenes | 11 | paenalcaligenes_faecalis | train_t11, partial_hexamer |
| GCF_021919345.1 | Paenarthrobacter nicotinovorans strain ATCC 49919 | Paenarthrobacter | 11 | paenarthrobacter_nicotinovorans | train_t11 |
| GCF_028606985.1 | Paenibacillus kyungheensis strain KACC 18744 | Paenibacillus | 11 | paenibacillus_kyungheensis | train_t11 |
| GCF_003534205.1 | Paenilisteria weihenstephanensis strain WS 4560 | Paenilisteria | 11 | paenilisteria_weihenstephanensis | train_t11 |
| GCF_000183135.1 | Paludibacter propionicigenes WB4 | Paludibacter | 11 | paludibacter_propionicigenes_wb4 | train_t11 |
| GCF_015277775.1 | Paludibaculum fermentans strain P105 | Paludibaculum | 11 | paludibaculum_fermentans | train_t11, partial_hexamer |
| GCF_001956985.1 | Paludisphaera borealis strain PX4 | Paludisphaera | 11 | paludisphaera_borealis | train_t11 |
| GCF_001017775.3 | Pandoraea thiooxydans strain DSM 25325 | Pandoraea | 11 | pandoraea_thiooxydans | train_t11 |
| GCF_019048385.1 | Pantoea agglomerans strain FDAARGOS 1447 | Pantoea | 11 | pantoea_agglomerans | train_t11 |
| GCF_002278075.1 | Paraburkholderia aromaticivorans strain BN5 | Paraburkholderia | 11 | paraburkholderia_aromaticivorans | train_t11, partial_hexamer |
| GCF_000176855.2 | Paracidovorax avenae ATCC 19860 | Paracidovorax | 11 | paracidovorax_avenae_atcc_19860 | train_t11 |
| GCF_019916025.1 | Paraclostridium bifermentans strain DSM 14991 | Paraclostridium | 11 | paraclostridium_bifermentans | train_t11 |

| accession | organism | genus | table | file_stem | sets |
|---|---|---|---|---|---|
| GCF_028553745.1 | Paracoccus seriniphilus strain DSM 14827 | Paracoccus | 11 | paracoccus_seriniphilus | train_t11 |
| GCF_016801025.1 | Paradevosia shaoguanensis strain J5-3 | Paradevosia | 11 | paradevosia_shaoguanensis | train_t11 |
| GCF_003555545.1 | Paraflavitalea soli strain 5GH32-13 | Paraflavitalea | 11 | paraflavitalea_soli | train_t11, partial_hexamer |
| GCF_001700985.1 | Parageobacillus thermoglucosidasius strain Wild Type | Parageobacillus | 11 | parageobacillus_thermoglucosidasius | train_t11 |
| GCF_001042675.1 | Parascardovia denticolens DSM 10105 = JCM 12538 | Parascardovia | 11 | parascardovia_denticolens_dsm_10105 | train_t11 |
| GCF_004358345.1 | Parashewanella spongiae strain HJ039 | Parashewanella | 11 | parashewanella_spongiae | train_t11 |
| GCF_000195975.1 | Parasynechococcus marenigrum WH 8102 | Parasynechococcus | 11 | parasynechococcus_marenigrum_wh_8102 | train_t11, partial_hexamer |
| GCF_000017565.1 | Parvibaculum lavamentivorans DS-1 | Parvibaculum | 11 | parvibaculum_lavamentivorans_ds_1 | train_t11 |
| GCF_900637905.1 | Parvimonas micra strain NCTC11808 | Parvimonas | 11 | parvimonas_micra | train_t11 |
| GCF_000152825.2 | Parvularcula bermudensis HTCC2503 | Parvularcula | 11 | parvularcula_bermudensis_htcc2503 | train_t11 |
| GCF_900186835.1 | Pasteurella dagmatis strain NCTC11617 | Pasteurella | 11 | pasteurella_dagmatis | train_t11 |
| GCF_000829395.1 | Paucilactobacillus hokkaidonensis JCM 18461 strain LOOC260 | Paucilactobacillus | 11 | paucilactobacillus_hokkaidonensis_jcm_18461 | train_t11, partial_hexamer |
| GCF_001742145.1 | Pectobacterium parmentieri strain RNS 08-42-1A | Pectobacterium | 11 | pectobacterium_parmentieri | train_t11 |
| GCF_016134045.1 | Pelagovum pacificum strain SM1903 | Pelagovum | 11 | pelagovum_pacificum | train_t11 |
| GCF_000020645.1 | Pelodictyon phaeoclathratiforme BU-1 | Pelodictyon | 11 | pelodictyon_phaeoclathratiforme_bu_1 | train_t11 |
| GCF_003966975.1 | Pelolinea submarina strain MO-CFX1 | Pelolinea | 11 | pelolinea_submarina | train_t11, partial_hexamer |
| GCF_037157775.1 | Pendulispora brunnea strain MSr12523 | Pendulispora | 11 | pendulispora_brunnea | train_t11 |
| GCF_008151785.1 | Peptacetobacter hiranonis strain DSM 13275 | Peptacetobacter | 11 | peptacetobacter_hiranonis | train_t11 |
| GCF_002243645.1 | Peribacillus simplex NBRC 15720 = DSM 1321 | Peribacillus | 11 | peribacillus_simplex_nbrc_15720 | train_t11 |
| GCF_009756665.1 | Permianibacter aggregans strain HW001 | Permianibacter | 11 | permianibacter_aggregans | train_t11 |
| GCF_000021565.1 | Persephonella marina EX-H1 | Persephonella | 11 | persephonella_marina_ex_h1 | train_t11, partial_hexamer |
| GCF_007993775.1 | Persicimonas caeni strain YN101 | Persicimonas | 11 | persicimonas_caeni | train_t11 |
| GCF_042466665.1 | Peterkaempfera sp. SMS 1(5)a | Peterkaempfera | 11 | peterkaempfera_podocarpi | train_t11 |
| GCF_000018605.1 | Petrotoga mobilis SJ95 | Petrotoga | 11 | petrotoga_mobilis_sj95 | train_t11 |
| GCF_000511385.1 | Phaeobacter gallaeciensis DSM 26640 | Phaeobacter | 11 | phaeobacter_gallaeciensis_dsm_26640 | train_t11, partial_hexamer |
| GCF_000017265.1 | Phenylobacterium zucineum HLK1 | Phenylobacterium | 11 | phenylobacterium_zucineum_hlk1 | train_t11 |
| GCF_000317475.1 | Phormidium nigroviride PCC 7112 | Phormidium | 11 | phormidium_nigroviride_pcc_7112 | train_t11 |
| GCF_003343245.1 | Photorhabdus laumondii subsp. laumondii strain TT01 | Photorhabdus | 11 | photorhabdus_laumondii_subsp_laumondii | train_t11 |
| GCF_011764565.1 | Phytohabitans suffuscus strain NBRC 105367 | Phytohabitans | 11 | phytohabitans_suffuscus | train_t11, partial_hexamer |
| GCF_002762215.1 | Piscinibacter gummiphilus strain NBRC 109400 | Piscinibacter | 11 | piscinibacter_gummiphilus | train_t11 |
| GCF_000092105.1 | Planctopirus limnophila DSM 3776 | Planctopirus | 11 | planctopirus_limnophila_dsm_3776 | train_t11 |
| GCF_001687665.2 | Planococcus donghaensis strain DSM 22276 | Planococcus | 11 | planococcus_donghaensis | train_t11 |
| GCF_046844695.1 | Pokkaliibacter plantistimulans strain L1E11 | Pokkaliibacter | 11 | pokkaliibacter_plantistimulans | train_t11 |
| GCF_038024045.1 | Polaribacter staleyi strain KCTC 52773 | Polaribacter | 11 | polaribacter_staleyi | train_t11, partial_hexamer |
| GCF_000015505.1 | Polaromonas naphthalenivorans CJ2 | Polaromonas | 11 | polaromonas_naphthalenivorans_cj2 | train_t11 |
| GCF_005144635.2 | Polyangium aurulentum strain SDU3-1 | Polyangium | 11 | polyangium_aurulentum | train_t11 |
| GCF_018324255.1 | Polymorphospora rubra strain NBRC 101157 | Polymorphospora | 11 | polymorphospora_rubra | train_t11 |
| GCF_000192745.1 | Polymorphum gilvum SL003B-26A1 | Polymorphum | 11 | polymorphum_gilvum_sl003b_26a1 | train_t11, partial_hexamer |
| GCF_000016345.1 | Polynucleobacter asymbioticus QLW-P1DMWA-1 | Polynucleobacter | 11 | polynucleobacter_asymbioticus_qlw_p1dmwa | train_t11 |
| GCF_000973725.1 | Pontibacter korlensis strain X14-1T | Pontibacter | 11 | pontibacter_korlensis | train_t11 |
| GCF_000010505.1 | Porphyromonas gingivalis ATCC 33277 | Porphyromonas | 11 | porphyromonas_gingivalis_atcc_33277 | train_t11 |
| GCF_013283835.1 | Poseidonibacter lekithochrous strain DSM 100870 | Poseidonibacter | 11 | poseidonibacter_lekithochrous | train_t11 |
| GCF_002240355.1 | Prauserella marina strain DSM 45268 | Prauserella | 11 | prauserella_marina | train_t11, partial_hexamer |
| GCF_000144405.1 | Prevotella melaninogenica ATCC 25845 | Prevotella | 11 | prevotella_melaninogenica_atcc_25845 | train_t11 |
| GCF_000940845.1 | Propionibacterium freudenreichii subsp. freudenreichii strain 20271T | Propionibacterium | 11 | propionibacterium_freudenreichii_subsp_freudenreichii | train_t11 |
| GCF_000020625.1 | Prosthecochloris aestuarii DSM 271 | Prosthecochloris | 11 | prosthecochloris_aestuarii_dsm_271 | train_t11 |
| GCF_029193595.2 | Providencia hangzhouensis strain PR-310 | Providencia | 11 | providencia_hangzhouensis | train_t11, partial_hexamer |
| GCF_000022025.1 | Pseudarthrobacter chlorophenolicus A6 | Pseudarthrobacter | 11 | pseudarthrobacter_chlorophenolicus_a6 | train_t11 |
| GCF_007970185.1 | Pseudobacter ginsenosidimutans strain Gsoil 221 | Pseudobacter | 11 | pseudobacter_ginsenosidimutans | train_t11 |
| GCF_000348725.1 | Pseudobdellovibrio exovorus JSS | Pseudobdellovibrio | 11 | pseudobdellovibrio_exovorus_jss | train_t11 |
| GCF_030406725.1 | Pseudoblastomonas flavescens isolate SCSIO 75105 | Pseudoblastomonas | 11 | pseudoblastomonas_flavescens | train_t11 |

| accession | organism | genus | table | file_stem | sets |
|---|---|---|---|---|---|
| GCF_021172065.1 | Pseudocitrobacter corydidari isolate G163CM | Pseudocitrobacter | 11 | pseudocitrobacter_corydidari | train_t11, partial_hexamer |
| GCF_000176915.2 | Pseudodesulfovibrio aespoeensis Aspo-2 | Pseudodesulfovibrio | 11 | pseudodesulfovibrio_aespoeensis_aspo_2 | train_t11 |
| GCF_000166135.1 | Pseudofrankia inefficax | Pseudofrankia | 11 | pseudofrankia_inefficax | train_t11 |
| GCF_010669245.1 | Pseudolactococcus raffinolactis strain KACC 13441 | Pseudolactococcus | 11 | pseudolactococcus_raffinolactis | train_t11 |
| GCF_007990505.1 | Pseudoleptotrichia goodfellowii strain JCM16774 | Pseudoleptotrichia | 11 | pseudoleptotrichia_goodfellowii | train_t11, partial_hexamer |
| GCF_003945385.1 | Pseudonocardia autotrophica strain NBRC 12743 | Pseudonocardia | 11 | pseudonocardia_autotrophica | train_t11 |
| GCF_003590145.2 | Pseudooceanicola algae strain Lw-13e | Pseudooceanicola | 11 | pseudooceanicola_algae | train_t11 |
| GCF_000190735.1 | Pseudopedobacter saltans DSM 12145 | Pseudopedobacter | 11 | pseudopedobacter_saltans_dsm_12145 | train_t11 |
| GCF_002119765.1 | Pseudorhodoplanes sinuspersici strain RIPI110 | Pseudorhodoplanes | 11 | pseudorhodoplanes_sinuspersici | train_t11 |
| GCF_022631235.3 | Psychrobacter raelei strain PraFG1 | Psychrobacter | 11 | psychrobacter_raelei | train_t11, partial_hexamer |
| GCF_000153485.2 | Psychroflexus torquis ATCC 700755 | Psychroflexus | 11 | psychroflexus_torquis_atcc_700755 | train_t11 |
| GCF_003008555.2 | Pukyongiella litopenaei strain SH-1 | Pukyongiella | 11 | pukyongiella_litopenaei | train_t11 |
| GCF_012848855.1 | Pyruvatibacter mobilis strain CGMCC 1.15125 | Pyruvatibacter | 11 | pyruvatibacter_mobilis | train_t11 |
| GCF_021173085.2 | Ralstonia wenshanensis strain 56D2 | Ralstonia | 11 | ralstonia_wenshanensis | train_t11, partial_hexamer |
| GCF_004011135.1 | Rathayibacter festucae DSM 15932 | Rathayibacter | 11 | rathayibacter_festucae_dsm_15932 | train_t11 |
| GCF_052828705.1 | Reella acinonychis strain 22721-9-1 | Reella | 11 | reella_acinonychis | train_t11 |
| GCF_000018885.1 | Renibacterium salmoninarum ATCC 33209 | Renibacterium | 11 | renibacterium_salmoninarum_atcc_33209 | train_t11 |
| GCF_002355275.1 | Rhizorhabdus dicambivorans strain Ndbn-20 | Rhizorhabdus | 11 | rhizorhabdus_dicambivorans | train_t11 |
| GCF_003130705.1 | Rhodococcus oxybenzonivorans strain S2-17 | Rhodococcus | 11 | rhodococcus_oxybenzonivorans | train_t11, partial_hexamer |
| GCF_010119975.1 | Rhodocytophaga rosea strain 172606-1 | Rhodocytophaga | 11 | rhodocytophaga_rosea | train_t11 |
| GCF_001955715.1 | Rhodoferax saidenbachensis strain DSM 22694 | Rhodoferax | 11 | rhodoferax_saidenbachensis | train_t11 |
| GCF_000699505.1 | Rhodoluna lacicola strain MWH-Ta8 | Rhodoluna | 11 | rhodoluna_lacicola | train_t11 |
| GCF_000196115.1 | Rhodopirellula baltica SH 1 | Rhodopirellula | 11 | rhodopirellula_baltica_sh_1 | train_t11, partial_hexamer |
| GCF_000024845.1 | Rhodothermus marinus DSM 4252 | Rhodothermus | 11 | rhodothermus_marinus_dsm_4252 | train_t11 |
| GCF_937425535.1 | Rhodovastum atsumiense strain G2-11 chromosome RHOA | Rhodovastum | 11 | rhodovastum_atsumiense | train_t11 |
| GCF_001633165.1 | Rhodovulum sulfidophilum DSM 1374 | Rhodovulum | 11 | rhodovulum_sulfidophilum_dsm_1374 | train_t11 |
| GCF_000021805.1 | Rippkaea orientalis PCC 8801 | Rippkaea | 11 | rippkaea_orientalis_pcc_8801 | train_t11 |
| GCF_045061065.1 | Roseburia faecis strain JCM 17581 | Roseburia | 11 | roseburia_faecis | train_t11, partial_hexamer |
| GCF_001999245.1 | Roseibium algicola strain RMAR6-6 | Roseibium | 11 | roseibium_algicola | train_t11 |
| GCF_014681765.1 | Roseicitreum antarcticum strain ZS2-28 | Roseicitreum | 11 | roseicitreum_antarcticum | train_t11 |
| GCF_008065135.1 | Roseimaritima ulvae strain UC8 | Roseimaritima | 11 | roseimaritima_ulvae | train_t11 |
| GCF_001870665.2 | Roseinatronobacter bogoriensis subsp. barguzinensis strain alga05 | Roseinatronobacter | 11 | roseinatronobacter_bogoriensis_subsp_barguzinensis | train_t11, partial_hexamer |
| GCF_000154785.2 | Roseobacter litoralis Och 149 | Roseobacter | 11 | roseobacter_litoralis_och_149 | train_t11 |
| GCF_008728195.1 | Roseovarius indicus strain DSM 26383 | Roseovarius | 11 | roseovarius_indicus | train_t11 |
| GCF_016028855.1 | Rothia kristinae strain FDAARGOS_864 | Rothia | 11 | rothia_kristinae | train_t11 |
| GCF_007741535.1 | Rubripirellula lacrimiformis strain K22.7 | Rubripirellula | 11 | rubripirellula_lacrimiformis | train_t11 |
| GCF_000011965.2 | Ruegeria pomeroyi DSS-3 | Ruegeria | 11 | ruegeria_pomeroyi_dss_3 | train_t11, partial_hexamer |
| GCF_001579845.1 | Rhodoplanes sp. Z2-YC6860 | Rhodoplanes | 11 | rugositalea_oryzae | train_t11 |
| GCF_029318685.1 | Ruminiclostridium papyrosolvens DSM 2782 | Ruminiclostridium | 11 | ruminiclostridium_papyrosolvens_dsm_2782 | train_t11 |
| GCF_049562855.1 | Ruminococcus callidus strain ATCC 27760 | Ruminococcus | 11 | ruminococcus_callidus | train_t11 |
| GCF_025152405.1 | [Ruminococcus] lactaris ATCC 29176 | Ruminococcus | 11 | ruminococcus_lactaris_atcc_29176 | train_t11, partial_hexamer |
| GCF_000218895.1 | Runella slithyformis DSM 19594 | Runella | 11 | runella_slithyformis_dsm_19594 | train_t11 |
| GCF_006542275.1 | Saccharibacillus brassicae strain ATSA2 | Saccharibacillus | 11 | saccharibacillus_brassicae | train_t11 |
| GCF_000023865.1 | Saccharomonospora viridis DSM 43017 | Saccharomonospora | 11 | saccharomonospora_viridis_dsm_43017 | train_t11 |
| GCF_000013665.1 | Saccharophagus degradans 2-40 | Saccharophagus | 11 | saccharophagus_degradans_2_40 | train_t11 |
| GCF_049200415.1 | Saccharopolyspora spinosa NRRL 18395 | Saccharopolyspora | 11 | saccharopolyspora_spinosa_nrrl_18395 | train_t11, partial_hexamer |
| GCF_003367315.1 | Saccharospirillum mangrovi strain HK-33 | Saccharospirillum | 11 | saccharospirillum_mangrovi | train_t11 |
| GCF_000328705.1 | Saccharothrix espanaensis DSM 44229 | Saccharothrix | 11 | saccharothrix_espanaensis_dsm_44229 | train_t11 |
| GCF_039724765.1 | Sagittula stellata E-37 | Sagittula | 11 | sagittula_stellata_e_37 | train_t11 |
| GCF_001685435.2 | Salimicrobium jeotgali strain MJ3 | Salimicrobium | 11 | salimicrobium_jeotgali | train_t11, partial_hexamer |
| GCF_003006155.1 | Salinicola tamaricis strain F01 | Salinicola | 11 | salinicola_tamaricis | train_t11 |
| GCF_000507245.1 | Salinispira pacifica | Salinispira | 11 | salinispira_pacifica | train_t11 |
| GCF_000016425.1 | Salinispora tropica CNB-440 | Salinispora | 11 | salinispora_tropica_cnb_440 | train_t11 |
| GCF_005280275.1 | Salinivibrio kushneri strain AL184 | Salinivibrio | 11 | salinivibrio_kushneri | train_t11 |
| GCF_001969385.1 | Salipiger profundus strain JLT2016 | Salipiger | 11 | salipiger_profundus | train_t11, partial_hexamer |
| GCF_000737325.1 | Sandaracinus amylolyticus strain DSM 53668 | Sandaracinus | 11 | sandaracinus_amylolyticus | train_t11 |

| accession | organism | genus | table | file_stem | sets |
|---|---|---|---|---|---|
| GCF_000024925.1 | Sanguibacter keddieii DSM 10542 | Sanguibacter | 11 | sanguibacter_keddieii_dsm_10542 | train_t11 |
| GCF_001042695.1 | Scardovia inopinata JCM 12537 | Scardovia | 11 | scardovia_inopinata_jcm_12537 | train_t11 |
| GCF_031191545.1 | Schaalia odontolytica strain LMG 18080 | Schaalia | 11 | schaalia_odontolytica | train_t11, partial_hexamer |
| GCF_000024405.1 | Sebaldella termitidis ATCC 33386 | Sebaldella | 11 | sebaldella_termitidis_atcc_33386 | train_t11 |
| GCF_002117005.1 | Sedimentisphaera salicampi strain ST-PulAB-D4 | Sedimentisphaera | 11 | sedimentisphaera_salicampi | train_t11 |
| GCF_033547095.1 | Sediminicoccus rosea strain R-30 | Sediminicoccus | 11 | sediminicoccus_rosea | train_t11 |
| GCF_000143985.1 | Sediminispirochaeta smaragdinae DSM 11293 | Sediminispirochaeta | 11 | sediminispirochaeta_smaragdinae_dsm_11293 | train_t11 |
| GCF_900637655.1 | Segatella oris strain NCTC13071 | Segatella | 11 | segatella_oris | train_t11, partial_hexamer |
| GCF_000092825.1 | Segniliparus rotundus DSM 44985 | Segniliparus | 11 | segniliparus_rotundus_dsm_44985 | train_t11 |
| GCF_000208405.1 | Selenomonas sputigena ATCC 35185 | Selenomonas | 11 | selenomonas_sputigena_atcc_35185 | train_t11 |
| GCF_045038405.1 | Sellimonas caecigallum strain JCM 35759 | Sellimonas | 11 | sellimonas_caecigallum | train_t11 |
| GCF_006337125.1 | Serinicoccus chungangensis strain CCUG 59777 | Serinicoccus | 11 | serinicoccus_chungangensis | train_t11, partial_hexamer |
| GCF_000828915.1 | Serpentinimonas maccroryi strain B1 | Serpentinimonas | 11 | serpentinimonas_maccroryi | train_t11 |
| GCF_001642805.2 | Serratia surfactantfaciens strain YD25 | Serratia | 11 | serratia_surfactantfaciens | train_t11 |
| GCF_000262305.1 | Shimwellia blattae DSM 4481 = NBRC 105725 | Shimwellia | 11 | shimwellia_blattae_dsm_4481 | train_t11 |
| GCF_020883495.1 | Shinella zoogloeoides strain ATCC 19623 | Shinella | 11 | shinella_zoogloeoides | train_t11, partial_hexamer |
| GCF_000025705.1 | Sideroxydans lithotrophicus ES-1 | Sideroxydans | 11 | sideroxydans_lithotrophicus_es_1 | train_t11 |
| GCF_003970735.1 | Silicimonas algicola strain KC90 | Silicimonas | 11 | silicimonas_algicola | train_t11 |
| GCF_000237205.1 | Simkania negevensis Z chromosome gsn.131 | Simkania | 11 | simkania_negevensis_z | train_t11 |
| GCF_002951835.1 | Simonsiella muelleri ATCC 29453 | Simonsiella | 11 | simonsiella_muelleri_atcc_29453 | train_t11 |
| GCF_001577305.1 | Sinomonas atrocyanea strain KCTC 3377 | Sinomonas | 11 | sinomonas_atrocyanea | train_t11, partial_hexamer |
| GCF_900637575.1 | Slackia heliotrinireducens strain NCTC11029 | Slackia | 11 | slackia_heliotrinireducens | train_t11 |
| GCF_000973085.1 | Sneathia vaginalis strain SN35 | Sneathia | 11 | sneathia_vaginalis | train_t11 |
| GCF_026409565.1 | Sneathiella aquimaris strain 216LB-ZA1-12 | Sneathiella | 11 | sneathiella_aquimaris | train_t11 |
| GCF_000600005.1 | Snodgrassella alvi wkB2 | Snodgrassella | 11 | snodgrassella_alvi_wkb2 | train_t11, partial_hexamer |
| GCF_000242635.2 | Solitalea canadensis DSM 3403 | Solitalea | 11 | solitalea_canadensis_dsm_3403 | train_t11 |
| GCF_036323475.1 | Solobacterium moorei strain JCM10645 | Solobacterium | 11 | solobacterium_moorei | train_t11 |
| GCF_000024985.1 | Sphaerobacter thermophilus DSM 20745 | Sphaerobacter | 11 | sphaerobacter_thermophilus_dsm_20745 | train_t11 |
| GCF_022869165.1 | Sphaerochaeta associata strain GLS2T | Sphaerochaeta | 11 | sphaerochaeta_associata | train_t11 |
| GCF_011046555.1 | Sphingobacterium lactis strain DSM 22361 | Sphingobacterium | 11 | sphingobacterium_lactis | train_t11, partial_hexamer |
| GCF_000091125.1 | Sphingobium indicum UT26S | Sphingobium | 11 | sphingobium_indicum_ut26s | train_t11 |
| GCF_000764535.1 | Sphingomonas taxi strain ATCC 55669 | Sphingomonas | 11 | sphingomonas_taxi | train_t11 |
| GCF_000319575.2 | Spiribacter salinus M19-40 | Spiribacter | 11 | spiribacter_salinus_m19_40 | train_t11 |
| GCF_000242595.2 | Spirochaeta africana DSM 8902 | Spirochaeta | 11 | spirochaeta_africana_dsm_8902 | train_t11, partial_hexamer |
| GCF_011604685.1 | Spirosoma aureum strain BT328 | Spirosoma | 11 | spirosoma_aureum | train_t11 |
| GCF_001941975.2 | Sporomusa sphaeroides DSM 2875 | Sporomusa | 11 | sporomusa_sphaeroides_dsm_2875 | train_t11 |
| GCF_000024545.1 | Stackebrandtia nassauensis DSM 44728 | Stackebrandtia | 11 | stackebrandtia_nassauensis_dsm_44728 | train_t11 |
| GCF_028752115.1 | Stenotrophomonas forensis strain DFS-20110405 | Stenotrophomonas | 11 | stenotrophomonas_forensis | train_t11 |
| GCF_038443385.1 | Stieleria varia strain Pla52n | Stieleria | 11 | stieleria_varia | train_t11, partial_hexamer |
| GCF_052936015.1 | Streptomyces rosealbus strain DSM 41833 | Streptomyces | 11 | streptomyces_rosealbus | train_t11 |
| GCF_016028515.1 | Stutzerimonas frequens strain FDAARGOS_877 | Stutzerimonas | 11 | stutzerimonas_frequens | train_t11 |
| GCF_017498545.1 | Sulfidibacter corallicola strain M133 | Sulfidibacter | 11 | sulfidibacter_corallicola | train_t11 |
| GCF_000297055.2 | Sulfuricella denitrificans skB26 | Sulfuricella | 11 | sulfuricella_denitrificans_skb26 | train_t11, partial_hexamer |
| GCF_000183725.1 | Sulfuricurvum kujiense DSM 16994 | Sulfuricurvum | 11 | sulfuricurvum_kujiense_dsm_16994 | train_t11 |
| GCF_000021545.1 | Sulfurihydrogenibium azorense Az-Fu1 | Sulfurihydrogenibium | 11 | sulfurihydrogenibium_azorense_az_fu1 | train_t11 |
| GCF_000242915.1 | Sulfurimonas gotlandica GD1 | Sulfurimonas | 11 | sulfurimonas_gotlandica_gd1 | train_t11, rescoring_training |
| GCF_001723605.1 | Sulfurospirillum halorespirans DSM 13726 strain PCE-M2 | Sulfurospirillum | 11 | sulfurospirillum_halorespirans_dsm_13726 | train_t11, rescoring_training |
| GCF_002250055.1 | Sutcliffiella cohnii strain DSM 6307 | Sutcliffiella | 11 | sutcliffiella_cohnii | train_t11, rescoring_training, partial_hexamer |
| GCF_000009905.1 | Symbiobacterium thermophilum IAM 14863 | Symbiobacterium | 11 | symbiobacterium_thermophilum_iam_14863 | train_t11, rescoring_training |
| GCF_019797845.1 | Symbiopectobacterium purcellii strain SyEd1 | Symbiopectobacterium | 11 | symbiopectobacterium_purcellii | train_t11, rescoring_training |
| GCF_007747995.1 | Symmachiella dynata strain Mal52 | Symmachiella | 11 | symmachiella_dynata | train_t11, rescoring_training |
| GCF_022984195.1 | Synechococcus elongatus PCC 6301 | Synechococcus | 11 | synechococcus_elongatus_pcc_6301 | train_t11, rescoring_training, partial_hexamer |
| GCF_000014965.1 | Syntrophobacter fumaroxidans MPOB | Syntrophobacter | 11 | syntrophobacter_fumaroxidans_mpob | train_t11, rescoring_training |
| GCF_000190635.1 | Syntrophobotulus glycolicus DSM 8271 | Syntrophobotulus | 11 | syntrophobotulus_glycolicus_dsm_8271 | train_t11, rescoring_training |

| accession | **organism** | **genus** | **table** | file_stem | **sets** |
|---|---|---|---|---|---|
| GCF_000014725.1 | Syntrophomonas wolfei subsp. wolfei str. Goettingen G311 | Syntrophomonas | 11 | syntrophomonas_wolfei_subsp_wolfei | train_t11, rescoring_training |
| GCF_000092405.1 | Syntrophothermus lipocalidus DSM 12680 | Syntrophothermus | 11 | syntrophothermus_lipocalidus_dsm_12680 | train_t11, rescoring_training |
| GCF_000013405.1 | Syntrophus aciditrophicus SB | Syntrophus | 11 | syntrophus_aciditrophicus_sb | train_t11, rescoring_training, partial_hexamer |
| GCF_002163585.1 | Tatumella citrea strain DSM 13699 | Tatumella | 11 | tatumella_citrea | train_t11, rescoring_training |
| GCF_900637125.1 | Taylorella equigenitalis ATCC 35865 strain NCTC 11184 | Taylorella | 11 | taylorella_equigenitalis_atcc_35865 | train_t11, rescoring_training |
| GCF_029223865.1 | Telluria mixta strain ACM 1762 | Telluria | 11 | telluria_mixta | train_t11, rescoring_training |
| GCF_900119795.1 | Tenacibaculum maritimum NCIMB 2154 chromosome MARIT | Tenacibaculum | 11 | tenacibaculum_maritimum_ncimb_2154 | train_t11, rescoring_training, partial_hexamer |
| GCF_000213235.1 | Tepidanaerobacter acetatoxydans Re1 | Tepidanaerobacter | 11 | tepidanaerobacter_acetatoxydans_re1 | train_t11, rescoring_training |
| GCF_008838325.1 | Tepidiforma bonchosmolovskayae strain 3753O | Tepidiforma | 11 | tepidiforma_bonchosmolovskayae | train_t11, rescoring_training |
| GCF_020162115.1 | Tepidimonas taiwanensis strain LMG 22826 | Tepidimonas | 11 | tepidimonas_taiwanensis | train_t11, rescoring_training |
| GCF_037935975.1 | Teredinibacter turnerae strain T7902 | Teredinibacter | 11 | teredinibacter_turnerae | train_t11, rescoring_training |
| GCF_038725785.1 | Termitidicoccus mucosus strain TSB47 | Termitidicoccus | 11 | termitidicoccus_mucosus | train_t11, rescoring_training, partial_hexamer |
| GCF_000265425.1 | Terriglobus roseus DSM 18391 | Terriglobus | 11 | terriglobus_roseus_dsm_18391 | train_t11, rescoring_training |
| GCF_032598785.1 | Terrisporobacter petrolearius strain JCM 19845 | Terrisporobacter | 11 | terrisporobacter_petrolearius | train_t11, rescoring_training |
| GCF_001997295.1 | Tessaracoccus flavus strain RP1 | Tessaracoccus | 11 | tessaracoccus_flavus | train_t11, rescoring_training |
| GCF_003795145.1 | Tetragenococcus koreensis strain KCTC 3924 | Tetragenococcus | 11 | tetragenococcus_koreensis | train_t11, rescoring_training, partial_hexamer |
| GCF_000355675.1 | Thalassolituus oleivorans MIL-1 | Thalassolituus | 11 | thalassolituus_oleivorans_mil_1 | train_t11, rescoring_training |
| GCF_000300235.2 | Thalassospira xiamenensis M-5 = DSM 17429 strain M-5 | Thalassospira | 11 | thalassospira_xiamenensis_m_5 | train_t11, rescoring_training |
| GCF_030295935.1 | Thalassotalea piscium strain JCM 18590 | Thalassotalea | 11 | thalassotalea_piscium | train_t11, rescoring_training |
| GCF_003030465.1 | Thauera aromatica K172 | Thauera | 11 | thauera_aromatica_k172 | train_t11, rescoring_training |
| GCF_000184705.1 | Thermaerobacter marianensis DSM 12885 | Thermaerobacter | 11 | thermaerobacter_marianensis_dsm_12885 | train_t11, rescoring_training, partial_hexamer |
| GCF_000024905.1 | Thermanaerovibrio acidaminovorans DSM 6589 | Thermanaerovibrio | 11 | thermanaerovibrio_acidaminovorans_dsm_6589 | train_t11, rescoring_training |
| GCF_048300925.1 | Thermithiobacillus tepidarius DSM 3134 | Thermithiobacillus | 11 | thermithiobacillus_tepidarius_dsm_3134 | train_t11, rescoring_training |
| GCF_000019085.1 | Thermoanaerobacter pseudethanolicus ATCC 33223 | Thermoanaerobacter | 11 | thermoanaerobacter_pseudethanolicus_atcc_33223 | train_t11, rescoring_training |
| GCF_000189775.2 | Thermoanaerobacterium xylanolyticum LX-11 | Thermoanaerobacterium | 11 | thermoanaerobacterium_xylanolyticum_lx_11 | train_t11, rescoring_training, partial_hexamer |
| GCF_000227705.2 | Thermobacillus composti KWC4 | Thermobacillus | 11 | thermobacillus_composti_kwc4 | train_t11, rescoring_training |
| GCF_000025005.1 | Thermobaculum terrenum ATCC BAA-798 | Thermobaculum | 11 | thermobaculum_terrenum_atcc_baa | train_t11, rescoring_training |
| GCF_003574835.2 | Thermobifida halotolerans strain DSM 44931 | Thermobifida | 11 | thermobifida_halotolerans | train_t11, rescoring_training |
| GCF_000092645.1 | Thermobispora bispora DSM 43833 | Thermobispora | 11 | thermobispora_bispora_dsm_43833 | train_t11, rescoring_training |
| GCF_000331995.1 | Thermoclostridium stercorarium subsp. stercorarium DSM 8532 | Thermoclostridium | 11 | thermoclostridium_stercorarium_subsp_stercorarium | train_t11, rescoring_training, partial_hexamer |
| GCF_000217795.1 | Thermodesulfatator indicus DSM 15286 | Thermodesulfatator | 11 | thermodesulfatator_indicus_dsm_15286 | train_t11, rescoring_training |
| GCF_000734015.1 | Thermodesulfobacterium commune DSM 2178 | Thermodesulfobacterium | 11 | thermodesulfobacterium_commune_dsm_2178 | train_t11, rescoring_training |
| GCF_000212395.1 | Thermodesulfobium narugense DSM 14796 | Thermodesulfobium | 11 | thermodesulfobium_narugense_dsm_14796 | train_t11, rescoring_training |
| GCF_000020985.1 | Thermodesulfovibrio yellowstonii DSM 11347 | Thermodesulfovibrio | 11 | thermodesulfovibrio_yellowstonii_dsm_11347 | train_t11, rescoring_training, partial_hexamer |
| GCF_013177315.1 | Thermoleptolyngbya sichuanensis A183 | Thermoleptolyngbya | 11 | thermoleptolyngbya_sichuanensis_a183 | train_t11, rescoring_training |
| GCF_000024385.1 | Thermomonospora curvata DSM 43183 | Thermomonospora | 11 | thermomonospora_curvata_dsm_43183 | train_t11, rescoring_training |
| GCF_000144645.1 | Thermosediminibacter oceani DSM 16646 | Thermosediminibacter | 11 | thermosediminibacter_oceani_dsm_16646 | train_t11, rescoring_training |
| GCF_000016905.1 | Thermosipho melanesiensis BI429 | Thermosipho | 11 | thermosipho_melanesiensis_bi429 | train_t11, rescoring_training |
| GCF_011207455.1 | Thermosulfuriphilus ammonigenes strain ST65 | Thermosulfuriphilus | 11 | thermosulfuriphilus_ammonigenes | train_t11, rescoring_training, partial_hexamer |
| GCF_000011345.1 | Thermosynechococcus vestitus BP-1 | Thermosynechococcus | 11 | thermosynechococcus_vestitus_bp_1 | train_t11, rescoring_training |
| GCF_000321415.2 | Thioalkalivibrio nitratireducens DSM 14787 | Thioalkalivibrio | 11 | thioalkalivibrio_nitratireducens_dsm_14787 | train_t11, rescoring_training |
| GCF_001940525.2 | Thioclava nitratireducens strain 25B10_4 | Thioclava | 11 | thioclava_nitratireducens | train_t11, threshold_tuning |

| `accession` | **organism** | **genus** | **table** | `file_stem` | **sets** |
|---|---|---|---|---|---|
| `GCF_000327045.1` | Thioflavicoccus mobilis 8321 | Thioflavicoccus | 11 | `thioflavicoccus_mobilis_8321` | train_t11, threshold_tuning, partial_hexamer |
| `GCF_004293625.1` | Thiomicrorhabdus indica strain 13-15A | Thiomicrorhabdus | 11 | `thiomicrorhabdus_indica` | train_t11, threshold_tuning |
| `GCF_000214825.1` | Thiomicrospira cyclica ALM1 | Thiomicrospira | 11 | `thiomicrospira_cyclica_alm1` | train_t11, threshold_tuning |
| `GCF_002028405.1` | Thiomonas intermedia strain ATCC 15466 | Thiomonas | 11 | `thiomonas_intermedia` | train_t11, threshold_tuning |
| `GCF_036208045.1` | Thiorhodovibrio winogradskyi strain DSM 6702 | Thiorhodovibrio | 11 | `thiorhodovibrio_winogradskyi` | train_t11, threshold_tuning |
| `GCF_025149465.1` | Thomasclavelia spiroformis DSM 1552 | Thomasclavelia | 11 | `thomasclavelia_spiroformis_dsm_1552` | train_t11, threshold_tuning, partial_hexamer |
| `GCF_000023065.1` | Tolumonas auensis DSM 9187 | Tolumonas | 11 | `tolumonas_auensis_dsm_9187` | train_t11, threshold_tuning |
| `GCF_000020385.1` | Trichlorobacter lovleyi SZ | Trichlorobacter | 11 | `trichlorobacter_lovleyi_sz` | train_t11, threshold_tuning |
| `GCF_000092425.1` | Truepera radiovictrix DSM 17093 | Truepera | 11 | `truepera_radiovictrix_dsm_17093` | train_t11, threshold_tuning |
| `GCF_000092225.1` | Tsukamurella paurometabola DSM 20162 | Tsukamurella | 11 | `tsukamurella_paurometabola_dsm_20162` | train_t11, threshold_tuning, partial_hexamer |
| `GCF_016126655.1` | Tuanshanicoccus lijuaniae strain zg-1292 | Tuanshanicoccus | 11 | `tuanshanicoccus_lijuaniae` | train_t11, threshold_tuning |
| `GCF_000266885.1` | Turneriella parva DSM 21527 | Turneriella | 11 | `turneriella_parva_dsm_21527` | train_t11, threshold_tuning |
| `GCF_007747215.1` | Urbifossiella limnaea strain ETA_A1 | Urbifossiella | 11 | `urbifossiella_limnaea` | train_t11, threshold_tuning |
| `GCF_014397115.1` | Vagococcus carniphilus strain ATCC BAA-640 | Vagococcus | 11 | `vagococcus_carniphilus` | train_t11, threshold_tuning |
| `GCF_002355335.1` | Variibacter gotjawalensis strain GJW-30 | Variibacter | 11 | `variibacter_gotjawalensis` | train_t11, threshold_tuning, partial_hexamer |
| `GCF_048305125.1` | Variovorax paradoxus NBRC 15149 | Variovorax | 11 | `variovorax_paradoxus_nbrc_15149` | validation, threshold_tuning |
| `GCF_000015565.1` | Verminephrobacter eiseniae EF01-2 | Verminephrobacter | 11 | `verminephrobacter_eiseniae_ef01_2` | validation, threshold_tuning |
| `GCF_026013645.1` | Virgibacillus natechei strain DSM 25609 | Virgibacillus | 11 | `virgibacillus_natechei` | validation, threshold_tuning |
| `GCF_022870945.1` | Vitreoscilla stercoraria strain SAG 1488-6 | Vitreoscilla | 11 | `vitreoscilla_stercoraria` | validation, threshold_tuning |
| `GCF_000092785.1` | Waddlia chondrophila WSU 86-1044 | Waddlia | 11 | `waddlia_chondrophila_wsu_86` | validation, threshold_tuning |
| `GCF_900637795.1` | Weeksella virosa strain NCTC11634 | Weeksella | 11 | `weeksella_virosa` | validation, threshold_tuning |
| `GCF_018394055.1` | Weissella ceti strain CECT 7719 | Weissella | 11 | `weissella_ceti` | validation, threshold_tuning |
| `GCF_000184345.1` | Spirochaeta thermophila DSM 6578 | Spirochaeta | 11 | `winmispira_thermophila_dsm_6578` | validation, threshold_tuning |
| `GCF_900637325.1` | Wolinella succinogenes strain NCTC11488 | Wolinella | 11 | `wolinella_succinogenes` | validation, threshold_tuning |
| `GCF_900183975.1` | Xanthomonas fragariae strain PD885 | Xanthomonas | 11 | `xanthomonas_fragariae` | validation, threshold_tuning |
| `GCF_000968195.1` | Xenorhabdus doucetiae strain FRM16 | Xenorhabdus | 11 | `xenorhabdus_doucetiae` | validation, threshold_tuning |
| `GCF_017945865.1` | Xiamenia xianingshaonis strain zg-886 | Xiamenia | 11 | `xiamenia_xianingshaonis` | validation, threshold_tuning |
| `GCF_000025925.1` | Xylanibacter ruminicola 23 | Xylanibacter | 11 | `xylanibacter_ruminicola_23` | validation, threshold_tuning |
| `GCF_013177435.1` | Xylella taiwanensis strain PLS229 | Xylella | 11 | `xylella_taiwanensis` | validation, threshold_tuning |
| `GCF_000973105.1` | Zobellia galactanivorans | Zobellia | 11 | `zobellia_galactanivorans` | validation, threshold_tuning |
| `GCF_003610015.1` | Zymobacter palmae strain IAM14233 | Zymobacter | 11 | `zymobacter_palmae` | validation, threshold_tuning |
| `GCA_003638805.1` | MAG: Candidatus Gracilibacteria bacterium isolate bin_16 NODE_1011_length_17380_cov_7.11486 | Gracilibacteria | 25 | | train_t25 |
| `GCA_003638815.1` | MAG: Candidatus Gracilibacteria bacterium isolate bin_15 NODE_10022_length_5870_cov_4.54858 | Gracilibacteria | 25 | | train_t25 |
| `GCA_010119095.1` | MAG: Candidatus Gracilibacteria bacterium isolate INTA.CYC.027 | Gracilibacteria | 25 | | train_t25 |
| `GCA_012036295.1` | MAG: Candidatus Gracilibacteria bacterium isolate CRU_1_4 NODE_10035_length_3668_cov_1.83169 | Gracilibacteria | 25 | | train_t25 |
| `GCA_013268835.1` | MAG: Candidatus Gracilibacteria bacterium isolate WB-IL-23 seq_1 | Gracilibacteria | 25 | | train_t25 |
| `GCA_016763975.1` | MAG: Candidatus Gracilibacteria bacterium isolate NORP293 CoAssembly_1029022 | Gracilibacteria | 25 | | train_t25 |
| `GCA_018061975.1` | Candidatus Gracilibacteria bacterium isolate Gw_Eff_bin_370 Gw_Eff_105694_length_3619_cov_12.252864 | Gracilibacteria | 25 | | train_t25 |
| `GCA_023230505.1` | MAG: Candidatus Gracilibacteria bacterium isolate SO_2016_LW3 bin 25 | Gracilibacteria | 25 | | train_t25 |
| `GCA_024232435.1` | MAG: Candidatus Gracilibacteria bacterium isolate Cli_19 CliG_CONTIG1072 | Gracilibacteria | 25 | | train_t25 |
| `GCA_028688895.1` | MAG: Candidatus Gracilibacteria bacterium isolate STC_129 NODE_10770_length_13113_cov_5.252734_Sandtown_C | Gracilibacteria | 25 | | train_t25 |
| `GCA_028692735.1` | MAG: Candidatus Gracilibacteria bacterium isolate STD2_196 NODE_105332_length_4009_cov_10.768161_Sandtown_D2 | Gracilibacteria | 25 | | train_t25 |
| `GCA_028704165.1` | MAG: Candidatus Gracilibacteria bacterium isolate STF1_108 NODE_100576_length_3942_cov_2.493840_Sandtown_F1 | Gracilibacteria | 25 | | train_t25 |
| `GCA_030683605.1` | MAG: Candidatus Gracilibacteria bacterium isolate C10_metabat.bin.32_sub C10_k141_108366 | Gracilibacteria | 25 | | train_t25 |
| `GCA_030949885.1` | MAG: Candidatus Gracilibacteria bacterium isolate Faavne_M6_B12 Faavne_M6_B12-contig_1009_pilon | Gracilibacteria | 25 | | train_t25 |

| `accession` | **organism** | **genus** | **table** | `file_stem` | **sets** |
| --- | --- | --- | --- | --- | --- |
| GCA_030950465.1 | MAG: Candidatus Gracilibacteria bacterium isolate GS19_ROV16_BS04-AMOR20_M0655 AMOR20_M0655_contig1 | Gracilibacteria | 25 | | train_t25 |
| GCA_036541305.1 | MAG: Candidatus Absconditabacteria bacterium isolate Bin6Zod NODE_1007_length_9120_cov_15.103806 | Absconditabacteria | 25 | | train_t25 |
| GCA_041659405.1 | MAG: Candidatus Gracilibacteria bacterium isolate SO_2017_GW1_79 NODE_413_length_235046_cov_6.641140_OW334_2017 | Gracilibacteria | 25 | | train_t25 |
| GCA_041659965.1 | MAG: Candidatus Gracilibacteria bacterium isolate SO_2017_GW1_5 NODE_3281_length_52371_cov_1.145854_OW334_2017 | Gracilibacteria | 25 | | train_t25 |
| GCA_041666465.1 | MAG: Candidatus Gracilibacteria bacterium isolate SO_2016_GW1_135 | Gracilibacteria | 25 | | train_t25 |
| GCA_041671445.1 | MAG: Candidatus Gracilibacteria bacterium isolate SO_2017_GW1_112 NODE_4745_length_39366_cov_0.889345_OW334_2017 | Gracilibacteria | 25 | | train_t25 |
| GCA_046314355.1 | MAG: Candidatus Gracilibacteria bacterium isolate 21I_056.bin.38 NODE_1_length_1619055_cov_5.072172 | Gracilibacteria | 25 | | train_t25 |
| GCA_050246795.1 | MAG: Candidatus Altimarinota bacterium isolate CA_2019_TPBF_91 NODE_217_length_380656_cov_14.436295_TPBF | Altimarinota | 25 | | train_t25 |
| GCA_050252855.1 | MAG: Candidatus Altimarinota bacterium isolate CA_2019_NHSR_34 NODE_48_length_343957_cov_11.804110_NHSR | Altimarinota | 25 | | train_t25 |
| GCA_055692645.1 | MAG: Candidatus Strigamonas methylophilicida isolate SmRSA Bin_0_1_1 | Strigamonas | 25 | | train_t25 |
| GCA_055692665.1 | MAG: Candidatus Strigamonas methylophilicida isolate SmMG cMG_D30_Bin2_c83_R1_1 | Strigamonas | 25 | | train_t25 |
| GCA_057146245.1 | MAG TPA_asm: Candidatus Altimarinota bacterium isolate MAG04906 SRR25158339_k127_2978432 | Altimarinota | 25 | | train_t25 |
| GCA_058133005.1 | MAG: Candidatus Altimarinota bacterium isolate LAHBcpr1 3G25T2_contig_111 | Altimarinota | 25 | | train_t25 |
| GCF_000179035.2 | Mycoplasma suis str. Illinois | Mycoplasma | 4 | | train_t4 |
| GCF_000195875.1 | Mycoplasmopsis pulmonis UAB CTIP | Mycoplasmopsis | 4 | | train_t4 |
| GCF_000203215.1 | Mycoplasma suis KI3806 | Mycoplasma | 4 | | train_t4 |
| GCF_000224105.1 | Mycoplasma putrefaciens KS1 | Mycoplasma | 4 | | train_t4 |
| GCF_000277795.1 | Mycoplasma wenyonii str. Massachusetts | Mycoplasma | 4 | | train_t4 |
| GCF_000286775.1 | Mycoplasmoides gallisepticum NC06_2006.080-5-2P | Mycoplasmoides | 4 | | train_t4 |
| GCF_000286815.1 | Mycoplasmoides gallisepticum NC08_2008.031-4-3P | Mycoplasmoides | 4 | | train_t4 |
| GCF_000292505.1 | Mycoplasmoides genitalium M2288 | Mycoplasmoides | 4 | | train_t4 |
| GCF_000439455.1 | Spiroplasma diminutum CUAS-1 | Spiroplasma | 4 | | train_t4 |
| GCF_000477415.1 | Mycoplasma parvum str. Indiana | Mycoplasma | 4 | | train_t4 |
| GCF_000500935.1 | Spiroplasma apis B31 | Spiroplasma | 4 | | train_t4 |
| GCF_000508245.1 | Mycoplasma ovis str. Michigan | Mycoplasma | 4 | | train_t4 |
| GCF_000517365.1 | Spiroplasma mirum ATCC 29335 | Spiroplasma | 4 | | train_t4 |
| GCF_000565175.1 | Spiroplasma culicicola AES-1 | Spiroplasma | 4 | | train_t4 |
| GCF_000565195.1 | Spiroplasma mirum ATCC 29335 strain SMCA | Spiroplasma | 4 | | train_t4 |
| GCF_000695835.1 | Mycoplasmopsis californica strain ST-6 | Mycoplasmopsis | 4 | | train_t4 |
| GCF_000829335.1 | Mycoplasmopsis californica HAZ160_1 | Mycoplasmopsis | 4 | | train_t4 |
| GCF_000875755.1 | Mycoplasma yeatsii GM274B | Mycoplasma | 4 | | train_t4 |
| GCF_000941095.1 | Ureaplasma diversum strain ATCC 49782 | Ureaplasma | 4 | | train_t4 |
| GCF_000988065.1 | Mycoplasmopsis canis strain LV | Mycoplasmopsis | 4 | | train_t4 |
| GCF_001029265.1 | Spiroplasma eriocheiris strain DSM 21848 | Spiroplasma | 4 | | train_t4 |
| GCF_001262715.1 | Spiroplasma turonicum strain Tab4c | Spiroplasma | 4 | | train_t4 |
| GCF_001267155.1 | Spiroplasma litorale strain TN-1 | Spiroplasma | 4 | | train_t4 |
| GCF_001274875.1 | Spiroplasma kunkelii CR2-3x | Spiroplasma | 4 | | train_t4 |
| GCF_001281045.1 | Spiroplasma cantharicola strain CC-1 | Spiroplasma | 4 | | train_t4 |
| GCF_001509195.1 | Mycoplasmoides pneumoniae strain S355 | Mycoplasmoides | 4 | | train_t4 |
| GCF_001513715.1 | Spiroplasma turonicum strain TAB4c | Spiroplasma | 4 | | train_t4 |
| GCF_001547975.1 | Mycoplasmopsis arginini strain HAZ145_1 isolate Mycoplasma arginini #HAZ145_1 | Mycoplasmopsis | 4 | | train_t4 |
| GCF_001553195.1 | Mycoplasmopsis canis PG 14 | Mycoplasmopsis | 4 | | train_t4 |
| GCF_001715535.1 | Spiroplasma helicoides strain TABS-2 | Spiroplasma | 4 | | train_t4 |

| `accession` | **organism** | **genus** | **table** | `file_stem` | **sets** |
|---|---|---|---|---|---|
| GCF_001886855.1 | Spiroplasma citri strain R8-A2 | Spiroplasma | 4 | | train_t4 |
| GCF_002009055.1 | Mycoplasmopsis synoviae strain 86079-7NS | Mycoplasmopsis | 4 | | train_t4 |
| GCF_002028345.1 | Spiroplasma eriocheiris CCTCC M 207170 | Spiroplasma | 4 | | train_t4 |
| GCF_002163565.1 | Spiroplasma clarkii strain CN-5 | Spiroplasma | 4 | | train_t4 |
| GCF_002205535.1 | Ureaplasma parvum strain hebnu3h05 | Ureaplasma | 4 | | train_t4 |
| GCF_002237575.1 | Spiroplasma corruscae strain EC-1 | Spiroplasma | 4 | | train_t4 |
| GCF_002356075.1 | Mycoplasmopsis bovigenitalium strain HAZ596 | Mycoplasmopsis | 4 | | train_t4 |
| GCF_002688685.1 | Mycoplasmopsis bovirhinis strain GS01 | Mycoplasmopsis | 4 | | train_t4 |
| GCF_002795265.1 | Spiroplasma clarkii strain CN-5 | Spiroplasma | 4 | | train_t4 |
| GCF_002813555.1 | Spiroplasma floricola 23-6 | Spiroplasma | 4 | | train_t4 |
| GCF_002865545.1 | Spiroplasma monobiae MQ-1 | Spiroplasma | 4 | | train_t4 |
| GCF_003285045.1 | [Mycoplasma] anseris strain ATCC 49234 | Mycoplasma | 4 | | train_t4 |
| GCF_003285065.1 | Mycoplasmopsis anatis strain NCTC 10156 | Mycoplasmopsis | 4 | | train_t4 |
| GCF_003339775.1 | Spiroplasma phoeniceum P40 | Spiroplasma | 4 | | train_t4 |
| GCF_003363775.1 | Spiroplasma alleghenense strain PLHS-1 | Spiroplasma | 4 | | train_t4 |
| GCF_003855455.1 | Mycoplasma struthionis strain 237IA | Mycoplasma | 4 | | train_t4 |
| GCF_004216495.1 | Mycoplasmopsis phocirhinis strain 852 | Mycoplasmopsis | 4 | | train_t4 |
| GCF_004379335.1 | Spiroplasma gladiatoris strain TG-1 | Spiroplasma | 4 | | train_t4 |
| GCF_006716625.1 | Ureaplasma urealyticum strain 132 | Ureaplasma | 4 | | train_t4 |
| GCF_008086545.1 | Spiroplasma chinense strain CCH | Spiroplasma | 4 | | train_t4 |
| GCF_009730595.1 | Spiroplasma tabanidicola strain TAUS-1 | Spiroplasma | 4 | | train_t4 |
| GCF_009866525.1 | Spiroplasma poulsonii strain MSRO_BK | Spiroplasma | 4 | | train_t4 |
| GCF_009936335.1 | Mycoplasmopsis felis strain Myco-2 | Mycoplasmopsis | 4 | | train_t4 |
| GCF_009944725.1 | Mycoplasmoides pneumoniae strain 11-174 | Mycoplasmoides | 4 | | train_t4 |
| GCF_010365785.1 | Spiroplasma sp. TIUS-1 | Spiroplasma | 4 | | train_t4 |
| GCF_010365805.1 | Spiroplasma sp. BIUS-1 | Spiroplasma | 4 | | train_t4 |
| GCF_010587175.1 | Spiroplasma citri strain C189 | Spiroplasma | 4 | | train_t4 |
| GCF_012934855.1 | Mycoplasma phocoenae strain C264-GEN | Mycoplasma | 4 | | train_t4 |
| GCF_012934885.1 | Mycoplasma phocoeninasale strain C264-NAS | Mycoplasma | 4 | | train_t4 |
| GCF_014068355.1 | Mycoplasma tullyi strain 56A97T | Mycoplasma | 4 | | train_t4 |
| GCF_016925555.1 | Mycoplasma tauri strain Zaradi2 | Mycoplasma | 4 | | train_t4 |
| GCF_019552405.1 | Mycoplasmopsis agalactiae strain GrTh01 | Mycoplasmopsis | 4 | | train_t4 |
| GCF_021460055.1 | Ureaplasma urealyticum strain MIN-201 | Ureaplasma | 4 | | train_t4 |
| GCF_021460135.1 | Ureaplasma parvum strain MIN-198 | Ureaplasma | 4 | | train_t4 |
| GCF_021496725.1 | Spiroplasma platyhelix PALS-1 | Spiroplasma | 4 | | train_t4 |
| GCF_022569815.1 | Spiroplasma poulsonii strain sHy | Spiroplasma | 4 | | train_t4 |
| GCF_024498215.1 | Mycoplasmopsis caviae strain G122 | Mycoplasmopsis | 4 | | train_t4 |
| GCF_024498235.1 | Mycoplasmopsis citelli strain RG-2C | Mycoplasmopsis | 4 | | train_t4 |
| GCF_024498255.1 | Mycoplasmopsis equigenitalium strain T37 | Mycoplasmopsis | 4 | | train_t4 |
| GCF_024498275.1 | Mycoplasmoides fastidiosum strain 4822 | Mycoplasmoides | 4 | | train_t4 |
| GCF_025215395.1 | Mycoplasmopsis cynos strain 18-030510-1 | Mycoplasmopsis | 4 | | train_t4 |
| GCF_027627555.1 | Mycoplasmopsis edwardii strain felid995 | Mycoplasmopsis | 4 | | train_t4 |
| GCF_033546915.1 | Mycoplasmopsis verecunda strain 107 | Mycoplasmopsis | 4 | | train_t4 |
| GCF_034646055.2 | Mycoplasmopsis felis strain 64570 | Mycoplasmopsis | 4 | | train_t4 |
| GCF_034658015.1 | Mycoplasmopsis cynos strain 78726 | Mycoplasmopsis | 4 | | train_t4 |
| GCF_036542405.1 | Mycoplasmopsis agalactiae strain HOWD44 | Mycoplasmopsis | 4 | | train_t4 |
| GCF_037482225.1 | [Mycoplasma] gypis strain B1/T1 | Mycoplasma | 4 | | train_t4 |
| GCF_037482235.1 | Mycoplasmopsis felifaucium strain Z921 | Mycoplasmopsis | 4 | | train_t4 |
| GCF_041022115.1 | Mycoplasmopsis synoviae strain WH01 | Mycoplasmopsis | 4 | | train_t4 |
| GCF_041222705.1 | Mycoplasmopsis arginini strain LGL1 | Mycoplasmopsis | 4 | | train_t4 |
| GCF_041379755.1 | Mycoplasmopsis agassizii strain 55P4 | Mycoplasmopsis | 4 | | train_t4 |
| GCF_045276885.1 | Mycoplasmopsis hyopharyngis strain H3-6B F | Mycoplasmopsis | 4 | | train_t4 |
| GCF_045276895.1 | Mycoplasmopsis lipophila strain MaBy | Mycoplasmopsis | 4 | | train_t4 |
| GCF_048069555.1 | Mycoplasmopsis meleagridis strain W24_02583 | Mycoplasmopsis | 4 | | train_t4 |
| GCF_048074515.1 | Mycoplasma sp. 654 | Mycoplasma | 4 | | train_t4 |
| GCF_048076865.1 | Mycoplasma sp. 005V | Mycoplasma | 4 | | train_t4 |
| GCF_054086365.1 | Mycoplasmopsis gallinarum strain K285 | Mycoplasmopsis | 4 | | train_t4 |
| GCF_054355835.1 | Mycoplasma sp. 48589B | Mycoplasma | 4 | | train_t4 |
| GCF_054926215.1 | Mycoplasmoides genitalium strain MGA755 | Mycoplasmoides | 4 | | train_t4 |
| GCF_056388415.1 | Mycoplasmopsis alligatoris A21JP2 strain ATCC 700619 | Mycoplasmopsis | 4 | | train_t4 |
| GCF_059729505.1 | Spiroplasma ixodetis strain sAp_S9_MS31 | Spiroplasma | 4 | | train_t4 |
| GCF_059729515.1 | Spiroplasma ixodetis strain sAp_S6_MS28 | Spiroplasma | 4 | | train_t4 |
| GCF_900476105.1 | Mycoplasmopsis edwardii strain NCTC10132 | Mycoplasmopsis | 4 | | train_t4 |

| accession | organism | genus | table | file_stem | sets |
|---|---|---|---|---|---|
| GCF_900476175.1 | Mycoplasma putrefaciens strain NCTC10155 | Mycoplasma | 4 | | train_t4 |
| GCF_900660515.1 | Mycoplasmopsis bovirhinis strain NCTC10118 | Mycoplasmopsis | 4 | | train_t4 |
| GCF_900660525.1 | Mycoplasmopsis bovigenitalium strain NCTC10122 | Mycoplasmopsis | 4 | | train_t4 |
| GCF_900660575.1 | Mycoplasmopsis pulmonis strain NCTC10139 | Mycoplasmopsis | 4 | | train_t4 |
| GCF_900660605.1 | Mycoplasmopsis glycophila strain NCTC10194 | Mycoplasmopsis | 4 | | train_t4 |
| GCF_900660645.1 | Mycoplasmopsis citelli strain NCTC10181 | Mycoplasmopsis | 4 | | train_t4 |
| GCF_900660655.1 | Mycoplasmopsis anatis strain NCTC10156 | Mycoplasmopsis | 4 | | train_t4 |
| GCF_900660665.1 | Mycoplasmopsis maculosa strain NCTC10168 | Mycoplasmopsis | 4 | | train_t4 |
| GCF_900660675.1 | Mycoplasmopsis columboralis strain NCTC10179 | Mycoplasmopsis | 4 | | train_t4 |
| GCF_900660685.1 | Mycoplasmopsis columbina strain NCTC10178 | Mycoplasmopsis | 4 | | train_t4 |
| GCF_900660695.1 | Mycoplasmopsis meleagridis strain NCTC10153 | Mycoplasmopsis | 4 | | train_t4 |
| GCF_900660705.1 | Mycoplasmopsis columbinasalis strain NCTC10184 | Mycoplasmopsis | 4 | | train_t4 |
| GCF_001441165.1 | Acidipropionibacterium acidipropionici strain CGMCC 1.2230 | Acidipropionibacterium | 11 | acidipropionibacterium_acidipropionici | development, ablation_screen |
| GCF_000021485.1 | Acidithiobacillus ferrooxidans ATCC 23270 | Acidithiobacillus | 11 | acidithiobacillus_ferrooxidans_atcc_23270 | development, ablation_screen |
| GCF_000022565.1 | Acidobacterium capsulatum ATCC 51196 | Acidobacterium | 11 | acidobacterium_capsulatum_atcc_51196 | development, ablation_screen |
| GCF_055383125.1 | Acidocella aluminiidurans strain AL46 | Acidocella | 11 | acidocella_aluminiidurans | development, ablation_screen |
| GCF_000017245.1 | Actinobacillus succinogenes 130Z | Actinobacillus | 11 | actinobacillus_succinogenes_130z | development, ablation_screen |
| GCF_002057455.1 | [Actinomadura] parvosata subsp. kistnae strain ATCC 55076 | Actinomadura | 11 | actinomadura_parvosata_subsp_kistnae | development, ablation_screen |
| GCF_000521505.1 | Advenella mimigardefordensis DPN7 | Advenella | 11 | advenella_mimigardefordensis_dpn7 | development, ablation_screen |
| GCF_002201795.1 | Alkalitalea saponilacus strain SC/BZ-SP2 | Alkalitalea | 11 | alkalitalea_saponilacus | development, ablation_screen |
| GCF_046603725.1 | Amycolatopsis bartoniae strain DSM 45807 | Amycolatopsis | 11 | amycolatopsis_bartoniae | development, ablation_screen |
| GCF_017894365.1 | Aromatoleum bremense strain PbN1 | Aromatoleum | 11 | aromatoleum_bremense | development, ablation_screen |
| GCF_007752135.1 | Aureliella helgolandensis strain Q31a | Aureliella | 11 | aureliella_helgolandensis | development, ablation_screen |
| GCF_000092845.1 | Brachyspira murdochii DSM 12563 | Brachyspira | 11 | brachyspira_murdochii_dsm_12563 | development, ablation_screen |
| GCF_001017435.1 | Caldimonas brevitalea strain DSM 7029 | Caldimonas | 11 | caldimonas_brevitalea | development, ablation_screen |
| GCF_900637305.1 | Cardiobacterium hominis strain NCTC10426 | Cardiobacterium | 11 | cardiobacterium_hominis | development, ablation_screen |
| GCF_025148785.1 | Catenibacterium mitsuokai strain DSM 15897 | Catenibacterium | 11 | catenibacterium_mitsuokai | development, ablation_screen |
| GCF_008705175.1 | Clostridium diolis strain DSM 15410 | Clostridium | 11 | clostridium_diolis | development, ablation_screen |
| GCF_012317185.1 | [Clostridium] innocuum strain ATCC 14501 | Clostridium | 11 | clostridium_innocuum | development, ablation_screen |
| GCF_001720485.1 | Cobetia marina strain JCM 21022 | Cobetia | 11 | cobetia_marina | development, ablation_screen |
| GCF_003606365.2 | Companilactobacillus zhachilii strain HBUAS52074 | Companilactobacillus | 11 | companilactobacillus_zhachilii | development, ablation_screen |
| GCF_000020945.1 | Coprothermobacter proteolyticus DSM 5265 | Coprothermobacter | 11 | coprothermobacter_proteolyticus_dsm_5265 | development, ablation_screen |
| GCF_002305895.1 | Corallococcus macrosporus DSM 14697 | Corallococcus | 11 | corallococcus_macrosporus_dsm_14697 | development, ablation_screen |
| GCF_000014145.1 | Cytophaga hutchinsonii ATCC 33406 | Cytophaga | 11 | cytophaga_hutchinsonii_atcc_33406 | development, ablation_screen |
| GCF_000010985.1 | Deferribacter desulfuricans SSM1 | Deferribacter | 11 | deferribacter_desulfuricans_ssm1 | development, ablation_screen |
| GCF_002224645.1 | Dehalobacterium formicoaceticum strain DMC | Dehalobacterium | 11 | dehalobacterium_formicoaceticum | development, ablation_screen |
| GCF_005377625.1 | Desulfoglaeba alkanexedens ALDC | Desulfoglaeba | 11 | desulfoglaeba_alkanexedens_aldc | development, ablation_screen |
| GCF_009688985.1 | Desulfosarcina ovata subsp. sediminis strain 28bB2T | Desulfosarcina | 11 | desulfosarcina_ovata_subsp_sediminis | development, ablation_screen |
| GCF_000092205.1 | Desulfurivibrio alkaliphilus AHT 2 | Desulfurivibrio | 11 | desulfurivibrio_alkaliphilus_aht_2 | development, ablation_screen |
| GCF_000018145.1 | Dinoroseobacter shibae DFL 12 = DSM 16493 | Dinoroseobacter | 11 | dinoroseobacter_shibae_dfl_12 | development, ablation_screen |
| GCF_034479515.1 | Duganella zoogloeoides strain ATCC 25935 | Duganella | 11 | duganella_zoogloeoides | development, ablation_screen |
| GCF_021495345.1 | Ectopseudomonas hydrolytica strain DSWY01 | Ectopseudomonas | 11 | ectopseudomonas_hydrolytica | development, ablation_screen |
| GCF_000697965.2 | Ensifer adhaerens strain Casida A | Ensifer | 11 | ensifer_adhaerens | development, ablation_screen |
| GCF_003931795.1 | Erysipelothrix piscisicarius strain 15TAL0474 | Erysipelothrix | 11 | erysipelothrix_piscisicarius | development, ablation_screen |
| GCF_016026575.1 | Fannyhessea vaginae strain FDAARGOS_934 | Fannyhessea | 11 | fannyhessea_vaginae | development, ablation_screen |
| GCF_001553955.1 | Faucicola osloensis strain CCUG 350 | Faucicola | 11 | faucicola_osloensis | development, ablation_screen |
| GCF_000724625.1 | Fimbriimonas ginsengisoli Gsoil 348 | Fimbriimonas | 11 | fimbriimonas_ginsengisoli_gsoil_348 | development, ablation_screen |
| GCF_010508875.1 | Flavonifractor plautii strain JCM 32125 | Flavonifractor | 11 | flavonifractor_plautii | development, ablation_screen |
| GCF_000242255.2 | Frateuria aurantia DSM 6220 | Frateuria | 11 | frateuria_aurantia_dsm_6220 | development, ablation_screen |
| GCF_001983935.1 | Fuerstiella marisgermanici strain NH11 | Fuerstiella | 11 | fuerstiella_marisgermanici | development, ablation_screen |
| GCF_018798885.1 | Gemmobacter fulvus strain con5 | Gemmobacter | 11 | gemmobacter_fulvus | development, ablation_screen |
| GCF_000284515.1 | Halobacillus halophilus DSM 2266 | Halobacillus | 11 | halobacillus_halophilus_dsm_2266 | development, ablation_screen |
| GCF_900660745.1 | Haploplasma axanthum strain NCTC10138 | Haploplasma | 11 | haploplasma_axanthum | development |
| GCF_000019165.1 | Heliomicrobium modesticaldum Ice1 | Heliomicrobium | 11 | heliomicrobium_modesticaldum_ice1 | development |
| GCF_000013025.1 | Hyphomonas neptunium ATCC 15444 | Hyphomonas | 11 | hyphomonas_neptunium_atcc_15444 | development |

| `accession` | **organism** | **genus** | **table** | `file_stem` | **sets** |
|---|---|---|---|---|---|
| GCF_000146185.1 | Lachnospira eligens ATCC 27750 | Lachnospira | 11 | lachnospira_eligens_atcc_27750 | development |
| GCF_000511355.1 | Leisingera methylohalidivorans DSM 14336 | Leisingera | 11 | leisingera_methylohalidivorans_dsm_14336 | development |
| GCF_036323495.1 | Limnobacter thiooxidans strain CS-K2 | Limnobacter | 11 | limnobacter_thiooxidans | development |
| GCF_042926695.1 | Lonepinella koalarum strain ACM3666 | Lonepinella | 11 | lonepinella_koalarum | development |
| GCF_000224005.2 | Marichromatium purpuratum 984 | Marichromatium | 11 | marichromatium_purpuratum_984 | development |
| GCF_000284615.1 | Marinobacter nauticus ATCC 49840 | Marinobacter | 11 | marinobacter_nauticus_atcc_49840 | development |
| GCF_002043005.1 | Martelella mediterranea DSM 17316 strain MACL11 | Martelella | 11 | martelella_mediterranea_dsm_17316 | development |
| GCF_025148285.1 | Marvinbryantia formatexigens DSM 14469 | Marvinbryantia | 11 | marvinbryantia_formatexigens_dsm_14469 | development |
| GCF_013170785.1 | Mesorhizobium jarvisii strain ATCC 33669 | Mesorhizobium | 11 | mesorhizobium_jarvisii | development |
| GCF_038024855.1 | Methylocella tundrae strain T4 | Methylocella | 11 | methylocella_tundrae | development |
| GCF_023517775.1 | Mixta hanseatica isolate X22927 | Mixta | 11 | mixta_hanseatica | development |
| GCF_002005465.1 | Neoasaia chiangmaiensis strain NBRC 101099 | Neoasaia | 11 | neoasaia_chiangmaiensis | development |
| GCF_000186245.1 | Nitratifractor salsuginis DSM 16511 | Nitratifractor | 11 | nitratifractor_salsuginis_dsm_16511 | development |
| GCF_019357495.1 | Nosocomiicoccus ampullae strain DSM 19163 | Nosocomiicoccus | 11 | nosocomiicoccus_ampullae | development |
| GCF_000011245.1 | Oceanobacillus iheyensis HTE831 | Oceanobacillus | 11 | oceanobacillus_iheyensis_hte831 | development |
| GCF_000265465.1 | Ornithobacterium rhinotracheale DSM 15997 | Ornithobacterium | 11 | ornithobacterium_rhinotracheale_dsm_15997 | development |
| GCF_000317105.1 | Oscillatoria acuminata PCC 6304 | Oscillatoria | 11 | oxynema_acuminatum_pcc_6304 | development |
| GCF_000009985.1 | Paramagnetospirillum magneticum AMB-1 | Paramagnetospirillum | 11 | paramagnetospirillum_magneticum_amb_1 | development |
| GCF_000208385.1 | Parasphaerochaeta coccoides DSM 17374 | Parasphaerochaeta | 11 | parasphaerochaeta_coccoides_dsm_17374 | development |
| GCF_006385135.1 | Paremcibacter congregatus strain ZYLT | Paremcibacter | 11 | paremcibacter_congregatus | development |
| GCF_040026395.1 | Pedobacter lusitanus strain NL19 | Pedobacter | 11 | pedobacter_lusitanus | development |
| GCF_000015045.1 | Pelobacter propionicus DSM 2379 | Pelobacter | 11 | pelobacter_propionicus_dsm_2379 | development |
| GCF_016726485.1 | Peptoniphilus harei strain FDAARGOS_1136 | Peptoniphilus | 11 | peptoniphilus_harei | development |
| GCF_000190575.1 | Phocaeicola salanitronis DSM 18170 | Phocaeicola | 11 | phocaeicola_salanitronis_dsm_18170 | development |
| GCF_000284115.1 | Phycisphaera mikurensis NBRC 102666 | Phycisphaera | 11 | phycisphaera_mikurensis_nbrc_102666 | development |
| GCF_006094495.1 | Priestia megaterium NBRC 15308 = ATCC 14581 | Priestia | 11 | priestia_megaterium_nbrc_15308 | development |
| GCF_028869115.1 | Pseudemcibacter aquimaris strain Y4 | Pseudemcibacter | 11 | pseudemcibacter_aquimaris | development |
| GCF_003568825.1 | Pseudoalteromonas tunicata strain D2 | Pseudoalteromonas | 11 | pseudoalteromonas_tunicata | development |
| GCF_050038885.1 | Myxococcus sp. Y35 | Myxococcus | 11 | pseudomyxococcus_flavus | development |
| GCF_000015285.1 | Psychromonas ingrahamii 37 | Psychromonas | 11 | psychromonas_ingrahamii_37 | development |
| GCF_000215705.1 | Ramlibacter tataouinensis TTB310 | Ramlibacter | 11 | ramlibacter_tataouinensis_ttb310 | development |
| GCF_003240565.2 | Rhizobium tumorigenes strain 1078 | Rhizobium | 11 | rhizobium_tumorigenes | development |
| GCF_008000995.1 | Ruania zhangjianzhongii strain HY168 | Ruania | 11 | ruania_zhangjianzhongii | development |
| GCF_000018025.1 | Shewanella sediminis HAW-EB3 | Shewanella | 11 | shewanella_sediminis_haw_eb3 | development |
| GCF_000941055.1 | Siansivirga zeaxanthinifaciens CC-SAMT-1 | Siansivirga | 11 | siansivirga_zeaxanthinifaciens_cc_samt | development |
| GCF_000010665.1 | Solidesulfovibrio magneticus RS-1 | Solidesulfovibrio | 11 | solidesulfovibrio_magneticus_rs_1 | development |
| GCF_000317575.1 | Stanieria cyanosphaera PCC 7437 | Stanieria | 11 | stanieria_cyanosphaera_pcc_7437 | development |
| GCF_000237305.1 | Streptantibioticus cattleyicolor NRRL 8057 = DSM 46488 | Streptantibioticus | 11 | streptantibioticus_cattleyicolor_nrrl_8057 | development |
| GCF_000024565.1 | Streptobacillus moniliformis DSM 12112 | Streptobacillus | 11 | streptobacillus_moniliformis_dsm_12112 | development |
| GCF_000024865.1 | Streptosporangium roseum DSM 43021 | Streptosporangium | 11 | streptosporangium_roseum_dsm_43021 | development |
| GCF_040790665.1 | Sulfitobacter pontiacus strain DSM 10014 | Sulfitobacter | 11 | sulfitobacter_pontiacus | development |
| GCF_016724805.1 | Sutterella wadsworthensis strain FDAARGOS_1159 | Sutterella | 11 | sutterella_wadsworthensis | development |
| GCF_000012885.1 | Syntrophotalea carbinolica DSM 2380 | Syntrophotalea | 11 | syntrophotalea_carbinolica_dsm_2380 | development |
| GCF_018398935.1 | Telmatocola sphagniphila strain SP2T | Telmatocola | 11 | telmatocola_sphagniphila | development |
| GCF_000021685.1 | Thermomicrobium roseum DSM 5159 | Thermomicrobium | 11 | thermomicrobium_roseum_dsm_5159 | development |
| GCF_012317585.1 | Thermosulfurimonas marina strain SU872 | Thermosulfurimonas | 11 | thermosulfurimonas_marina | development |
| GCF_000185805.1 | Thermovibrio ammonificans HB-1 | Thermovibrio | 11 | thermovibrio_ammonificans_hb_1 | development |
| GCF_000227745.2 | Thiocystis violascens DSM 198 | Thiocystis | 11 | thiocystis_violascens_dsm_198 | development |
| GCF_034424545.1 | Trinickia caryophylli strain HAMBI_2159 | Trinickia | 11 | trinickia_caryophylli | development |
| GCF_013046825.1 | Turicibacter sanguinis strain MOL361 | Turicibacter | 11 | turicibacter_sanguinis | development |
| GCF_900637515.1 | Veillonella dispar strain NCTC11831 | Veillonella | 11 | veillonella_dispar | development |

| accession | organism | genus | table | file_stem | sets |
|---|---|---|---|---|---|
| GCF_000172155.1 | Verrucomicrobium spinosum DSM 4136 = JCM 18804 strain DSM 4136 | Verrucomicrobium | 11 | verrucomicrobium_spinosum_dsm_4136 | development |
| GCF_034479615.1 | Vreelandella neptunia strain ATCC BAA-805 | Vreelandella | 11 | vreelandella_neptunia | development |
| GCF_001187785.1 | Wenzhouxiangella marina strain KCTC 42284 | Wenzhouxiangella | 11 | wenzhouxiangella_marina | development |
| GCF_000024965.1 | Xylanimonas cellulosilytica DSM 15894 | Xylanimonas | 11 | xylanimonas_cellulosilytica_dsm_15894 | development |
| GCF_000092025.1 | Agrobacterium fabrum str. C58 | Agrobacterium | 11 | agrobacterium_fabrum_c58 | genus_disjoint_test |
| GCF_000011805.1 | Aliivibrio fischeri ES114 | Aliivibrio | 11 | aliivibrio_fischeri_es114 | genus_disjoint_test |
| GCF_000196495.1 | Aliivibrio salmonicida LFI1238 | Aliivibrio | 11 | aliivibrio_salmonicida_lfi1238 | genus_disjoint_test |
| GCF_000016285.1 | Allorhizobium ampelinum S4 | Allorhizobium | 11 | allorhizobium_ampelinum_s4 | genus_disjoint_test |
| GCF_055386615.1 | Azotobacter vinelandii | Azotobacter | 11 | azotobacter_vinelandii | genus_disjoint_test |
| GCF_000959545.1 | Burkholderia ambifaria AMMD | Burkholderia | 11 | burkholderia_ambifaria_ammd | genus_disjoint_test |
| GCF_000012945.1 | Burkholderia lata | Burkholderia | 11 | burkholderia_lata | genus_disjoint_test |
| GCF_000012365.1 | Burkholderia thailandensis E264 | Burkholderia | 11 | burkholderia_thailandensis_e264 | genus_disjoint_test |
| GCF_000017585.1 | Campylobacter hominis ATCC BAA-381 | Campylobacter | 11 | campylobacter_hominis_atcc_baa | genus_disjoint_test |
| GCF_000009085.1 | Campylobacter jejuni subsp. jejuni NCTC 11168 = ATCC 700819 | Campylobacter | 11 | campylobacter_jejuni_jejuni_nctc | genus_disjoint_test |
| GCF_000022005.1 | Caulobacter vibrioides NA1000 | Caulobacter | 11 | caulobacter_vibrioides_na1000 | genus_disjoint_test |
| GCF_000007605.1 | Chlamydia caviae GPIC | Chlamydia | 11 | chlamydia_caviae_gpic | genus_disjoint_test |
| GCF_000009945.1 | Chlamydia felis Fe/C-56 | Chlamydia | 11 | chlamydia_felis_fe_c | genus_disjoint_test |
| GCF_000006685.1 | Chlamydia muridarum str. Nigg | Chlamydia | 11 | chlamydia_muridarum_nigg | genus_disjoint_test |
| GCF_000007205.1 | Chlamydia pneumoniae TW-183 | Chlamydia | 11 | chlamydia_pneumoniae_tw_183 | genus_disjoint_test |
| GCF_000008725.1 | Chlamydia trachomatis D/UW-3/CX | Chlamydia | 11 | chlamydia_trachomatis_d_uw | genus_disjoint_test |
| GCF_018885085.1 | Clostridioides difficile | Clostridioides | 11 | clostridioides_difficile | genus_disjoint_test |
| GCF_000012325.1 | Colwellia psychrerythraea 34H | Colwellia | 11 | colwellia_psychrerythraea_34h | genus_disjoint_test |
| GCF_000007765.2 | Coxiella burnetii RSA 493 | Coxiella | 11 | coxiella_burnetii_rsa_493 | genus_disjoint_test |
| GCF_000020685.1 | Deinococcus deserti VCD115 | Deinococcus | 11 | deinococcus_deserti_vcd115 | genus_disjoint_test |
| GCF_000196275.1 | Deinococcus geothermalis DSM 11300 | Deinococcus | 11 | deinococcus_geothermalis_dsm_11300 | genus_disjoint_test |
| GCF_020546685.1 | Deinococcus radiodurans R1 = ATCC 13939 = DSM 20539 | Deinococcus | 11 | deinococcus_radiodurans_r1_atcc | genus_disjoint_test |
| GCF_000021905.1 | Desulfatibacillum aliphaticivorans | Desulfatibacillum | 11 | desulfatibacillum_aliphaticivorans | genus_disjoint_test |
| GCF_000015345.1 | Dichelobacter nodosus VCS1703A | Dichelobacter | 11 | dichelobacter_nodosus_vcs1703a | genus_disjoint_test |
| GCF_000005845.2 | Escherichia coli str. K-12 substr. MG1655 | Escherichia | 11 | escherichia_coli_k_12 | genus_disjoint_test, ecoli_reference |
| GCF_000008865.2 | Escherichia coli O157:H7 str. Sakai | Escherichia | 11 | escherichia_coli_o157_h7 | genus_disjoint_test |
| GCF_000723205.1 | Formosa agariphila KMM 3901 | Formosa | 11 | formosa_agariphila_kmm_3901 | genus_disjoint_test |
| GCF_000021825.1 | Gloeothece citriformis PCC 7424 | Gloeothece | 11 | gloeothece_citriformis_pcc_7424 | genus_disjoint_test |
| GCF_020736045.1 | Haemophilus influenzae | Haemophilus | 11 | haemophilus_influenzae | genus_disjoint_test |
| GCF_000020485.1 | Halothermothrix orenii H 168 | Halothermothrix | 11 | halothermothrix_orenii_h_168 | genus_disjoint_test |
| GCF_000009305.1 | Helicobacter acinonychis str. Sheeba | Helicobacter | 11 | helicobacter_acinonychis_sheeba | genus_disjoint_test |
| GCF_000007905.1 | Helicobacter hepaticus ATCC 51449 | Helicobacter | 11 | helicobacter_hepaticus_atcc_51449 | genus_disjoint_test |
| GCF_025998455.1 | Helicobacter pylori | Helicobacter | 11 | helicobacter_pylori | genus_disjoint_test |
| GCF_000019405.1 | Histophilus somni 2336 | Histophilus | 11 | histophilus_somni_2336 | genus_disjoint_test |
| GCF_001941585.1 | Legionella pneumophila | Legionella | 11 | legionella_pneumophila | genus_disjoint_test |
| GCF_002142475.1 | Leptolyngbya boryana IAM M-101 | Leptolyngbya | 11 | leptolyngbya_boryana_iam_m | genus_disjoint_test |
| GCF_000019785.1 | Leptothrix cholodnii SP-6 | Leptothrix | 11 | leptothrix_cholodnii_6 | genus_disjoint_test |
| GCF_000196035.1 | Listeria monocytogenes EGD-e | Listeria | 11 | listeria_monocytogenes_egd_e | genus_disjoint_test |
| GCF_000014865.1 | Magnetococcus marinus MC-1 | Magnetococcus | 11 | magnetococcus_marinus_mc_1 | genus_disjoint_test |
| GCF_016864595.1 | Martinezella rhizogenes | Martinezella | 11 | martinezella_rhizogenes | genus_disjoint_test |
| GCF_000008325.1 | Methylococcus capsulatus str. Bath | Methylococcus | 11 | methylococcus_capsulatus_bath | genus_disjoint_test |
| GCF_022175585.2 | Mycobacterium avium subsp. hominissuis | Mycobacterium | 11 | mycobacterium_avium_hominissuis | genus_disjoint_test |
| GCF_000195955.2 | Mycobacterium tuberculosis H37Rv | Mycobacterium | 11 | mycobacterium_tuberculosis_h37rv | genus_disjoint_test |
| GCF_013030075.1 | Neisseria gonorrhoeae | Neisseria | 11 | neisseria_gonorrhoeae | genus_disjoint_test |
| GCF_022869645.1 | Neisseria meningitidis | Neisseria | 11 | neisseria_meningitidis | genus_disjoint_test |
| GCF_000015485.1 | Nitratidesulfovibrio vulgaris DP4 | Nitratidesulfovibrio | 11 | nitratidesulfovibrio_vulgaris_dp4 | genus_disjoint_test |
| GCF_000020025.1 | Nostoc punctiforme PCC 73102 | Nostoc | 11 | nostoc_punctiforme_pcc_73102 | genus_disjoint_test |
| GCF_000012665.1 | Oleidesulfovibrio alaskensis G20 | Oleidesulfovibrio | 11 | oleidesulfovibrio_alaskensis_g20 | genus_disjoint_test |
| GCF_000014505.1 | Pediococcus pentosaceus ATCC 25745 | Pediococcus | 11 | pediococcus_pentosaceus_atcc_25745 | genus_disjoint_test |
| GCF_000015665.1 | Prochlorococcus marinus str. MIT 9515 | Prochlorococcus | 11 | prochlorococcus_marinus_mit_9515 | genus_disjoint_test |
| GCF_000069965.1 | Proteus mirabilis HI4320 | Proteus | 11 | proteus_mirabilis_hi4320 | genus_disjoint_test |
| GCF_000006765.1 | Pseudomonas aeruginosa PAO1 | Pseudomonas | 11 | pseudomonas_aeruginosa_pao1 | genus_disjoint_test |
| GCF_000026105.1 | Pseudomonas entomophila L48 | Pseudomonas | 11 | pseudomonas_entomophila_l48 | genus_disjoint_test |
| GCF_900215245.1 | Pseudomonas fluorescens | Pseudomonas | 11 | pseudomonas_fluorescens | genus_disjoint_test |
| GCF_900560965.1 | Pseudomonas protegens CHA0 | Pseudomonas | 11 | pseudomonas_protegens_cha0 | genus_disjoint_test |
| GCF_000412675.1 | Pseudomonas putida NBRC 14164 | Pseudomonas | 11 | pseudomonas_putida_nbrc_14164 | genus_disjoint_test |
| GCF_000007805.1 | Pseudomonas syringae pv. tomato str. DC3000 | Pseudomonas | 11 | pseudomonas_syringae_tomato_dc3000 | genus_disjoint_test |

| accession | organism | genus | table | file_stem | sets |
|---|---|---|---|---|---|
| GCF_000021865.1 | Rhodobacter capsulatus SB 1003 | Rhodobacter | 11 | rhodobacter_capsulatus_sb_1003 | genus_disjoint_test |
| GCF_016584445.1 | Rhodopseudomonas palustris | Rhodopseudomonas | 11 | rhodopseudomonas_palustris | genus_disjoint_test |
| GCF_000018205.1 | Rickettsia akari str. Hartford | Rickettsia | 11 | rickettsia_akari_hartford | genus_disjoint_test |
| GCF_000012385.1 | Rickettsia bellii RML369-C | Rickettsia | 11 | rickettsia_bellii_rml369_c | genus_disjoint_test |
| GCF_000007025.1 | Rickettsia conorii str. Malish 7 | Rickettsia | 11 | rickettsia_conorii_malish_7 | genus_disjoint_test |
| GCF_000018225.1 | Rickettsia rickettsii str. ’Sheila Smith’ | Rickettsia | 11 | rickettsia_rickettsii_sheila_smith | genus_disjoint_test |
| GCF_000008045.1 | Rickettsia typhi str. Wilmington | Rickettsia | 11 | rickettsia_typhi_wilmington | genus_disjoint_test |
| GCF_000017805.1 | Roseiflexus castenholzii DSM 13941 | Roseiflexus | 11 | roseiflexus_castenholzii_dsm_13941 | genus_disjoint_test |
| GCF_019448335.1 | Rubrobacter xylanophilus DSM 9941 | Rubrobacter | 11 | rubrobacter_xylanophilus_dsm_9941 | genus_disjoint_test |
| GCF_000006945.2 | Salmonella enterica subsp. enterica serovar Typhimurium str. LT2 | Salmonella | 11 | salmonella_enterica_enterica_typhimurium | genus_disjoint_test |
| GCF_037023865.1 | Sinorhizobium meliloti | Sinorhizobium | 11 | sinorhizobium_meliloti | genus_disjoint_test |
| GCF_000067165.1 | Sorangium cellulosum So ce56 | Sorangium | 11 | sorangium_cellulosum_so_ce56 | genus_disjoint_test |
| GCF_000013425.1 | Staphylococcus aureus subsp. aureus NCTC 8325 | Staphylococcus | 11 | staphylococcus_aureus_aureus_nctc | genus_disjoint_test |
| GCF_006094375.1 | Staphylococcus epidermidis | Staphylococcus | 11 | staphylococcus_epidermidis | genus_disjoint_test |
| GCF_006094395.1 | Staphylococcus haemolyticus | Staphylococcus | 11 | staphylococcus_haemolyticus | genus_disjoint_test |
| GCF_000010125.1 | Staphylococcus saprophyticus subsp. saprophyticus ATCC 15305 = NCTC 7292 | Staphylococcus | 11 | staphylococcus_saprophyticus_saprophyticus_atcc | genus_disjoint_test |
| GCF_900458755.1 | Staphylococcus xylosus | Staphylococcus | 11 | staphylococcus_xylosus | genus_disjoint_test |
| GCF_000397185.1 | Strawberry lethal yellows phytoplasma (CPA) str. NZSb11 | Strawberry | 11 | strawberry_lethal_yellows_phytoplasma | genus_disjoint_test |
| GCF_949788565.1 | Streptococcus agalactiae | Streptococcus | 11 | streptococcus_agalactiae | genus_disjoint_test |
| GCF_019046945.1 | Streptococcus gordonii | Streptococcus | 11 | streptococcus_gordonii | genus_disjoint_test |
| GCF_001457635.1 | Streptococcus pneumoniae | Streptococcus | 11 | streptococcus_pneumoniae | genus_disjoint_test |
| GCF_900475035.1 | Streptococcus pyogenes | Streptococcus | 11 | streptococcus_pyogenes | genus_disjoint_test |
| GCF_903886475.1 | Streptococcus thermophilus | Streptococcus | 11 | streptococcus_thermophilus | genus_disjoint_test |
| GCF_000230655.2 | Thermotoga maritima MSB8 | Thermotoga | 11 | thermotoga_maritima_msb8 | genus_disjoint_test |
| GCF_000018945.1 | Thermotoga neapolitana DSM 4359 | Thermotoga | 11 | thermotoga_neapolitana_dsm_4359 | genus_disjoint_test |
| GCF_000016785.1 | Thermotoga petrophila RKU-1 | Thermotoga | 11 | thermotoga_petrophila_rku_1 | genus_disjoint_test |
| GCF_001399775.1 | Thermus aquaticus Y51MC23 | Thermus | 11 | thermus_aquaticus_y51mc23 | genus_disjoint_test |
| GCF_000091545.1 | Thermus thermophilus HB8 | Thermus | 11 | thermus_thermophilus_hb8 | genus_disjoint_test |
| GCF_000008185.1 | Treponema denticola ATCC 35405 | Treponema | 11 | treponema_denticola_atcc_35405 | genus_disjoint_test |
| GCF_000410535.2 | Treponema pallidum subsp. pallidum str. Nichols | Treponema | 11 | treponema_pallidum_pallidum_nichols | genus_disjoint_test |
| GCF_000014265.1 | Trichodesmium erythraeum IMS101 | Trichodesmium | 11 | trichodesmium_erythraeum_ims101 | genus_disjoint_test |
| GCF_009856605.1 | Trichormus variabilis 0441 | Trichormus | 11 | trichormus_variabilis_0441 | genus_disjoint_test |
| GCF_000196075.1 | Tropheryma whipplei TW08/27 | Tropheryma | 11 | tropheryma_whipplei_tw08_27 | genus_disjoint_test |
| GCF_023650915.1 | Vibrio alginolyticus | Vibrio | 11 | vibrio_alginolyticus | genus_disjoint_test |
| GCF_003390515.1 | Vibrio anguillarum | Vibrio | 11 | vibrio_anguillarum | genus_disjoint_test |
| GCF_008369605.1 | Vibrio cholerae | Vibrio | 11 | vibrio_cholerae | genus_disjoint_test |
| GCF_000196095.1 | Vibrio parahaemolyticus RIMD 2210633 | Vibrio | 11 | vibrio_parahaemolyticus_rimd_2210633 | genus_disjoint_test |
| GCF_000073005.1 | Wolbachia endosymbiont of Culex quinquefasciatus Pel | Wolbachia | 11 | wolbachia_endosymbiont_of_culex | genus_disjoint_test |
| GCF_947533255.1 | Wolbachia endosymbiont of Drosophila melanogaster | Wolbachia | 11 | wolbachia_endosymbiont_of_drosophila | genus_disjoint_test |
| GCF_000008385.1 | Wolbachia endosymbiont strain TRS of Brugia malayi | Wolbachia | 11 | wolbachia_endosymbiont_strain_trs | genus_disjoint_test |
| GCF_043193975.1 | Xanthobacter versatilis | Xanthobacter | 11 | xanthobacter_versatilis | genus_disjoint_test |
| GCF_000253175.1 | Yersinia enterocolitica subsp. palearctica Y11 | Yersinia | 11 | yersinia_enterocolitica_palearctica_y11 | genus_disjoint_test |
| GCF_000009065.1 | Yersinia pestis CO92 | Yersinia | 11 | yersinia_pestis_co92 | genus_disjoint_test |
| GCF_000750555.1 | Escherichia coli BW25113 | Escherichia | 11 | | ecoli_reference |
| GCF_000213215.1 | Acidianus hospitalis W1 | Acidianus | 11 | acidianus_gcf_000213215_1 | archaea |
| GCF_000144915.1 | Acidilobus saccharovorans 345-15 | Acidilobus | 11 | acidilobus_gcf_000144915_1 | archaea |
| GCF_000591035.1 | Aeropyrum camini SY1 = JCM 12091 | Aeropyrum | 11 | aeropyrum_gcf_000591035_1 | archaea |
| GCF_000194625.1 | Archaeoglobus veneficus SNP6 | Archaeoglobus | 11 | archaeoglobus_gcf_000194625_1 | archaea |
| GCF_000317795.1 | Caldisphaera lagunensis DSM 15908 | Caldisphaera | 11 | caldisphaera_gcf_000317795_1 | archaea |
| GCF_000018305.1 | Caldivirga maquilingensis IC-167 | Caldivirga | 11 | caldivirga_gcf_000018305_1 | archaea |
| GCF_055389385.1 | Caldococcus noboribetus | Caldococcus | 11 | caldococcus_gcf_055389385_1 | archaea |
| GCF_056175085.1 | Candidatus Aciduliprofundum sp. HYA1 | Aciduliprofundum | 11 | candidatus_aciduliprofundum_gcf_056175085_1 | archaea |
| GCF_000019605.1 | Candidatus Korarchaeum cryptofilum OPF8 | Korarchaeum | 11 | candidatus_korarchaeum_gcf_000019605_1 | archaea |

| accession | organism | genus | table | file_stem | sets |
| --- | --- | --- | --- | --- | --- |
| GCF_025839675.1 | Candidatus Lokiarchaeum ossiferum | Lokiarchaeum | 11 | candidatus_lokiarchaeum_gcf_025839675_1 | archaea |
| GCF_002214165.1 | Candidatus Mancarchaeum acidiphilum | Mancarchaeum | 11 | candidatus_mancarchaeum_gcf_002214165_1 | archaea |
| GCF_059995185.1 | Candidatus Methanoglobus nevadensis | Methanoglobus | 11 | candidatus_methanoglobus_gcf_059995185_1 | archaea |
| GCF_020885915.1 | Candidatus Methanoliparum sp. LAM-1 | Methanoliparum | 11 | candidatus_methanoliparum_gcf_020885915_1 | archaea |
| GCF_000800805.1 | Candidatus Methanoplasma termitum | Methanoplasma | 11 | candidatus_methanoplasma_gcf_000800805_1 | archaea |
| GCF_016806735.1 | Candidatus Micrarchaeum sp. | Micrarchaeum | 11 | candidatus_micrarchaeum_gcf_016806735_1 | archaea |
| GCF_009617975.1 | Candidatus Nanohalobium constans | Nanohalobium | 11 | candidatus_nanohalobium_gcf_009617975_1 | archaea |
| GCF_029207735.1 | Candidatus Nanohalococcus occultus | Nanohalococcus | 11 | candidatus_nanohalococcus_gcf_029207735_1 | archaea |
| GCF_029232205.1 | Candidatus Nanohalovita haloferacivicina | Nanohalovita | 11 | candidatus_nanohalovita_gcf_029232205_1 | archaea |
| GCF_047555085.1 | Candidatus Nanosalina sp. VS9-1 | Nanosalina | 11 | candidatus_nanosalina_gcf_047555085_1 | archaea |
| GCF_002906215.1 | Candidatus Nitrosocaldus islandicus | Nitrosocaldus | 11 | candidatus_nitrosocaldus_gcf_002906215_1 | archaea |
| GCF_900696045.1 | Candidatus Nitrosocosmicus franklandianus | Nitrosocosmicus | 11 | candidatus_nitrosocosmicus_gcf_900696045_1 | archaea |
| GCF_002156965.1 | Candidatus Nitrosomarinus catalinensis | Nitrosomarinus | 11 | candidatus_nitrosomarinus_gcf_002156965_1 | archaea |
| GCF_000812185.1 | Candidatus Nitrosopelagicus brevis | Nitrosopelagicus | 11 | candidatus_nitrosopelagicus_gcf_000812185_1 | archaea |
| GCF_002787055.1 | Candidatus Nitrosotenuis aquarius | Nitrosotenuis | 11 | candidatus_nitrosotenuis_gcf_002787055_1 | archaea |
| GCF_013340765.1 | Conexivisphaera calida | Conexivisphaera | 11 | conexivisphaera_gcf_013340765_1 | archaea |
| GCF_900083515.1 | Cuniculiplasma divulgatum | Cuniculiplasma | 11 | cuniculiplasma_gcf_900083515_1 | archaea |
| GCF_000186365.1 | Desulfurococcus mucosus DSM 2162 | Desulfurococcus | 11 | desulfurococcus_gcf_000186365_1 | archaea |
| GCF_000025505.1 | Ferroglobus placidus DSM 10642 | Ferroglobus | 11 | ferroglobus_gcf_000025505_1 | archaea |
| GCF_000152265.2 | Ferroplasma acidarmanus Fer1 | Ferroplasma | 11 | ferroplasma_gcf_000152265_2 | archaea |
| GCF_000258425.1 | Fervidicoccus fontis Kam940 | Fervidicoccus | 11 | fervidicoccus_gcf_000258425_1 | archaea |
| GCF_000789255.1 | Geoglobus acetivorans | Geoglobus | 11 | geoglobus_gcf_000789255_1 | archaea |
| GCF_026248685.1 | Haladaptatus caseinilyticus | Haladaptatus | 11 | haladaptatus_gcf_026248685_1 | archaea |
| GCF_002952775.1 | Halalkaliarchaeum desulfuricum | Halalkaliarchaeum | 11 | halalkaliarchaeum_gcf_002952775_1 | archaea |
| GCF_000196895.1 | Halalkalicoccus jeotgali B3 | Halalkalicoccus | 11 | halalkalicoccus_gcf_000196895_1 | archaea |
| GCF_001011115.1 | Halanaeroarchaeum sulfurireducens | Halanaeroarchaeum | 11 | halanaeroarchaeum_gcf_001011115_1 | archaea |
| GCF_004799665.1 | Halapricum salinum | Halapricum | 11 | halapricum_gcf_004799665_1 | archaea |
| GCF_003721175.2 | Halarchaeum sp. CBA1220 | Halarchaeum | 11 | halarchaeum_gcf_003721175_2 | archaea |
| GCF_051801355.1 | Haloarchaeobius ordinarius | Haloarchaeobius | 11 | haloarchaeobius_gcf_051801355_1 | archaea |
| GCF_000223905.1 | Haloarcula hispanica ATCC 33960 | Haloarcula | 11 | haloarcula_gcf_000223905_1 | archaea |
| GCF_004799605.1 | Halobacterium salinarum | Halobacterium | 11 | halobacterium_gcf_004799605_1 | archaea |
| GCF_030127165.1 | Halobaculum lipolyticum | Halobaculum | 11 | halobaculum_gcf_030127165_1 | archaea |
| GCF_024498335.1 | Halobellus inordinatus | Halobellus | 11 | halobellus_gcf_024498335_1 | archaea |
| GCF_055382885.1 | Halobium salinum | Halobium | 11 | halobium_gcf_055382885_1 | archaea |
| GCF_023115355.1 | Halocatena salina | Halocatena | 11 | halocatena_gcf_023115355_1 | archaea |
| GCF_003058365.1 | Halococcoides cellulosivorans | Halococcoides | 11 | halococcoides_gcf_003058365_1 | archaea |
| GCF_052043925.1 | Halococcus morrhuae DSM 1307 | Halococcus | 11 | halococcus_gcf_052043925_1 | archaea |
| GCF_001886955.1 | Halodesulfurarchaeum formicicum | Halodesulfurarchaeum | 11 | halodesulfurarchaeum_gcf_001886955_1 | archaea |
| GCF_005406325.1 | Haloferax mediterranei ATCC 33500 | Haloferax | 11 | haloferax_gcf_005406325_1 | archaea |
| GCF_000172995.2 | Halogeometricum borinquense DSM 11551 | Halogeometricum | 11 | halogeometricum_gcf_000172995_2 | archaea |
| GCF_024298885.1 | Haloglomus halophilum | Haloglomus | 11 | haloglomus_gcf_024298885_1 | archaea |
| GCF_059695585.1 | Halogranum roseipondis | Halogranum | 11 | halogranum_gcf_059695585_1 | archaea |
| GCF_002788215.1 | Halohasta litchfieldiae | Halohasta | 11 | halohasta_gcf_002788215_1 | archaea |
| GCF_002025255.2 | Halolamina sp. CBA1230 | Halolamina | 11 | halolamina_gcf_002025255_2 | archaea |
| GCF_024227715.1 | Halomarina litorea | Halomarina | 11 | halomarina_gcf_024227715_1 | archaea |
| GCF_000023965.1 | Halomicrobium mukohataei DSM 12286 | Halomicrobium | 11 | halomicrobium_gcf_000023965_1 | archaea |
| GCF_024227995.1 | Halomicrococcus gelatinilyticus | Halomicrococcus | 11 | halomicrococcus_gcf_024227995_1 | archaea |

| accession | organism | genus | table | file_stem | sets |
| --- | --- | --- | --- | --- | --- |
| GCF_029338335.1 | Halomontanus rarus | Halomontanus | 11 | halomontanus_gcf_029338335_1 | archaea |
| GCF_055381565.1 | Haloparvum alkalitolerans | Haloparvum | 11 | haloparvum_gcf_055381565_1 | archaea |
| GCF_055398025.1 | Halopelagius fulvigenes | Halopelagius | 11 | halopelagius_gcf_055398025_1 | archaea |
| GCF_055397165.1 | Halopenitus salinus | Halopenitus | 11 | halopenitus_gcf_055397165_1 | archaea |
| GCF_000217715.1 | Halopiger xanaduensis SH-6 | Halopiger | 11 | halopiger_gcf_000217715_1 | archaea |
| GCF_003856835.1 | Haloplanus aerogenes | Haloplanus | 11 | haloplanus_gcf_003856835_1 | archaea |
| GCF_020097815.1 | Haloprofundus salinisoli | Haloprofundus | 11 | haloprofundus_gcf_020097815_1 | archaea |
| GCF_000009185.1 | Haloquadratum walsbyi DSM 16790 | Haloquadratum | 11 | haloquadratum_gcf_000009185_1 | archaea |
| GCF_024298865.1 | Halorarius halobius | Halorarius | 11 | halorarius_gcf_024298865_1 | archaea |
| GCF_032116555.1 | Halorarum halobium | Halorarum | 11 | halorarum_gcf_032116555_1 | archaea |
| GCF_000023945.1 | Halorhabdus utahensis DSM 12940 | Halorhabdus | 11 | halorhabdus_gcf_000023945_1 | archaea |
| GCF_023028225.1 | Halorientalis litorea | Halorientalis | 11 | halorientalis_gcf_023028225_1 | archaea |
| GCF_055378595.1 | Halorubellus litoreus | Halorubellus | 11 | halorubellus_gcf_055378595_1 | archaea |
| GCF_000022205.1 | Halorubrum lacusprofundi ATCC 49239 | Halorubrum | 11 | halorubrum_gcf_000022205_1 | archaea |
| GCF_029338375.1 | Halorussus lipolyticus | Halorussus | 11 | halorussus_gcf_029338375_1 | archaea |
| GCF_029338355.1 | Halosegnis marinus | Halosegnis | 11 | halosegnis_gcf_029338355_1 | archaea |
| GCF_016065055.1 | Halosimplex litoreum | Halosimplex | 11 | halosimplex_gcf_016065055_1 | archaea |
| GCF_023028105.1 | Halosolutus gelatinilyticus | Halosolutus | 11 | halosolutus_gcf_023028105_1 | archaea |
| GCF_000517625.1 | Halostagnicola larsenii XH-48 | Halostagnicola | 11 | halostagnicola_gcf_000517625_1 | archaea |
| GCF_000025325.1 | Haloterrigena turkmenica DSM 5511 | Haloterrigena | 11 | haloterrigena_gcf_000025325_1 | archaea |
| GCF_031852275.1 | Halovalidus salilacus | Halovalidus | 11 | halovalidus_gcf_031852275_1 | archaea |
| GCF_055378175.1 | Halovenus rubra | Halovenus | 11 | halovenus_gcf_055378175_1 | archaea |
| GCF_024498195.1 | Halovivax cerinus | Halovivax | 11 | halovivax_gcf_024498195_1 | archaea |
| GCF_000015145.1 | Hyperthermus butylicus DSM 5456 | Hyperthermus | 11 | hyperthermus_gcf_000015145_1 | archaea |
| GCF_000017945.1 | Ignicoccus hospitalis KIN4/I | Ignicoccus | 11 | ignicoccus_gcf_000017945_1 | archaea |
| GCF_000993805.1 | Infirmifilum uzonense | Infirmifilum | 11 | infirmifilum_gcf_000993805_1 | archaea |
| GCF_005222525.1 | Metallosphaera sedula | Metallosphaera | 11 | metallosphaera_gcf_005222525_1 | archaea |
| GCF_032594435.1 | Methanimicrococcus stummii | Methanimicrococcus | 11 | methanimicrococcus_gcf_032594435_1 | archaea |
| GCF_000191585.1 | Methanobacterium lacus | Methanobacterium | 11 | methanobacterium_gcf_000191585_1 | archaea |
| GCF_000024185.1 | Methanobrevibacter ruminantium M1 | Methanobrevibacter | 11 | methanobrevibacter_gcf_000024185_1 | archaea |
| GCF_055382585.1 | Methanocalculus pumilus | Methanocalculus | 11 | methanocalculus_gcf_055382585_1 | archaea |
| GCF_000023985.1 | Methanocaldococcus fervens AG86 | Methanocaldococcus | 11 | methanocaldococcus_gcf_000023985_1 | archaea |
| GCF_000251105.1 | Methanocella conradii HZ254 | Methanocella | 11 | methanocella_gcf_000251105_1 | archaea |
| GCF_032878975.1 | Methanochimaera problematica | Methanochimaera | 11 | methanochimaera_gcf_032878975_1 | archaea |
| GCF_021184045.1 | Methanococcoides orientis | Methanococcoides | 11 | methanococcoides_gcf_021184045_1 | archaea |
| GCF_000017165.1 | Methanococcus vannielii SB | Methanococcus | 11 | methanococcus_gcf_000017165_1 | archaea |
| GCF_000015765.1 | Methanocorpusculum labreanum Z | Methanocorpusculum | 11 | methanocorpusculum_gcf_000015765_1 | archaea |
| GCF_000015825.1 | Methanoculleus marisnigri JR1 | Methanoculleus | 11 | methanoculleus_gcf_000015825_1 | archaea |
| GCF_003351865.1 | Methanofervidicoccus sp. A16 | Methanofervidicoccus | 11 | methanofervidicoccus_gcf_003351865_1 | archaea |
| GCF_017357525.1 | Methanofollis aquaemaris | Methanofollis | 11 | methanofollis_gcf_017357525_1 | archaea |
| GCF_026684035.1 | Methanogenium organophilum | Methanogenium | 11 | methanogenium_gcf_026684035_1 | archaea |
| GCF_061194105.1 | Methanoglobus sp. AA-75 | Methanoglobus | 11 | methanoglobus_gcf_061194105_1 | archaea |
| GCF_000196655.1 | Methanohalobium evestigatum Z-7303 | Methanohalobium | 11 | methanohalobium_gcf_000196655_1 | archaea |
| GCF_000025865.1 | Methanohalophilus mahii DSM 5219 | Methanohalophilus | 11 | methanohalophilus_gcf_000025865_1 | archaea |
| GCF_000147875.1 | Methanolacinia petrolearia DSM 11571 | Methanolacinia | 11 | methanolacinia_gcf_000147875_1 | archaea |
| GCF_032594115.1 | Methanolapillus millepedarum | Methanolapillus | 11 | methanolapillus_gcf_032594115_1 | archaea |
| GCF_013388255.1 | Methanolobus zinderi | Methanolobus | 11 | methanolobus_gcf_013388255_1 | archaea |
| GCF_902383905.1 | Candidatus Methanomassiliicoccus intestinalis | Methanomassiliicoccus | 11 | methanomassiliicoccus_gcf_902383905_1 | archaea |
| GCF_003711245.1 | Methanomethylophilus alvi | Methanomethylophilus | 11 | methanomethylophilus_gcf_003711245_1 | archaea |
| GCF_000328665.1 | Methanomethylovorans hollandica DSM 15978 | Methanomethylovorans | 11 | methanomethylovorans_gcf_000328665_1 | archaea |
| GCF_029633915.1 | Methanomicrobium antiquum | Methanomicrobium | 11 | methanomicrobium_gcf_029633915_1 | archaea |
| GCF_029854155.1 | Methanonatronarchaeum sp. AMET-Sl | Methanonatronarchaeum | 11 | methanonatronarchaeum_gcf_029854155_1 | archaea |
| GCF_024662215.1 | Methanoplanus endosymbiosus | Methanoplanus | 11 | methanoplanus_gcf_024662215_1 | archaea |
| GCF_000007185.1 | Methanopyrus kandleri AV19 | Methanopyrus | 11 | methanopyrus_gcf_000007185_1 | archaea |
| GCF_000327485.1 | Methanoregula formicica SMSP | Methanoregula | 11 | methanoregula_gcf_000327485_1 | archaea |
| GCF_000217995.1 | Methanosalsum zhilinae DSM 4017 | Methanosalsum | 11 | methanosalsum_gcf_000217995_1 | archaea |
| GCF_000970205.1 | Methanosarcina mazei S-6 | Methanosarcina | 11 | methanosarcina_gcf_000970205_1 | archaea |
| GCF_000012545.1 | Methanosphaera stadtmanae DSM 3091 | Methanosphaera | 11 | methanosphaera_gcf_000012545_1 | archaea |

| accession | organism | genus | table | file_stem | sets |
| --- | --- | --- | --- | --- | --- |
| GCF_000021965.1 | Methanosphaerula palustris E1-9c | Methanosphaerula | 11 | methanosphaerula_gcf_000021965_1 | archaea |
| GCF_000013445.1 | Methanospirillum hungatei JF-1 | Methanospirillum | 11 | methanospirillum_gcf_000013445_1 | archaea |
| GCF_027554905.1 | Methanothermobacter thermautotrophicus | Methanothermobacter | 11 | methanothermobacter_gcf_027554905_1 | archaea |
| GCF_000179575.2 | Methanothermococcus okinawensis IH1 | Methanothermococcus | 11 | methanothermococcus_gcf_000179575_2 | archaea |
| GCF_055392295.1 | Methanothermus sociabilis | Methanothermus | 11 | methanothermus_gcf_055392295_1 | archaea |
| GCF_000014945.1 | Methanothrix thermoacetophila PT | Methanothrix | 11 | methanothrix_gcf_000014945_1 | archaea |
| GCF_000214415.1 | Methanotorris igneus Kol 5 | Methanotorris | 11 | methanotorris_gcf_000214415_1 | archaea |
| GCF_023169545.1 | Nanobdella aerobiophila | Nanobdella | 11 | nanobdella_gcf_023169545_1 | archaea |
| GCF_017094485.1 | Natranaeroarchaeum sulfidigenes | Natranaeroarchaeum | 11 | natranaeroarchaeum_gcf_017094485_1 | archaea |
| GCF_003430825.1 | Natrarchaeobaculum sulfurireducens | Natrarchaeobaculum | 11 | natrarchaeobaculum_gcf_003430825_1 | archaea |
| GCF_000025625.1 | Natrialba magadii ATCC 43099 | Natrialba | 11 | natrialba_gcf_000025625_1 | archaea |
| GCF_023008545.1 | Natribaculum luteum | Natribaculum | 11 | natribaculum_gcf_023008545_1 | archaea |
| GCF_000281695.1 | Natrinema gari | Natrinema | 11 | natrinema_gcf_000281695_1 | archaea |
| GCF_055381615.1 | Natronoarchaeum mannanilyticum | Natronoarchaeum | 11 | natronoarchaeum_gcf_055381615_1 | archaea |
| GCF_000230715.2 | Natronobacterium gregoryi SP2 | Natronobacterium | 11 | natronobacterium_gcf_000230715_2 | archaea |
| GCF_024362485.1 | Natronobeatus ordinarius | Natronobeatus | 11 | natronobeatus_gcf_024362485_1 | archaea |
| GCF_055379315.1 | Natronobiforma cellulositropha | Natronobiforma | 11 | natronobiforma_gcf_055379315_1 | archaea |
| GCF_000328685.1 | Natronococcus occultus SP4 | Natronococcus | 11 | natronococcus_gcf_000328685_1 | archaea |
| GCF_000026045.1 | Natronomonas pharaonis DSM 2160 | Natronomonas | 11 | natronomonas_gcf_000026045_1 | archaea |
| GCF_024362525.1 | Natrononativus amylolyticus | Natrononativus | 11 | natrononativus_gcf_024362525_1 | archaea |
| GCF_036429475.1 | Natronorarus salvus | Natronorarus | 11 | natronorarus_gcf_036429475_1 | archaea |
| GCF_001971705.1 | Natronorubrum daqingense | Natronorubrum | 11 | natronorubrum_gcf_001971705_1 | archaea |
| GCF_024298845.1 | Natronosalvus amylolyticus | Natronosalvus | 11 | natronosalvus_gcf_024298845_1 | archaea |
| GCF_013407385.1 | Nitrosarchaeum sp. AC2 | Nitrosarchaeum | 11 | nitrosarchaeum_gcf_013407385_1 | archaea |
| GCF_000018465.1 | Nitrosopumilus maritimus SCM1 | Nitrosopumilus | 11 | nitrosopumilus_gcf_000018465_1 | archaea |
| GCF_000303155.1 | Candidatus Nitrososphaera gargensis Ga9.2 | Nitrososphaera | 11 | nitrososphaera_gcf_000303155_1 | archaea |
| GCF_038024865.1 | Oxyplasma meridianum | Oxyplasma | 11 | oxyplasma_gcf_038024865_1 | archaea |
| GCF_000725425.1 | Palaeococcus pacificus DY20341 | Palaeococcus | 11 | palaeococcus_gcf_000725425_1 | archaea |
| GCF_000008265.1 | Picrophilus oshimae DSM 9789 | Picrophilus | 11 | picrophilus_gcf_000008265_1 | archaea |
| GCF_008000775.2 | Promethearchaeum syntrophicum | Promethearchaeum | 11 | promethearchaeum_gcf_008000775_2 | archaea |
| GCF_000007225.1 | Pyrobaculum aerophilum str. IM2 | Pyrobaculum | 11 | pyrobaculum_gcf_000007225_1 | archaea |
| GCF_000195935.2 | Pyrococcus abyssi GE5 | Pyrococcus | 11 | pyrococcus_gcf_000195935_2 | archaea |
| GCF_001412615.1 | Pyrodictium delaneyi | Pyrodictium | 11 | pyrodictium_gcf_001412615_1 | archaea |
| GCF_033097485.1 | Pyrofollis japonicus | Pyrofollis | 11 | pyrofollis_gcf_033097485_1 | archaea |
| GCF_000223395.1 | Pyrolobus fumarii 1A | Pyrolobus | 11 | pyrolobus_gcf_000223395_1 | archaea |
| GCF_019175345.1 | Saccharolobus shibatae B12 | Saccharolobus | 11 | saccharolobus_gcf_019175345_1 | archaea |
| GCF_020614395.1 | Salarchaeum japonicum | Salarchaeum | 11 | salarchaeum_gcf_020614395_1 | archaea |
| GCF_055390775.1 | Salinarchaeum chitinilyticum | Salinarchaeum | 11 | salinarchaeum_gcf_055390775_1 | archaea |
| GCF_037338445.1 | Salinibaculum marinum | Salinibaculum | 11 | salinibaculum_gcf_037338445_1 | archaea |
| GCF_024228675.1 | Salinigranum marinum | Salinigranum | 11 | salinigranum_gcf_024228675_1 | archaea |
| GCF_024296665.1 | Salinilacihabitans rarus | Salinilacihabitans | 11 | salinilacihabitans_gcf_024296665_1 | archaea |
| GCF_030734185.1 | Salinirarus marinus | Salinirarus | 11 | salinirarus_gcf_030734185_1 | archaea |
| GCF_025231485.1 | Salinirubellus salinus | Salinirubellus | 11 | salinirubellus_gcf_025231485_1 | archaea |
| GCF_000015945.1 | Staphylothermus marinus F1 | Staphylothermus | 11 | staphylothermus_gcf_000015945_1 | archaea |
| GCF_009729035.1 | Stygiolobus azoricus | Stygiolobus | 11 | stygiolobus_gcf_009729035_1 | archaea |
| GCF_003967175.1 | Sulfodiicoccus acidiphilus | Sulfodiicoccus | 11 | sulfodiicoccus_gcf_003967175_1 | archaea |
| GCF_036967215.1 | Sulfolobus tengchongensis | Sulfolobus | 11 | sulfolobus_gcf_036967215_1 | archaea |
| GCF_055398255.1 | Sulfophobococcus zilligii | Sulfophobococcus | 11 | sulfophobococcus_gcf_055398255_1 | archaea |
| GCF_008326425.1 | Sulfuracidifex tepidarius | Sulfuracidifex | 11 | sulfuracidifex_gcf_008326425_1 | archaea |
| GCF_009729055.1 | Sulfurisphaera ohwakuensis | Sulfurisphaera | 11 | sulfurisphaera_gcf_009729055_1 | archaea |
| GCF_050886295.1 | Tardisphaera miroshnichenkoae | Tardisphaera | 11 | tardisphaera_gcf_050886295_1 | archaea |
| GCF_055398215.1 | Thermocladium modestius | Thermocladium | 11 | thermocladium_gcf_055398215_1 | archaea |
| GCF_000265525.1 | Thermococcus cleftensis | Thermococcus | 11 | thermococcus_gcf_000265525_1 | archaea |
| GCF_055382595.1 | Thermodiscus maritimus | Thermodiscus | 11 | thermodiscus_gcf_055382595_1 | archaea |
| GCF_000446015.1 | Thermofilum adornatum | Thermofilum | 11 | thermofilum_gcf_000446015_1 | archaea |
| GCF_000264495.1 | Thermogladius calderae 1633 | Thermogladius | 11 | thermogladius_gcf_000264495_1 | archaea |
| GCF_055393465.1 | Thermogymnomonas acidicola JCM 13583 | Thermogymnomonas | 11 | thermogymnomonas_gcf_055393465_1 | archaea |
| GCF_000011185.1 | Thermoplasma volcanium GSS1 | Thermoplasma | 11 | thermoplasma_gcf_000011185_1 | archaea |
| GCF_000193375.1 | Thermoproteus uzoniensis 768-20 | Thermoproteus | 11 | thermoproteus_gcf_000193375_1 | archaea |
| GCF_000092185.1 | Thermosphaera aggregans DSM 11486 | Thermosphaera | 11 | thermosphaera_gcf_000092185_1 | archaea |
| GCF_000190315.1 | Vulcanisaeta moutnovskia 768-28 | Vulcanisaeta | 11 | vulcanisaeta_gcf_000190315_1 | archaea |
